# Genetic variants affect various properties and functions of miRNA genes

**DOI:** 10.64898/2026.12.01.770493

**Authors:** Adrian Tire, Magdalena Machowska, Angelika Andrzejewska-Romanowska, Daniel Kuznicki, Wladyslaw Wegorek, Michał Wojciech Szcześniak, Hanna Dams-Kozlowska, Katarzyna Pachulska-Wieczorek, Piotr Kozlowski, Paulina Galka-Marciniak

## Abstract

MicroRNA (miRNA) genes are conserved non-coding regulatory elements, yet sequence variants within these loci are commonly presumed neutral or classified as variants of uncertain significance. Here, we determined the consequences of 40 sequence variants spanning all subregions of the conserved and well-validated *MIR142* and *MIR205* genes, which are recurrently mutated in cancer. Using small RNA sequencing, dual-luciferase assays, and extensive computational and in-cell SHAPE-MaP structural analyses, we examined their effects on (i) precursor structure and stability, (ii) miRNA level, (iii) DROSHA/DICER1 cleavage precision and isomiR profiles, (iv) 5p/3p strand balance and guide-strand selection, (v) target recognition, and (vi) target silencing efficiency. Every variant altered at least one measured property, and many affected multiple functional layers. Structural disruptions were strongly associated with functional impairment, with predicted precursor entropy tracking alteration in target silencing. Variants in flanking regulatory motifs and near DROSHA/DICER1 cleavage sites impaired miRNA abundance or processing fidelity, whereas duplex variants frequently altered strand selection and target repression. We classified 22 (55%) variants as affecting precursor structure, 30 (75%) as compromising target silencing, and all 40 as affecting miRNA processing/production. The highest-impact variants clustered within the miRNA duplex and overlapped a *MIR142* region recurrently mutated in blood cancers. These findings establish miRNA precursors as functionally fragile elements, readily affected by sequence, that can disrupt miRNA biogenesis and regulatory function, supporting recognition of miRNA gene mutations as plausible deleterious non-coding variants that may contribute to human diseases, including cancer.

## INTRODUCTION

The vast majority of the human genome consists of various non-coding elements, collectively termed the noncoding genome. Although most of the noncoding genome remains largely unexplored, it harbors genes of microRNAs (miRNAs), which are well-defined, highly conserved functional elements. These single-stranded noncoding RNAs post-transcriptionally regulate the expression of many protein-coding genes by promoting their translational repression and/or mRNA degradation. miRNAs control a broad range of biological processes, including development, differentiation, proliferation, apoptosis, and immune responses, and their dysregulation contributes to diverse human disorders (1, 2). Despite the well-established functional importance of miRNAs, most sequence variants identified in miRNA genes, as in other noncoding regions, are still presumed neutral or classified as variants of unknown significance (VUS) and ignored.

The generation of mature miRNAs in human cells occurs through a tightly regulated, multi-step miRNA biogenesis process involving coordinated cleavage events that rely on specific structural and sequence features of miRNA precursors (3). Typically, miRNA genes are transcribed into long primary miRNA transcripts (pri-miRNAs), the most crucial part of which is a ∼80-nt-long hairpin-shaped fragment constituting secondary miRNA precursors (pre-miRNAs). Pre-miRNAs are excised from pri-miRNAs by the RNase DROSHA functioning within the nuclear Microprocessor complex. The released pre-miRNAs are typically characterized by 2-nucleotide overhangs at their 3’ ends, which ensure the efficient export of pre-miRNAs to the cytoplasm. In the cytoplasm, pre-miRNA is recognized and bound by the multiprotein complex containing the RNase DICER1, which performs the second cleavage event and cuts off the pre-miRNA apical loop. The released ∼22-nt miRNA duplex is loaded into the miRNA-induced silencing complex (miRISC), where it is unwound and based on its thermodynamic properties, the strand with the more relaxed 5p-end is preferentially selected as the mature miRNA (the guide strand) and remains within miRISC, while the other (the passenger strand) is typically degraded (4). The miRISC recognizes mRNA targets through base-pairing with the miRNA seed region (nucleotides 2-8 at the miRNA 5’ end), leading to silencing of target gene expression through translational repression and/or mRNA deadenylation and degradation (3). Bulges and asymmetric internal loops in the miRNA hairpin, introduce local structural flexibility, which can influence how the processing machinery recognizes and cleaves the precursor. These structural features affect cleavage precision and contribute to miRNA heterogeneity and length diversity by producing different isoforms, known as isomiRs, once considered by-products, but now acknowledged as potential functional molecules with distinct target repertoires (5–8). Additionally, the presence of sequence motifs, such as CNNC (binding site of SRSF3) downstream of the hairpin, UGU in the apical loop, or the GYM motif at the *DICER1* cleavage site, enhances the efficiency of miRNA processing/production (9–11). The nucleotide composition at cleavage sites has also been shown to influence the selection of cleavage positions (especially by avoiding the production of miRNAs with a G nucleotide at the 5’ end) (12, 13). This, combined with AGO’s (crucial components of miRISC) 5’ nucleotide preferences (14), ultimately shapes the set of functional miRNAs in cells.

Sequences encoding miRNA precursors, particularly those well-validated, are highly conserved, depleted of common SNPs, and less likely to overlap with common Copy Number Variations (CNVs) than their flanking sequences or the genomic background, underscoring the functional importance of miRNA gene sequences (15, 16). Despite limited interest in the genetic variability of miRNA genes, some SNPs in these genes have been reported to be disease-associated (17), including those in *MIR146A* (18) or *MIR125A* (19). However, the mechanistic basis for most of these contributions remains unclear, and reported associations are frequently inconsistent across studies. The largest systematic experimental analysis of genetic variants in miRNA genes to date was performed over 16 years ago, before the next-generation sequencing (NGS) era, when Dr. Rossi’s group used simple in vitro assays to examine the impact of several SNPs found in different regions of miRNA genes (20). They showed that SNPs, in most cases, affect secondary structure and impair the release of mature miRNA. Several mutations in miRNA genes have also been reported as causative variants in Mendelian disorders, including non-syndromic hearing loss (*MIR96*), skeletal dysplasia (*MIR140*), and ocular dystrophies (*MIR184*, *MIR204*). These mutations alter miRNA biogenesis or target recognition, and typically manifest as dominant traits through loss- or gain-of-function mechanisms (21–24). Similarly, a germline substitution in the 3p-flank region of *MIR16-1* was identified in two patients with chronic lymphocytic leukemia (CLL) with somatic second-hit deletion of the other allele in leukemic cells (25).

Genetic variation in the noncoding genome, including miRNA genes, remains poorly characterized. This largely reflects the lack of appropriate tools for identifying and interpreting genetic variants in these regions (26). However, the increasing popularity and accessibility of whole-genome sequencing (WGS), along with the development of dedicated tools for sequencing and annotating variants in miRNA genes (27–29), are facilitating analysis of these regions. Recently, using oncogenomic data from >10,000 cancer samples gathered within The Cancer Genome Atlas (TCGA) project, as well as results of our own whole miRNome sequencing (WMS) analysis, we performed a pan-cancer, genome-wide analysis of somatic mutations in miRNA genes (defined consistently with HUGO nomenclature as ∼100 nt long sequences encoding hairpin-shaped miRNA precursors) (27). In total, we identified thousands of mutations across various miRNA genes, including high-confidence miRNA genes annotated in MirGeneDB (30) and cancer-associated miRNA genes defined in the Cancer miRNA Census (CMC) (31). Comprehensive annotation of the mutations revealed their uniform distribution across all parts of miRNA genes, affecting critical functional elements such as seed regions, regulatory motifs, and DROSHA/DICER1 cleavage sites. Subsequently, by comparing miRNA-seq data from samples with and without miRNA gene mutations, we showed that many of these sequence variants affect various aspects of miRNA gene functioning, including miRNA levels, 5p/3p miRNA strand balance, and the precision of DROSHA/DICER1 cleavage (proportion of generated isomiRs) (32). The power of this analysis, however, was limited due to the natural variability of cancer samples and the low allelic frequency of many mutations, making the effects of most mutations, particularly target silencing, undetectable.

Given the intricate nature of miRNA biogenesis and their mechanism of action via base-pairing with target sequences (both processes highly dependent on miRNA precursor sequence), one may expect that genetic variation within miRNA genes may exert profound functional consequences (discussed in (26)). Despite this, data on the functional consequences of miRNA gene mutations are very limited. The few experimental studies of miRNA gene mutations have focused almost exclusively on seed mutations and have been limited to investigating their effect on target silencing. Although seed mutations may directly disrupt or create new miRNA:target interactions, mutations outside the seed, including flanking and terminal loop sequences, may also affect the proper functioning of miRNA genes by altering the efficiency of miRNA biogenesis (miRNA levels), the accuracy of RNase-mediated processing (isomiR proportions), miRNA guide strand selection (3p/5p strand balance), miRNA stability, and miRNA:target interactions. One of the earliest effects of miRNA gene mutations may be to change the structure of the miRNA precursor and/or its interaction with regulatory proteins (17).

However, unlike mutations in protein-coding sequences, predicting the functional impact of miRNA gene variants, including distinguishing between functional, likely deleterious, and neutral variants, is very challenging and often impossible, resulting in most miRNA gene mutations being considered neutral and/or simply ignored. This highlights the critical need for systematic evaluation of miRNA variant functionality to provide experimental evidence of their impact on miRNA gene function and to help to establish robust principles for their prioritization.

In this study, using various experimental approaches, we systematically analyzed the functional consequences of miRNA variants distributed over all subregions of miRNA genes. As a model, we selected two highly conserved and well-validated miRNA genes, *MIR142* and *MIR205*, which have been shown to be the most frequently mutated miRNA genes in cancer (29). For the analysis, we selected 40 sequence variants naturally occurring in cancer (25, 29, 33). The analysis of cancer somatic variants, which may include both driver mutations and randomly occurring variants, minimizes ascertainment bias toward variants that are likely neutral, such as common SNPs, or strongly deleterious mutations associated with Mendelian disorders. Using an integrated approach combining the generation of vectors expressing mutant miRNA precursors in cellular models, small RNA sequencing (small RNA-seq), and dual-luciferase reporter assays, we examined how these variants impact isomiRs profile and miRNA level (precision and efficiency of processing), miRNA guide strand selection, target recognition, and silencing properties. Additionally, because most mutations likely exert their effects by altering the structure of miRNA precursors, we determined the structures of the wild-type (WT) and mutant precursors using various computational and experimental approaches, including in-cell SHAPE-MaP probing. To the best of our knowledge, these results are the first to show the structure of individual miRNA precursors, rather than entire clusters, in cells. The analyses demonstrated that the vast majority of variants, including those outside mature miRNA sequences, affected at least one tested property of miRNA genes. These findings support the notion that miRNA precursors are fragile structures, likely affected by sequence variation, and that miRNA gene mutations should therefore be considered likely deleterious rather than neutral variants.

## RESULTS

### Sequence variants change mature miRNA level and isomiR distribution

To explore how sequence variants affect different aspects of miRNA gene function, we selected 40 variants distributed across functional regions of the miRNA precursor, including the seeds, hairpin stem, loop, and flanking sequences (29, 33), in two well-known, highly conserved miRNA genes, *MIR142* (n=33; of which three were preliminarily tested before (32) and *MIR205* (n=7) (Figure 1A), whose biogenesis and functional roles have been extensively characterized in various biological and pathological contexts (34–39). To evaluate the consequences of these variants, we developed a series of plasmid vectors expressing WT or mutant miRNA precursors, consisting of pre-miRNA and 25-nt flanking sequences. Following overexpression in HEK293T cells, small RNA-seq was performed to quantify and characterize changes in miRNA levels. The relative total miRNA level was calculated as the sum of the RPMs for the combined 5p and 3p miRNA strands. Additionally, to control for potential differences in transfection efficiency, miRNA levels were normalized against the level of miSafe (a reference miRNA expressed from the same plasmid). As shown in Figure 1B, the majority of the tested variants (37/40; 31/33 in *MIR142* and 6/7 in *MIR205*) affected total miRNA levels compared with WTs, and only 3 variants did not significantly change miRNA levels. Notably, among the variants affecting miRNA levels, there is a substantial excess of those that decrease miRNA levels compared with those that increase miRNA levels (29 vs. 8 out of 37; binomial distribution p<0.001). Five of the variants (*MIR142*: 22U, 56A, 60A, 68A, 72U) reduced miRNA levels by more than 10-fold. Interestingly, the majority (6/8-*MIR142*: 33G, 35G, 55G, 57C, 59C *MIR205*: 35U) of the variants that increase miRNA levels are located in direct proximity to the DROSHA or DICER1 cleavage sites, likely creating more optimal cleavage conditions and enhancing the efficiency of miRNA processing.

**Figure 1.**
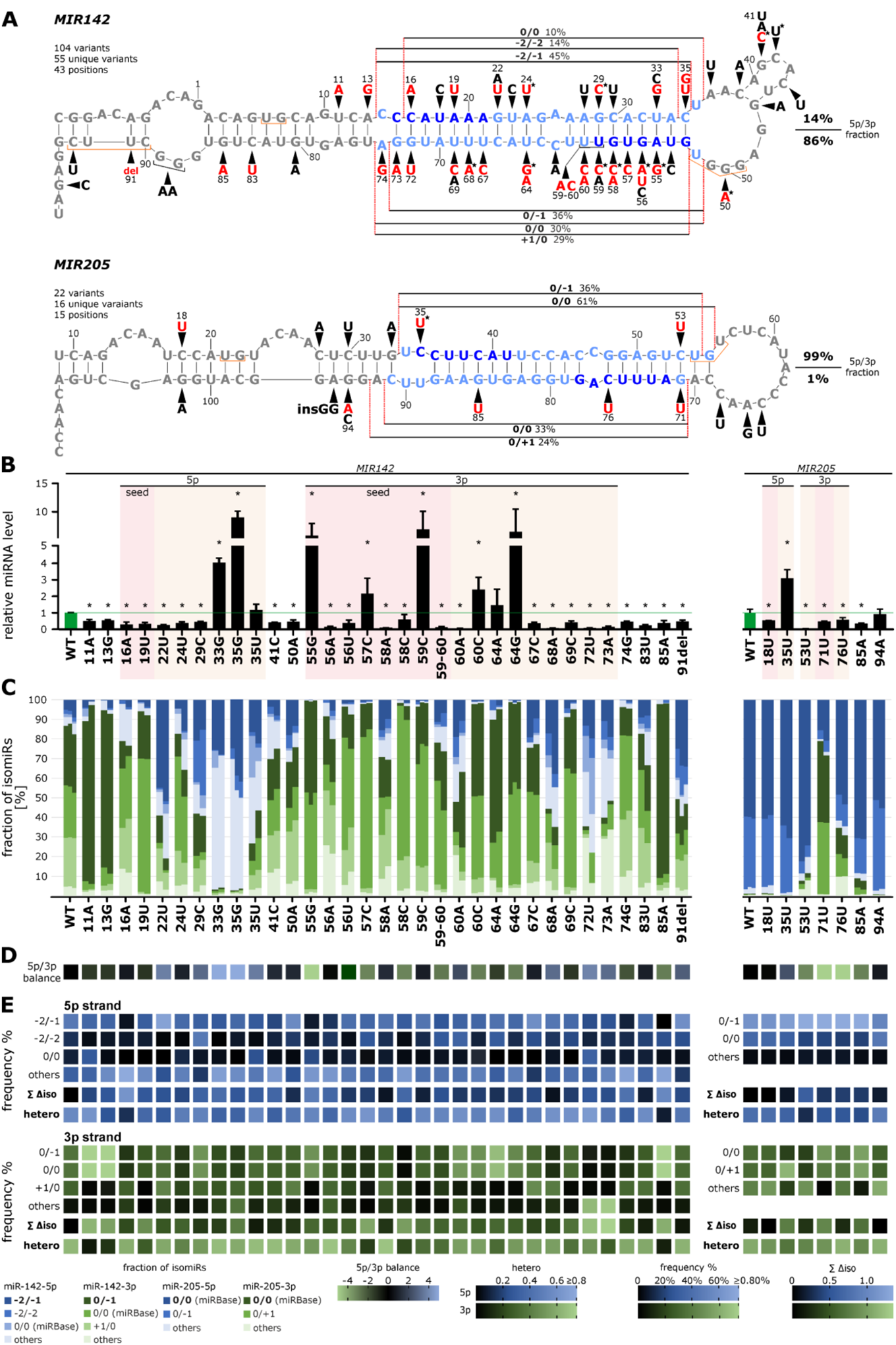
Effect of sequence variants on the mature miRNA level and generation of isomiRs. A) The predicted secondary structures of precursors encoded by *MIR142* and *MIR205* are shown. All identified variant positions are marked with black arrows and letters corresponding to the substituted nucleotides (total number of variants found and the number of unique variants are listed under the miRNA gene name). The analysed sequence variants are indicated in red. Main isomiRs are shown with horizontal lines, based on the results of small RNA-seq analysis, while seed regions are highlighted in dark blue, and non-seed regions in light blue. Asterisks mark mutations reported three or more times. IsomiR are classified according to their start and end offsets (e.g., −2/−1 denotes a 5′ end shifted by 2 nt upstream and a 3′ end shifted by 1 nt upstream). B) The relative levels of mature miR-142 and miR-205 miRNAs across a series of sequence variants were determined by small RNA-seq. Data are shown as fold change relative to WT (green bar), with error bars representing the range between biological replicates. *MIR142* WT and its 35G, 55G, 59C, 64G variants and *MIR205* WT were analyzed in three biological replicates (n=3), while other variants were analyzed in two replicates (n=2). The seed regions are highlighted with a pink background, and the remaining part of 5p and 3p mature miRNAs are indicated in light yellow. Asterisks indicate statistical significance (Z-score≥2). C) The analysis of the composition of isomiRs for each variant as a percentage of total mapped RPMs matching the respective miRNA arm. Different shades represent various isomiRs: blue colors correspond to 5p-derived isomiRs and green to 3p-derived isomiRs; the darkest shades indicate the major (most abundant) miRNA variants and lighter tones alternative isomiRs. D) 5p/3p balance: Shows changes in the strand balance expressed as the difference of log2 of the ratio of the 5p strand to the 3p strand. E) Heatmaps illustrating the frequency of specific isomiRs (e.g., -2/-1, 0/0, others), cumulative shifts (∑Δiso), and heterogeneity scores (hetero). The heterogeneity score was defined as 1 minus the fractional abundance of the predominant isomiR. Heatmaps illustrating the diversity of isomiRs generated from the 5p and 3p arms, with lighter colors representing higher heterogeneity and lower processing precision. Color intensities correspond to the specific scales provided below the heatmaps.

Beyond their effects on miRNA levels, the variants also affect the miRNA 5p/3p strand balance (Figure 1C-D). In the WT *MIR142* and *MIR205*, the predominant strands were the 3p and 5p strands, accounting for 86% and 99% of miRNA reads, respectively. However, many of the tested variants, including 22U, 29C, 33G, 35G, 35U, 68A, 72U, 73A, and 91del in *MIR142* and 71U in *MIR205*, strongly skewed these proportions, reversing the dominant strand and favoring the 5p and 3p strands, respectively. To normalize 5p/3p strand shifts, we log2-transformed the 5p/3p strand ratios and compared (subtracted) these values to the corresponding values of WT. After this transformation, 23 variants (18 *MIR142* variants and 5 *MIR205* variants) showed a shift of more than two units (corresponding to ∼5x fold change in the minor strand fractions), either favoring the 3p strands (values >2) or the 5p strands (values <-2).

Many miRNA variants also affect the proportion of generated isomiRs (Figure 1D), suggesting their effects on the accuracy of miRNA cleavage. *MIR142* WT expresses three major 5p-strand isomiRs [-2/-1 (45%),-2/-2 (14%), 0/0 (10%); isomiR annotation nomenclature is as in (40) and described in Methods] and three 3p-strand isomiRs in roughly similar proportions [0/-1 (36%), 0/0 annotated in miRBase (30%), and +1/0 (29%)], along with a small number of other isomiRs. Notably the isomiRs 0/-1 and 0/0 share the same seed sequence (hereafter referred to as the miR-142-3p seed), whereas the seed of +1/0 is shifted one nucleotide downstream. *MIR205* WT expresses two major 5p isomiRs [0/0 (61%) annotated in miRBase, and 0/-1 (36%) with an extended 3‘ end] and two 3p isomiRs [0/0 (33%), 0/+1 (24%)]. A map of the main *MIR142* and *MIR205* isomiRs along with miRBase and MirGeneDB identifiers is shown in Figure 1A. To quantify these effects, for each strand of the analyzed miRNAs, we calculated the distance between the isomiR frequency distributions in the mutant samples and the corresponding WT samples [the distance value ranges from 0 (no difference from WT) to 2 (completely different isomiRs than in WT)]. For the *MIR142* 5p and 3p strands, we used the 3 major isomiRs and a group of “others”; for the *MIR205* 5p and 3p strands, we used the 2 major isomiRs and a group of “others”. As shown in Figure 1E, 24 of 33 *MIR142* variants and 4 of 7 *MIR205* variants substantially affect the distribution of isomiRs in at least one miRNA strand (with isomiR distances ranging from 0.5 to 1.3). Variants that exert the most striking effects on isomiR distribution include *MIR142* 72U and 73A, which reduce the level of the main miR-142 3p isomiR (from 36% in WT) to 4% and 6%, and increase the pool of alternative minor miR-142 5p isomiRs (from 9% in WT) to 65% and 72%, respectively. Another striking example is the *MIR142* 85A variant, which increases the level of the main miR-142-3p isomiR to 90% and reduces the level of the main miR-142-5p isomiR to 0%. As a result of changes in isomiR distribution, miRNA variants also affect the level of particular-strand isomiR heterogeneity (Figure 1E). However, the measurement of the effect of variants on the proportions of isomiRs in the miR-142-5p strand may be confounded by experimental uncertainty resulting from the very low level of this strand (low read count).

To verify that the observed effects are not accidental or specific to the model or cell line, we replicated the analysis for selected variants across various cell lines, including HEK293T, MCF-7, and SK-MEL-28, and in this instance, performed the experiments with stable miRNA expression maintained by puromycin selection. These results indicate that, regardless of cell type or experimental conditions, the overall effect of the variants remained highly consistent (Supplementary Figure S1).

### Sequence variants disrupt miRNA silencing efficiency

To investigate how sequence variants affect silencing of miRNA targets, we used a dual-luciferase reporter assay in which we cotransfected HEK293T cells with plasmids, expressing WT and mutant miRNAs, and a series of plasmids encoding a reporter gene with various miRNA target sequences in its 3’UTR. First, we analyzed artificial “perfect match” targets with target sequences complementary to the entire 5p and 3p miRNA strands (Supplementary Table S2). As shown in Figure 2A (for the guide strands – 3p for *MIR142* and 5p for *MIR205*) and Supplementary Figure S2A (for the passenger strands), most variants, not only those in seed regions, reduced silencing of the perfect-match targets. Only several variants (*MIR142* 55G, 59C, and 60C) preserved miRNA silencing activity, and all of them showed markedly higher expression compared with WT (Figure 1B).

**Figure 2.**
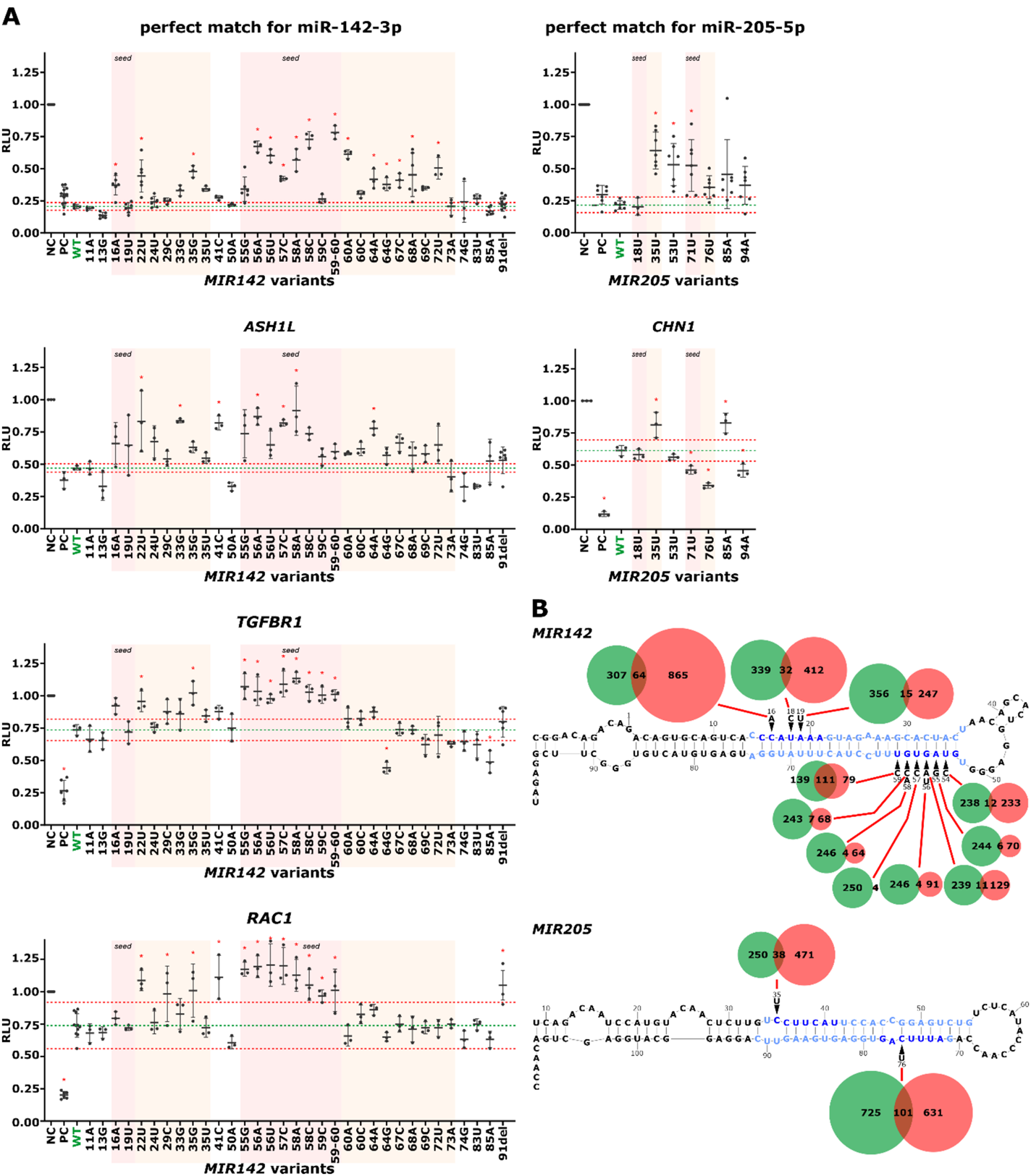
The impact of sequence variants on miRNA silencing efficiency. A) Relative luciferase activity (RLU) is shown for individual single-nucleotide miRNA variants interacting with targets, with WT indicated by the green dashed line and Z-score=2 thresholds marked by the red dashed lines. Red asterisks indicate statistically significant differences compared to WT, determined by ordinary one-way ANOVA followed by Dunnett’s post hoc test p<0.05. At least three replicates were performed for each variant. Shaded areas mark the non-seed and seed regions of the miRNA. PC: positive control - shRNA targeting luciferase (64). B) The figure illustrates the effects of point mutations in the seed region of miR-142 5p/3p and miR-205 5p/3p on the predicted set of mRNA targets. The number of predicted mRNA targets was assessed using TargetScan. Venn diagrams associated with each mutant position show the overlap of predicted targets for WT (green circles) and variant (red circles) miRNAs.

In the next step, to identify natural targets of the analyzed miRNAs, we started with 621 and 1020 targets predicted for miR142-5p/3p and miR-205-5p/3p by TargetScan (41). Subsequently, based on literature information, and analysis of target sequences (complementarity and number of miRNA binding sites), we narrowed the number of targets to 8 (ASH1L, *TGFBR2*, *ULK1*, *MYO1D*, *SMAD3*, *ARIH1*, *MYLIP* and *CD274* (encoding PD-L1)), 5 (*TGFBR1, ASH1L*, *ZNF217*, *RAC1*, and *MSI2*), 6 (*PTEN*, *ZEB1*, *MED1*, *VEGFA*, *AAK1* and *CHN1*), and 3 (*MAKP10*, *MMP16*, and *PAG1*) the most confident candidate targets for miR-142-5p, miR-142-3p, miR-205-5p, and miR-205-3p, respectively. Experimental analysis of those candidates against WT miRNA genes confirmed that *ASH1L*, *TGFBR1*, and *RAC1* are bona fide targets of miR-142-3p, and that *CHN1* is a target of miR-205-5p (Supplementary Figure S2B-C). These targets were subsequently used to investigate the effects of mutations on the silencing of natural targets. As shown in Figure 2A, the tested variants notably decreased the silencing efficacy relative to WT; specifically, mutations within the seed regions exhibited the most profound impairment of regulatory function. For instance, several *MIR142* seed variants (55G, 56A, 56U, 57C, 58A, 58C, 59C, 59-60CA) almost completely abolished repression of the *TGFBR1* and *RAC1* genes. We obtained consistent results across both natural and artificial targets, showing that the majority of variants repeatedly compromise the regulatory efficiency of the corresponding miRNAs (Figure 2A).

To further characterize the impact of variants in seed regions, we used TargetScan Custom (release 5.2) (41), to predict potential new targets. The results showed that a single-nucleotide substitution in a miRNA seed drastically alters (mostly reduces) the number and set of predicted targets (Figure 2B), with very low overlap between WT and variant targets. This result demonstrates that sequence variants in miRNAs can redirect target specificity, enabling binding to novel sites while abolishing interactions with canonical targets. It also shows that even a single nucleotide alteration in a seed region can create new silencing interactions, establishing alternative pathways of action while disrupting those regulated by the WT miRNA.

### Structural changes induced by sequence variants in miRNA genes

To investigate the impact of sequence variants on miRNA precursor structures, we used a combination of computational and experimental approaches. For computational analyses, we expanded the variants set to 70, including all *MIR142* and *MIR205* variants summarized by Urbanek-Trzeciak et al. (29) and Bayractar et al. (33) (Figure 1A). The structures and thermodynamic parameters of all variant precursors were predicted using mFold (42). As shown in Figure 3A, a substantial majority (56/71) of variants increase the ΔG (decrease stability) of miRNA precursors compared with those that increase (9/70) or do not change (6/70) precursor stability relative to WT (binomial distribution, p<0.0001). Moreover, amplitude of ΔG increases was much larger than that of decreases, with only two variants decreasing ΔG by more than 3 kcal/mol (*MIR142* 74G, *MIR205* 65U). Additionally, using RNAstructure (43), we predicted the Shannon entropy for the analyzed precursors. It has been shown previously that higher entropy values indicate a greater likelihood that a miRNA precursor will adopt multiple structures, which in turn negatively affect its processing efficiency/precision (44). We showed that, as with ΔG, the majority of variants (51/70) increased Shannon entropy (Figure 3B), although the two measures were essentially independent of each other (R²=0.07).

**Figure 3.**
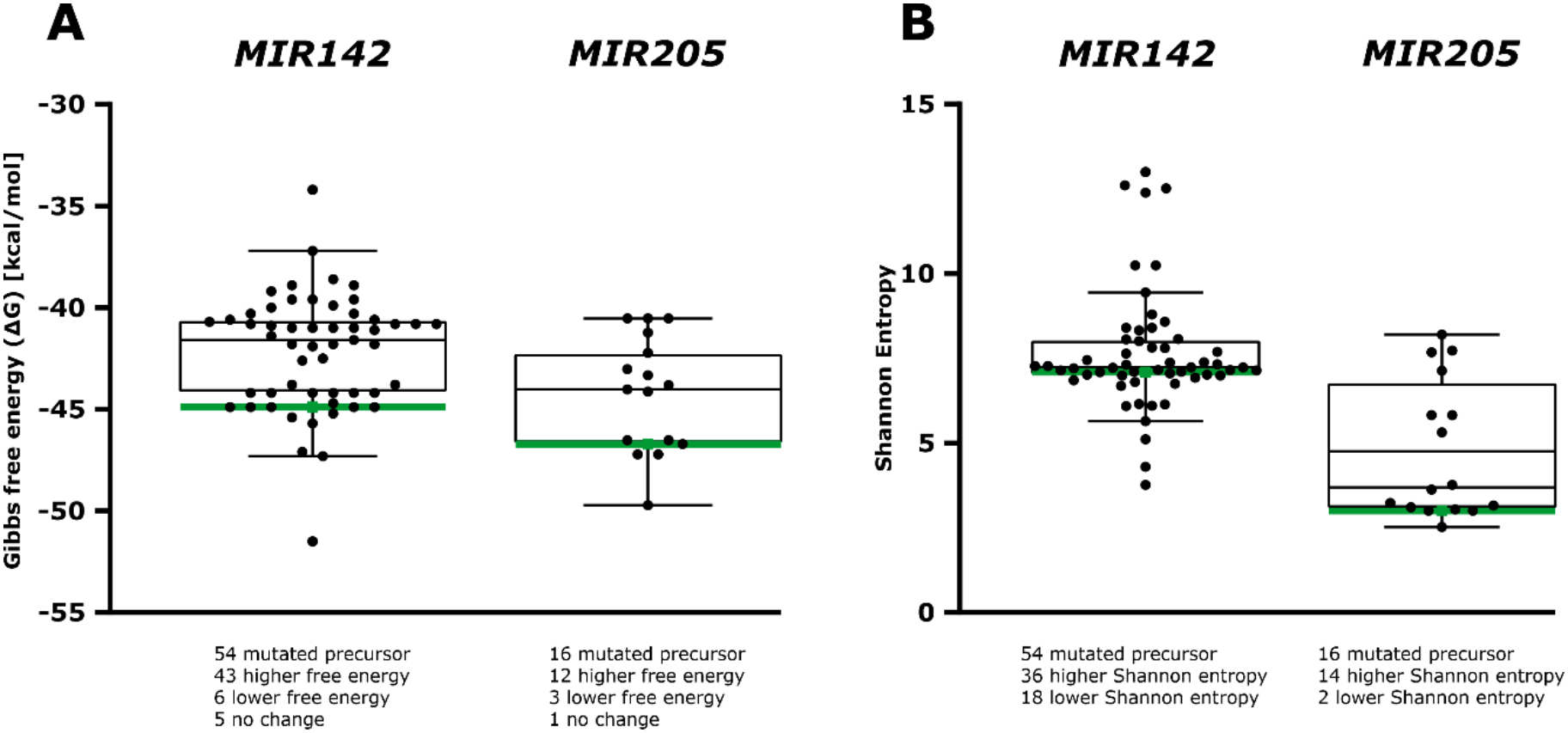
The impact of sequence variants on the stability and structure of miRNA precursors. A) Boxplots show the distribution (median, 25th–75th percentiles, and whiskers extending to 1.5 × interquartile range) of ΔG values for WT and variant-containing miRNA precursors (pre-miRNA flanked by +/-25 nt) of *MIR142* (n=55) and *MIR205* (n=16). Black dots represent individual variants and green squares indicate the WT precursors. B) Boxplots illustrate the distribution of Shannon Entropy. The figure scheme as in A.

To experimentally determine the impact of the selected *MIR142* variants (n=33; Figure 1) on the structure of the *MIR142* precursor, we performed Selective 2′-Hydroxyl Acylation analyzed by Primer Extension and Mutational Profiling (SHAPE-MaP), marking the first direct determination of the individual miRNA precursor structures in living cells. This high-resolution chemical probing approach enables the identification of single-stranded and conformationally flexible RNA regions by introducing chemical modifications that create mutational signatures during reverse transcription, which are subsequently detected by NGS. The analysis showed that the *MIR142* WT precursor adopts a canonical stem-loop structure with stable base pairing and high SHAPE reactivity/structure flexibility limited to the apical loop region (Figure 4A-B, Supplementary Figure S3-5). In most cases, sequence substitutions variants increase the reactivity (Supplementary Figure S6) of affected residues and the probability of base-pairing (Supplementary Figure S3) in their surrounding areas, locally destabilizing specific hairpin regions. This effect is particularly evident for 33G, 35G, 56U, and 58A variants (Figure 4A-B, Supplementary Figure S3-S5). Another notable example includes variants 11A in the 5p lower stem, 60A in the 3p upper stem, and 72U in the 3p miRNA duplex, all of which resulted in a local disruption of base pairing, partial unwinding of the helix, and increased structural flexibility in the altered regions. Other variants, such as 33G and 35G, cause substantial reshaping and enlargement of the apical loop with increased probability of internal pairing in this region. We used SHAPE-MaP results to recalculate Shannon entropy, incorporating the experimentally determined reactivity profiles as pseudo-energy constraints (Supplementary Figure S7). The obtained baseline entropy levels were lower than those predicted in silico by RNAstructure, but the overall trend for variant effects remains the same, confirming that most variants increase the entropy of the miRNA precursors.

**Figure 4.**
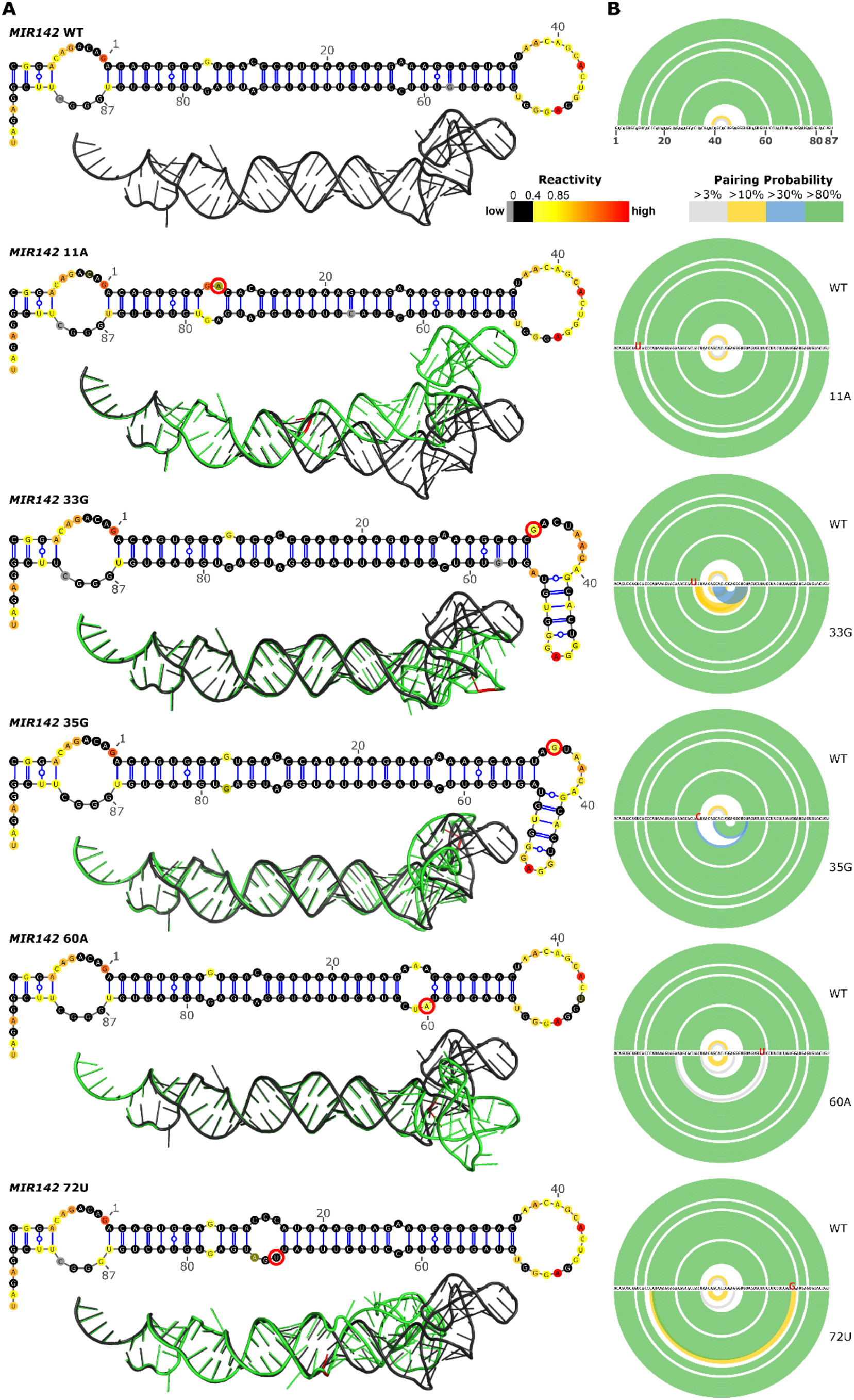
SHAPE-MaP analysis of secondary structures adopted by miR-142 precursors. **A)** Secondary (above) and spatial (below) structures of the pre-miR-142 WT and five variants predicted based on SHAPE-MaP reactivity profiles. Mutations were introduced at the indicated nucleotide positions, with one variant shown per panel. Nucleotides are colored according to normalized SHAPE reactivity values: grey indicates no data (<0), black represents no/very low reactivity (0–0.4), yellow corresponds to moderate reactivity (0.4–0.85), red denotes high reactivity (>0.85). This color gradient reflects nucleotide flexibility, with increasing reactivity corresponding to a greater likelihood of being single-stranded. Variants were selected to illustrate diverse structural outcomes observed among the 33 analyzed pre-miR-142 mutations (Supplementary Figure S3-5). **B)** The arcs represent the probabilities of base pairing for WT and the variants, with high-probability pairs highlighted in green. Each arc shows the probabilities for 87 nucleotides.

Using the combined SHAPE-MaP and computational data, we generated spatial (3D) structure models of miRNA precursors (35 *MIR142* variants and 16 *MIR205* variants). As shown in Figure 4A, Supplementary Figure S3, and S5 variants resulted in various structural deformation, including local changes, manifested by bending or straightening of the duplex helix axis (e.g., *MIR142* 11A, 28U, 83U and *MIR205* 28A, 33A) and changes in the apical loop layout (e.g., *MIR142* 29C, 33G, 35G, 58A and *MIR205* 53U, 66G). The experiment demonstrated that many of the tested single-nucleotide variants result in severe aberrations in miRNA precursor geometry, which likely affect recognition, interaction, and processing of the precursor by the miRNA biogenesis machinery, thereby altering miRNA quantity (miRNA levels) and quality (isomiR distribution).

### Overall impact of sequence variants on miRNA gene function

To summarize the effects of miRNA gene mutations, we compiled variant effects across all tested miRNA gene properties (normalized as ratios or differences relative to WT) and visualized them in a composite heatmap graph (Figure 5, Supplementary Table S4). The summary showed that each variant affects at least one tested property, and many affect multiple properties. Visual examination of Figure 5 also revealed that variant effects on some properties are not fully independent. To formally analyze relationships among variant effects, we conducted a pairwise correlation analysis of all tested properties. As shown in Supplementary Figure S8A, meaningful (significant) correlations exist between certain properties. Particularly prominent are positive correlations among the effects of mutations on silencing of different miR-142-3p targets, consistent with a universal sequence-dependent mechanism of target silencing and further validating the reliability of target silencing experiments. Negative correlations, on the other hand, are observed between mutation effects on ΔG and other measures of miRNA precursor structure, including Shannon entropy and SHAPE reactivity. Interestingly, the effect of variants on Shanon entropy also shows substantial negative correlations (R from -0.32 to -0.51) with the effects of variants on target silencing (both 5p and 3p), indicating that computationally predicted entropy may serve as an indicator of the functional effect (deleteriousness) of miRNA gene mutations (45). Similar relationships among the tested properties were also revealed by principal component analysis (PCA) (Supplementary Figure S8B), which further visualized clusters of mutations grouped by their combined structural, thermodynamic, and functional profiles.

**Figure 5.**
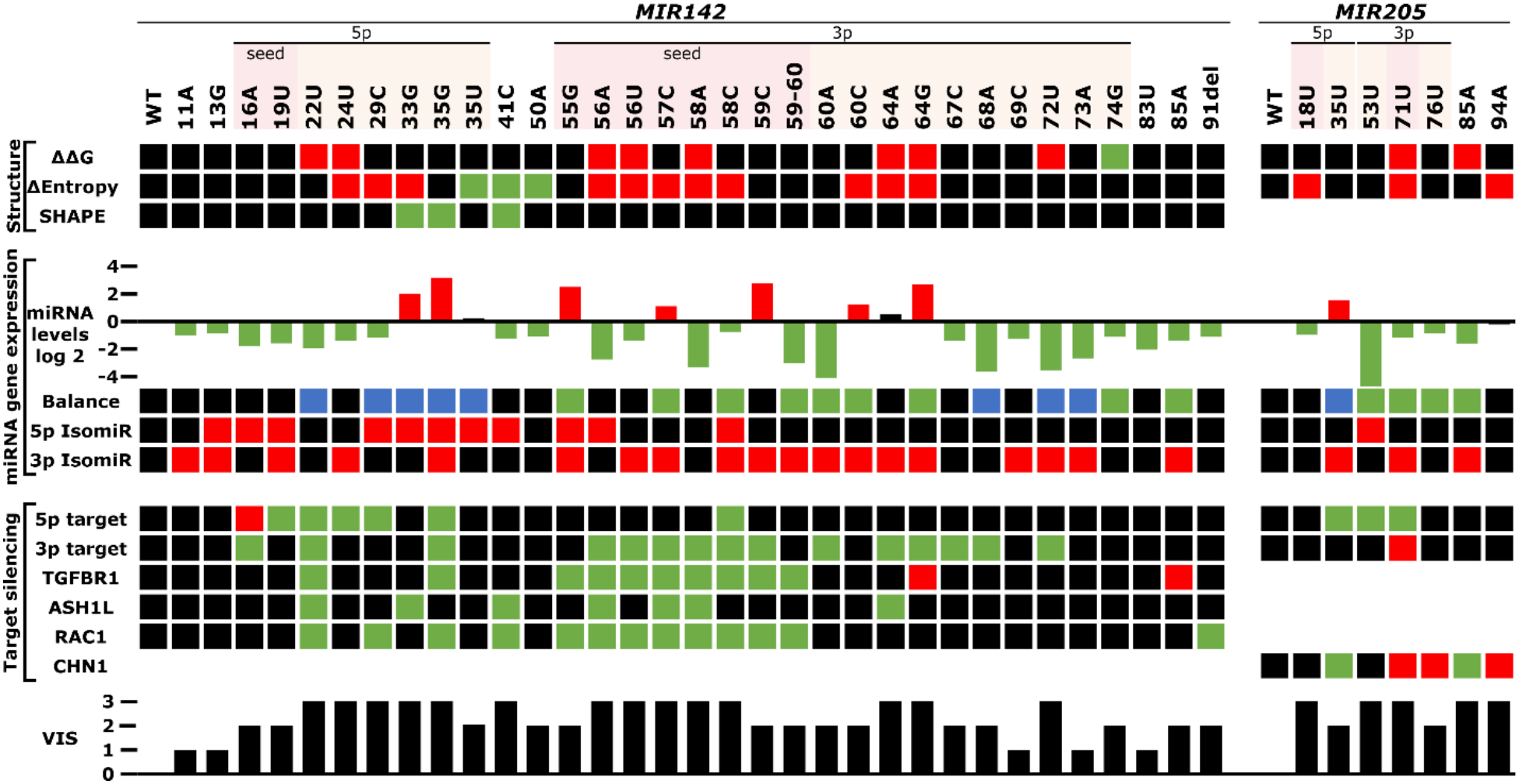
Integrative functional landscape of *MIR142* and *MIR205* variants. Multi-track profile summarizing the categorized effects (statistically significant or exceeding the assumed threshold) of the tested *MIR142* (left panel) and *MIR205* (right panel) variants relative to WT (either subtracted from or divided by WT values). Red and green indicate values higher and lower than WT, respectively, except for balance, where blue and green indicate a shift in favor of the 5p and 3p strands, respectively. From the top: the following effects (rows) are grouped into three categories: Structure, miRNA gene expression, and Target silencing. **ΔΔG:** Variants with ΔG differing from WT by at least 10%; above (red), below (green). **ΔEntropy**: Variants with Shannon Entropy differing from WT by at least 10%; above (red), below (green). **SHAPE**: Variants that change SHAPE reactivity relative to WT, defined as having a Pearson correlation coefficient with WT ≤0.9 (red). **miRNA levels log2**: Variants showing changes in total (5p and 3p) miRNA levels relative to WT expressed as log₂ values, with statistically significant changes defined as Z-score ≥2; values above WT (red) and below WT (green). **Balance**: Variants showing a shift in 5p/3p strand balance in favor of the 5p strand (blue) or the 3p strand (green), defined as mutations with log2(5p/3p) ≥2 or ≤-2 relative to WT, respectively. **IsomiR (5p or 3p)**: Variants showing differences in isomiR profiles relative to WT, expressed as the distance between isomiR profiles separately for the 5p and 3p strands; Changes greater than 0.5 are highlighted in red. **Silencing Efficiency**: Variants showing changes in silencing efficiency relative to WT, with significant increases (red) and decreases (green), based on differences in RLU between individual variants and the WT control (one-way ANOVA followed by Dunnett’s post hoc test). **VIS (variant impact score):** Variants showing different levels of functional impact relative to WT, quantified on a four-level scale (0–3), where 0 indicates no change and 3 maximal alteration (see Methods).

To assess the overall effect of variants, we developed a variant impact score (VIS), ranging from 0 (not functional) to 3 (maximally functional). The score was built on the effect of a variant across 3 categories: (i) structure, including ΔΔG, Shannon entropy, and SHAPE reactivity; (ii) miRNA gene expression, including total miRNA level, miRNA 5p/3p strand balance, and isomiR pattern properties, and (iii) target silencing, including perfect-match and natural target silencing properties. A variant was classified as functional in a particular category if it showed a significant or threshold-exceeding difference from WT in at least one of the category’s properties. 22 of the 40 (55%) variants scored in the structure category, 40 (100%) in the miRNA gene expression category, and 31 (78%) in the target silencing category. Altogether, each variant received at least 1 point, 16 (40%) variants received 2 points, and 19 variants (48%) received 3 points. Although all variants show some functional consequences, the variants with the highest impact score (more profound functional effects) tend to cluster in the miRNA duplex strands (regardless of which strand is predominant), whereas the variants with lower scores (less profound consequences) tend to occur in flanking sequences (Figure 5). An interesting example is the variant *MIR205* 71U, located on the 3p strand at the apical end of the miRNA duplex, which destabilizes the duplex end. This variant reverses the predominance of miRNA strands in favor of miR-205-3p (almost absent in WT) and induces silencing of the miR-205-3p perfect-match target. This reversal of strand dominance is consistent with the notion of preferential loading onto the miRISC complex and stabilization of the strand with the more relaxed 5p end (4). A similar effect, but in favor of the miR-142-5p strand, is shown by variants *MIR142* 16A and 72U, located on the 5p and 3p sides of the basal duplex end, respectively. The summary also showed that variants in miRNA biogenesis regulatory motifs, such as *MIR142* 50A affecting the GGGU (recognized by KRSP) (46) motif in the loop sequence or 91del affecting the CNNC (bound by SRSF3) (47) motif in the 3p flanking sequence, are associated with decreased miRNA levels and reduced silencing of corresponding miRNA targets, whereas variants in direct proximity to DROSHA/DICER1 cleavage sites, such as *MIR142* 13G, 73A, and *MIR205* 53U, result in aberrant isomiR profiles.

Finally, we compared the effects of variants with the occurrence of *MIR142* mutations in hematologic malignancies (48). The comparison showed striking overlap between the region overmutated in blood cancers, particularly in myelodysplastic syndromes/acute myeloid leukemia (MDS/AML) and diffuse large B-cell lymphoma (DLBCL), and the region harboring mutations with the most profound functional effects (positions 55 to 60; Figure 5). Among the analyzed variants, the highest variant score (score=3) was observed in 4/6 variants reported in CLL, 3/4 in MDS/AML, and 8/19 in DLBCL and all of the tested variants that were recurrently reported in blood malignancies (hotspot mutation) scored 2 or 3.

## DISCUSSION

The impact of genetic variants on miRNA gene function is a largely neglected area of research, and studies of miRNA gene variants are almost exclusively limited to seed-sequence variants, while other variants are considered of unknown significance or simply ignored. To shed more light on and better understand the molecular consequences of sequence variants in miRNA genes, we have conducted the most in-depth experimental study of genetic variants in miRNA genes, in both the number of variants tested and the breadth of their consequences. We systematically analyzed the effects of 40 sequence variants in two well-conserved and biologically relevant miRNA genes. Among the properties examined were effects on miRNA precursor structure, the quantity and quality of the resulting miRNA, and the silencing of miRNA targets. The analysis showed a substantial impact of the mutations on miRNA genes, with all mutations affecting at least one tested property and most affecting multiple properties. We found that variants across all subregions of the miRNA gene – not just the seed region – may exert deleterious effects on miRNA genes, ranging from almost complete attenuation of mature miRNA (*MIR142* 60A, 72U, and *MIR205* 53U) or impaired target silencing (*MIR142* 57C, 58A, and *MIR205* 35U) to aberrant guide strand selection (*MIR142* 33G, 35G, *MIR205* 71U). Such quantitative changes fundamentally alter the active miRNA molecule in the cell, creating alternative pathways of action while disrupting those normally regulated by WT miRNAs. While the variant functionality classification we used may oversimplify the spectrum of functional effects and, in some cases, may not capture the relative magnitude or context-specific impact of individual variants, it still offers a clear and systematic approach to summarize complex, multi-level effects. Generally, our observations are consistent with the notion that miRNA precursors are relatively fragile structures that may be affected even by minor sequence aberrations, thereby compromising their proper biogenesis and function.

Our results are also consistent with two other, more systematic studies of the consequences of miRNA gene variants, including an older study investigating the molecular effects of several common SNP variants (20) and our recent computational analysis of somatic miRNA gene mutations in hundreds of TCGA cancer samples (29, 32). Despite different approaches and scales, both studies, generally consistent with our current study, showed that variants in different parts of miRNA genes commonly affect miRNA biogenesis, resulting in aberrations in miRNA levels, 5p/3p strand balance, and the precision of miRNA processing (isomiR profiles). However, these studies had their own limitations. For example, the analysis of mutations in cancer samples, despite the obvious advantages of analyzing naturally occurring mutations in their natural genomic contexts, is limited by inherent heterogeneity in cancer samples, differences between cancer types, the low allelic level of most analyzed mutations, often contaminated with WT DNA from surrounding normal cells, and the low levels or absence of many miRNAs of interest in particular cancer samples. The analysis of mutations in cancer samples was also limited to mutations located in mature miRNAs detectable at the RNA level. All those limitations, which severely decreased the power of the analysis and drastically reduced the number of analyzable variants, were overcome in our current study, in which the effects of miRNA gene variants were studied under controlled experimental conditions using a cellular overexpression system, which minimized background variability, thereby strengthening the robustness and reliability of our conclusions. Additionally, focusing on only two miRNA genes enabled direct comparisons between variants, avoiding confounding effects from differences in gene context. However, given the universal character of the miRNA biogenesis machinery, its intolerance to sequence and structural variants observed in our model is likely applicable to a broad range of canonical miRNA precursors. Moreover, the fact that selected miRNA genes are overmutated in cancer and that some of the selected mutations are cancer hotspots implicated in carcinogenesis (17, 26, 31, 34, 48) suggests that the variants tested here may have biological relevance.

Disruption of evolutionarily conserved sequence motifs may compromise key recognition signals required for efficient and accurate miRNA biogenesis. These include, but are not limited to, the basal UG, GHG, and CNNC motifs and the apical UGU motifs (11), as well as the recently identified GYM, mWCU, and YCR motifs spanning the DICER1 cleavage site, which anchors the double-stranded RNA-binding (dsRBD) domain of DICER1 (9) or the GWG motif with a 3’ bulge in the lower stem, which promotes miRNA processing (49). Understanding the requirements of these motifs helps explain why even variants with minimal structural impact can compromise miRNA production. We showed that variants affecting these motifs were consistently associated with decreased miRNA levels (e.g., *MIR142* 24U affecting the UG motif in the 5p flanking sequence; 58A, 58C affecting the UGU motif; and 91del affecting the CNNC motif in the 3p flanking sequence), underscoring their functional importance in regulating miRNA biogenesis.

Additionally, we showed that variants located near DROSHA/DICER1 cleavage sites (e.g., *MIR142* 13G, 73A, and *MIR205* 53U), including those outside the miRNA duplex, lead to the production of aberrant isomiRs, consistent with the previously described importance of these regions for accurate miRNA processing (10, 12, 13, 50). Although the loss of these sequence motifs, which serve as molecular anchors for precise cleavage, may not completely prevent miRNA production, it may force the processing enzymes to rely on alternative, suboptimal recognition signals, resulting in substantial changes in the heterogeneity of the released miRNAs.

Because previous results suggest an important role for structural aberrations in how mutations affect the proper functioning of miRNA genes (32), we paid special attention to the effects of variants on miRNA precursor structure. Our structural analysis revealed multiple layers of perturbations induced by miRNA gene variants. We found that these variants consistently reduce overall stability and increase the Shannon entropy of the precursors, indicating a shift from stable, well-defined structures toward more dynamic ensembles of suboptimal conformations. To enhance the biological relevance of the analyzed structures, we leveraged the generated cellular models, in which precursor structures were determined by chemical probing using the SHAPE-MaP approach. This was the first analysis of the individual miRNA precursor structure in the cellular environment, allowing us to account for real cellular conditions, including potential protein interactions that could affect the structure. The only previous study of miRNA precursor structure in the cellular environment examined the miR-17-92 cluster and focused on changes induced by protein interactions, rather than on changes resulting from sequence variants in individual miRNA precursors (51). Our results suggest that sequence variant-induced “structural loosening” renders miRNA precursors less optimal substrates for the miRNA biogenesis machinery, which requires specific hairpin geometry to ensure precise cleavage (49, 52). They also demonstrate that local structural perturbations induced by sequence variants are generally insufficient to completely destroy the precursor hairpin structure, thereby preventing recognition of the precursors by miRNA biogenesis machinery, but often compromise the precision and accuracy of miRNA processing.

A side observation from our research was the poor validation of predicted miRNA targets. Of 21 targets predicted with TargetScan with high confidence for the 5p and 3p miRNAs of *MIR142* and *MIR205*, many of which were also confirmed in published studies, only 4 targets, including 3 for miR-142-3p and 1 for miR-205-5p, were downregulated in our preliminary target-selection experiment (Supplementary Figure S2B). This discrepancy underscores the known high false-positive rates of target prediction algorithms (53, 54) and highlights the necessity of experimental validation.

In summary, to the best of our knowledge, our study offers the most comprehensive experimental analyses of the effects of sequence variants in miRNA genes, demonstrating that they broadly disrupt miRNA levels, isomiR profiles, and strand balance. The results indicate that the functional consequences apply to variants across all miRNA gene subregions and extend well beyond disruption of canonical seed-mediated interactions. Consequently, such sequence alterations frequently render miRNAs – such as the cancer-associated *MIR142* and *MIR205 –* dysfunctional regulators. With the growing use of whole-genome sequencing, our findings provide a critical foundation for distinguishing functionally relevant pathogenic lesions from incidental mutations in non-coding regions. Ultimately, our results emphasize that genetic variants within miRNA genes are potent sources of deleterious variants (mutations) and should not be ignored but considered plausible candidate functional variants, especially when identified in miRNA genes functionally related to the phenotype (disease) of interest.

## METHODS

### Cell lines

HEK293T, MCF-7 and SK-MEL-28 cells obtained from the American Type Culture Collection (ATCC) were maintained at 37°C in a humidified atmosphere with 5% CO_2_ in high glucose (4.5 g/L) medium DMEM (Gibco, Waltham, USA) supplemented with 2 mM L-glutamine, 10% FBS, and penicillin/streptomycin/amphotericin B solution (Gibco, Waltham, USA). Cell lines with constitutive expression of the miRNA of interest (CD513B-1 SBI) were established by selecting transfected cells with 2 µg/ml puromycin. After selection, flow cytometry analysis of the puromycin-resistant cells showed that at least 92% were GFP-positive.

### miRNA gene expression

miRNAs were overexpressed from the modified pCDH-CMV-MCS-EF1α-GreenPuro Cloning and Expression Lentivector plasmid (CD513B-1 SBI). We cloned the most crucial part of the *MIR142* and *MIR205* miRNA genes (coding pre-miRNA precursor with 25 nt flanking sequences) from genomic DNA isolated from HEK293T cells. Various sequence variants were generated by PCR with primers (Supplementary Table S1) introducing specific mutations into the miRNA gene insert and sequences for restriction enzymes, which were subsequently cloned between EcoRI and NotI sites with Anza™ T4 DNA Ligase (Invitrogen, Waltham, USA). To each plasmid, we also added an expression cassette for the reference miRNA gene – miSafe under the control of a separate promoter, used as a control in RNA sequencing to compensate for differences in transfection efficiency. miSafe is an artificial miRNA engineered to produce mature miRNA with reduced target sites in the human genome and minimal off-target side effects (55). Three of these plasmids, prepared for MIR142 variants, were created and preliminarily tested before (32). Plasmids were propagated in E. coli in LB medium with 100 ng/ml ampicillin at 37°C at 220 revolutions per minute. Correct assembly of the cloned constructs was verified by colony PCR followed by Sanger sequencing. The *MIR142* 91del variant was unintentionally generated during cloning and was included in further analyses. Verified plasmids were isolated using the GeneJET Endo-free Plasmid Maxiprep Kit (Thermo Scientific, Waltham, USA).

### Target sequences prediction

Predictions of miRNA targets were performed using TargetScan Custom (release 5.2) (41). We selected targets for experimental validation based on the level of complementarity between target gene 3’UTR and miRNAs, the number of binding sites in a given 3’UTR, as well as the number of publications reporting these interactions gathered in miRTarBase (56).

### Dual-luciferase reporter assay

miRNA target sequences were cloned into the pmiRGLO plasmid (Promega, Madison, USA). Natural target sites in the UTRs of predicted targets were amplified from HEK293T cells DNA by PCR with specific primers (Supplementary Table S2) that added restriction enzyme sites and, whereas perfect match target sequences, fully complementary to miRNA, were synthesized as oligonucleotides (Merck KGaA, Darmstadt, Germany).

24 hours prior to transfection, HEK293T cells were seeded into a 24-well plate in medium without antibiotics. Co-transfection was conducted using Lipofectamine™ 2000 (Invitrogen, Waltham, USA) to deliver 150 ng of a plasmid expressing miRNAs and 75 ng of a plasmid containing the target sequence per well. The positive control was a sequence complementary to the luciferase gene designed to cause a strong reduction in its expression from the pmiRGLO vector. The negative control was the CD513B-1 SBI vector without the miRNA sequence of interest. After 24 hours, cells were harvested to perform dual-luciferase reporter assays (Promega, Madison, USA) according to the manufacturer’s instructions. All experiments were performed in at least triplicate.

### small RNA-sequencing

For HEK293T cells transfected using Lipofectamine (Lipofectamine 2000, Invitrogen, Waltham, USA) and 4 μg of plasmid carrying the miRNA as well as for cell lines with constitutive expression of the miRNA of interest, total RNA was isolated using TRIzol reagent (Invitrogen, Waltham, USA) according to the manufacturer’s recommendations. For transiently transfected HEK293T cells, RNA isolation was performed 24 hours post-transfection. The RNA was treated with DNase I (Invitrogen, Waltham, USA) and its quality was assessed using Agilent RNA 6000 Nano (RNA Nano Chip, Agilent, Santa Clara, USA) or High Sensitivity RNA ScreenTape (Agilent, Santa Clara, USA). Samples with RIN >9 were used for library preparation. Small RNA library and sequencing was performed by the Novogene Company using an NEB Next Multiplex Small RNA Library Prep Set for Illumina and Illumina HiSeq 6000 system in single-end 50 bp mode, to obtain at least 1.5 M reads per sample. Experiments were performed in duplicate or triplicate. Raw sequencing reads in FASTQ format were stripped of adaptors using the fastx_clipper tool and then filtered for quality using the fastq_quality_filter tool from FASTX-Toolkit (http://hannonlab.cshl.edu/fastx_toolkit/). We applied filtration parameters, keeping only reads with 95% of bases with Phred quality score ≥ 20. Then, we condensed the data using fastx_collapser and extracted reads of length 16-30. After filtering for quality, we mapped them to reference miRNA precursors from miRBase (57) using Bowtie (58).

In downstream analysis, we considered mature miRNAs (5p or 3p) as all the isomiRs that start up to 10 nucleotides upstream or downstream of the main (most frequent) sequence according to miRBase v23.1 (57). For each strand, we distinguished the 3 most frequent isomiRs, and the remaining were aggregated into one group, ‘other isomiRs’. The level of each miRNA of interest was normalized using reads per million (RPM) for the reference miRNA to obtain relative miRNA expression presented in the figures. We followed the nomenclature introduced by Loher et al. (40), in which isomiR start and end positions are annotated relative to the canonical miRNA sequence (0/0) from miRBase. For each isomiR, the shifts at the 5′ and 3′ ends are indicated, and positive values denote downstream shifts, whereas negative values denote upstream shifts. For example, “−2/+1” indicates that the isomiR starts 2 nucleotides upstream and ends 1 nucleotide downstream relative to the canonical miRNA sequence indicated in miRBase. For each WT–variant miRNA pair, we calculated the distance between isomiR profiles, defined as the sum of differences in the fractions of all isomiRs (∑Δiso; values ranging from 0, indicating identical profiles, to 2, indicating completely distinct isomiR compositions) (32).

### RNA structure predictions

The secondary structures of miRNA (WT and variants) precursors and the Gibbs free energy (ΔG) of the structures were predicted using mFold (42) and visualized with VARNA (59). Three-dimensional structures were generated using RNAComposer software (60, 61) and visualized in PyMOL (The PyMOL Molecular Graphics System, Version 3.0 Schrödinger, LLC).

### In-cell RNA secondary structure probing with SHAPE-Map

The sampling procedure was performed according to WEEKS et al. (62) with modifications introduced to adapt the protocol for miRNA precursor analysis. Briefly: 2 mln HEK293T cells seeded 24 h earlier were transfected with 4 μg of miRNA plasmid and Lipofectamine 2000. 24 hours post-transfection, cells were harvested, washed, and resuspended in PBS. Next, cells were treated with NAI (2-methylnicotinic acid imidazolide) - SHAPE reagent dissolved in DMSO to a final concentration of 100 mM. After 15 min incubation at 37°C, NAI was deactivated by adding DTT (Dithiothreitol). The negative control cells were treated in the same way, except for the NAI addition. Next, cells were centrifuged and washed twice with PBS. RNA isolation was performed by lysing the cells with TRIzol reagent, followed by phase separation using chloroform and DNase I (Invitrogen, Waltham, USA) treatment. Final RNA purification was performed using the phenol-chloroform extraction method. Subsequently, reverse transcription was performed using SuperScript II Reverse Transcriptase (Invitrogen, Waltham, USA) in an Mn^2+^-containing buffer. The purified cDNA was amplified by PCR using NEBNext Ultra II Q5 Master Mix (New England BioLabs) and specific primers (Supplementary Table S3), adding indexes for multiplexed sequencing. High-throughput NGS paired-end sequencing was performed on the NovaSeq instrument (Novogene, UK). Raw sequencing reads were processed using the ShapeMapper 2 pipeline (63), which aligns reads, detects mutation signatures introduced during reverse transcription, and calculates normalized per-nucleotide SHAPE reactivity scores. The resulting reactivity profiles were then used as pseudo-energy constraints in SuperFold (62), which incorporates SHAPE reactivity into thermodynamic folding algorithms to generate secondary structure predictions and base-pairing probability maps.

### Variant impact score

We introduced a variant impact score (VIS) that integrates all assessed properties into a simplified classification. The analyzed properties were grouped into three categories: (1) structure, including changes in ΔG, Shannon entropy, and SHAPE reactivity; (2) miRNA gene expression, encompassing both overall miRNA levels and isomiR distribution, including shifts in strand balance as assessed by small RNA-seq; and (3) target silencing efficiency across all analyzed targets. A variant was assigned one point for each category in which at least one parameter showed a significant alteration. The variant impact score was ultimately presented on a four-level scale (0–3), where 0 indicates no observed changes, and 3 represents maximal alteration, corresponding to all three categories being affected.

## Author contributions

AT: Data curation, Formal analysis, Investigation, Methodology, Software, Validation, Visualization, Writing – original draft

MM: Investigation, Methodology, Validation, Formal analysis, Writing—review and editing AAR: Investigation, Methodology, Writing—review and editing

DK: Data curation, Formal analysis, Software, Writing—review and editing WW: Investigation, Validation, Formal analysis, Writing—review and editing MWS: Data curation, Software, Writing—review and editing

HDK: Resources, Writing—review and editing KPW: Resources, Writing—review and editing

PK: Conceptualization, Formal analysis, Funding acquisition, Methodology, Supervision, Visualization, Writing – original draft, Writing—review and editing

PGM: Conceptualization, Data curation, Formal analysis, Funding acquisition, Methodology, Project administration, Supervision, Validation, Visualization, Writing – original draft, Writing—review and editing

## Data availability

The small RNA sequencing and SHAPE_MaP data were deposited in the National Center for Biotechnology Information (NCBI, http://www.ncbi.nlm.nih.gov/) under the archive SRA accession number PRJNA1401576

## Acknowledgements

This work was supported by research grants from the National Science Centre Poland: Polish National Science Centre grant 2020/39/D/NZ2/03106 and 2025/59/B/NZ2/03193 (PGM) Polish National Science Centre grant 2020/39/B/NZ5/01970 (PK)

## Supplementary Figures

**Supplementary Figure S1. Changes of miRNA level and isomiR distribution in cell lines stably expressing miRNA sequence variants.**

**Supplementary Figure S2. The impact of sequence variants on silencing efficiency of miRNA passenger strands and miRNA:target interactions.**

**Supplementary Figure S3. Three-dimensional structures of MIR142 and MIR205 variants**

**Supplementary Figure S4. Base-pairing probability maps for wild-type and pre-miR-142 sequence variants.**

**Supplementary Figure S5. SHAPE-MaP–derived secondary structures of wild-type and variants of pre-miR-142 precursors.**

**Supplementary Figure S6. SHAPE-MaP–derived reactivity values for wild-type and variants of pre-miR-142 precursors.**

**Supplementary Figure S7. The impact of sequence variants on the Shannon Entropy of miRNA precursors.**

**Supplementary Figure S8. Multivariate analysis and properties correlation for *MIR142* and *MIR205* variants.**

## Supplementary Tables

**Supplementary Table S1. Oligonucleotides for miRNA construct.**

**Supplementary Table S2. Oligonucleotides for target construct.**

**Supplementary Table S3. Primers for SHAPE_MAP.**

**Supplementary Table S4. VIS calculation.**

