## Supplementary Figures for "Genetic variants affect various properties and functions of miRNA genes"

### Tire et al. Cancer mutations turn key miRNAs into broken regulators

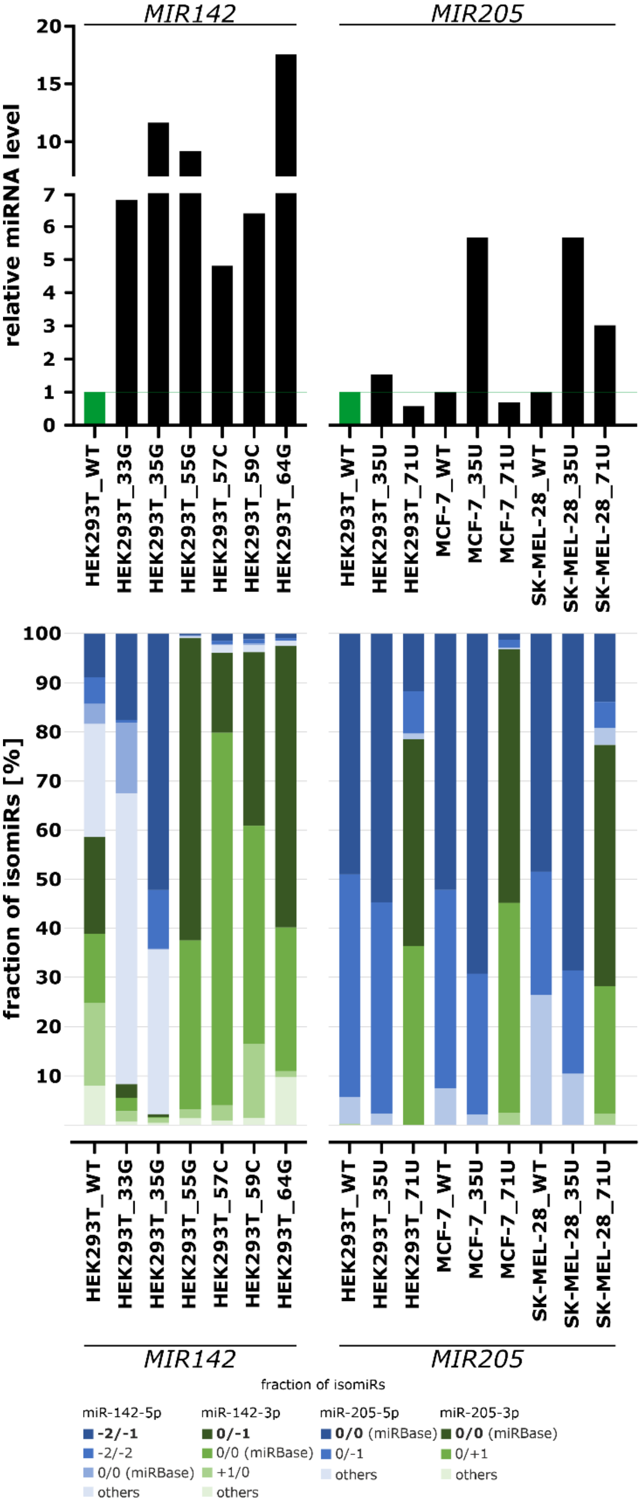


**Supplementary Figure S1. Changes of miRNA level and isomiR distribution in cell lines stably expressing miRNA sequence variants.** The upper panel shows the relative expression levels of mature miRNAs established in HEK293T, HeLa, MCF-7, and SK-MEL-28 cell lines stably expressing either analysed miRNA gene. Expression data are shown as fold change relative to WT (indicated with a line) within each cell line background. The lower panel displays the isomiR composition for each sample, shown as a percentage of total reads mapping to individual isomiR species derived from either the 5p or 3p arm. Different shades represent various isomiRs: blue colors correspond to 5p-derived isomiRs and green to 3p-derived isomiRs; the darkest shades indicate the major (most abundant) miRNA variants and lighter tones alternative isomiRs.

Suppl. Fig. S2

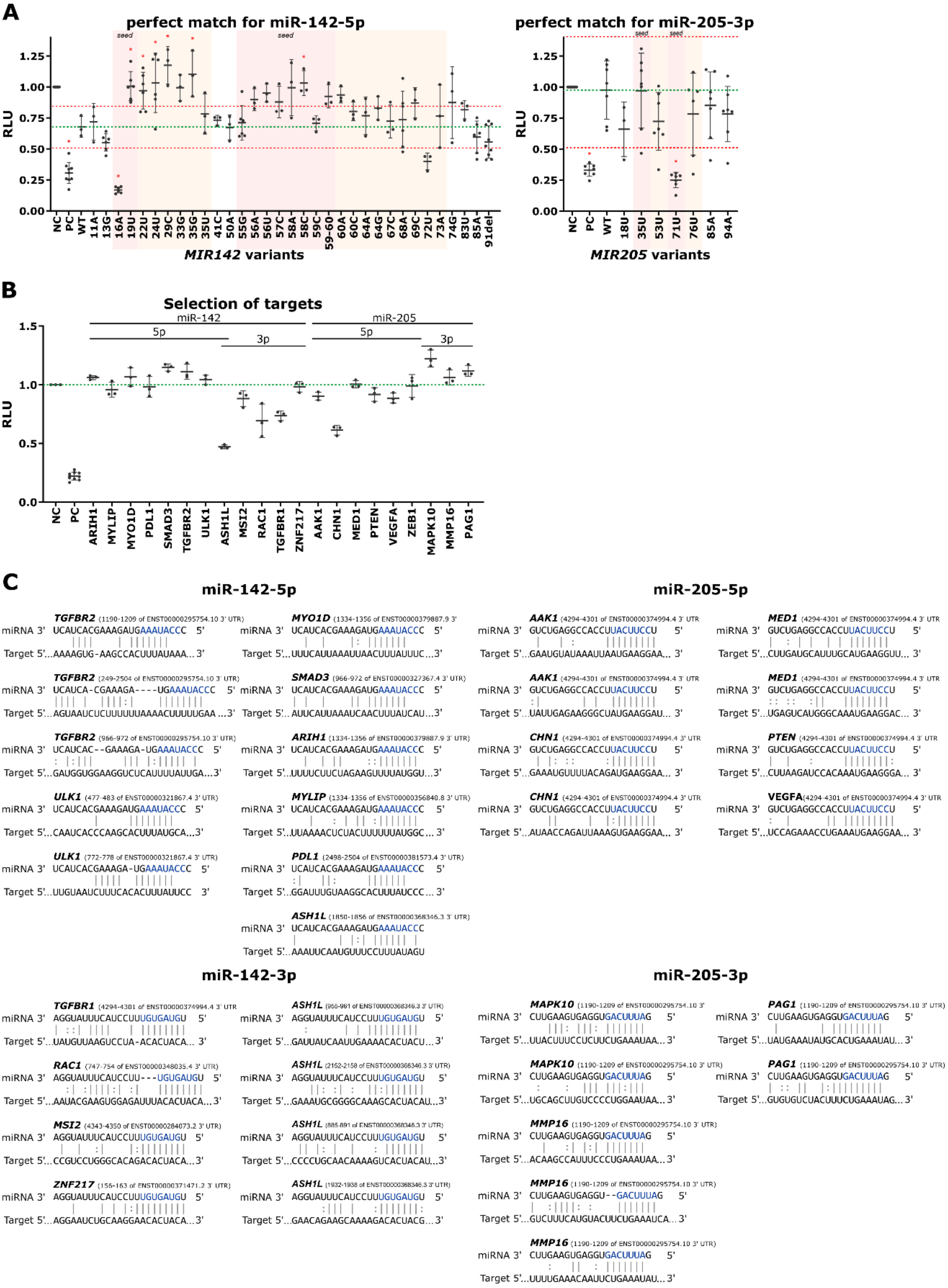


**Supplementary Figure S2. The impact of sequence variants on silencing efficiency of miRNA passenger strands and miRNA:target interactions.** A/B) Relative luciferase activity (RLU) is shown for wild-type silencing efficiency with tested targets. The figure scheme and statistics are as in the main Figure 2. C) Target predictions were derived computationally via TargetScan. Interactions were visualized using canonical base-pairing symbols, where “|” indicates Watson–Crick (A:U or G:C) pairing and “:” represents noncanonical or G:U wobble pairing. Notably, some targets, such as ASH1L and ULK1, exhibit more than one predicted binding site, which may enhance regulatory potential through cooperative or additive repression.

Suppl. Fig. S3

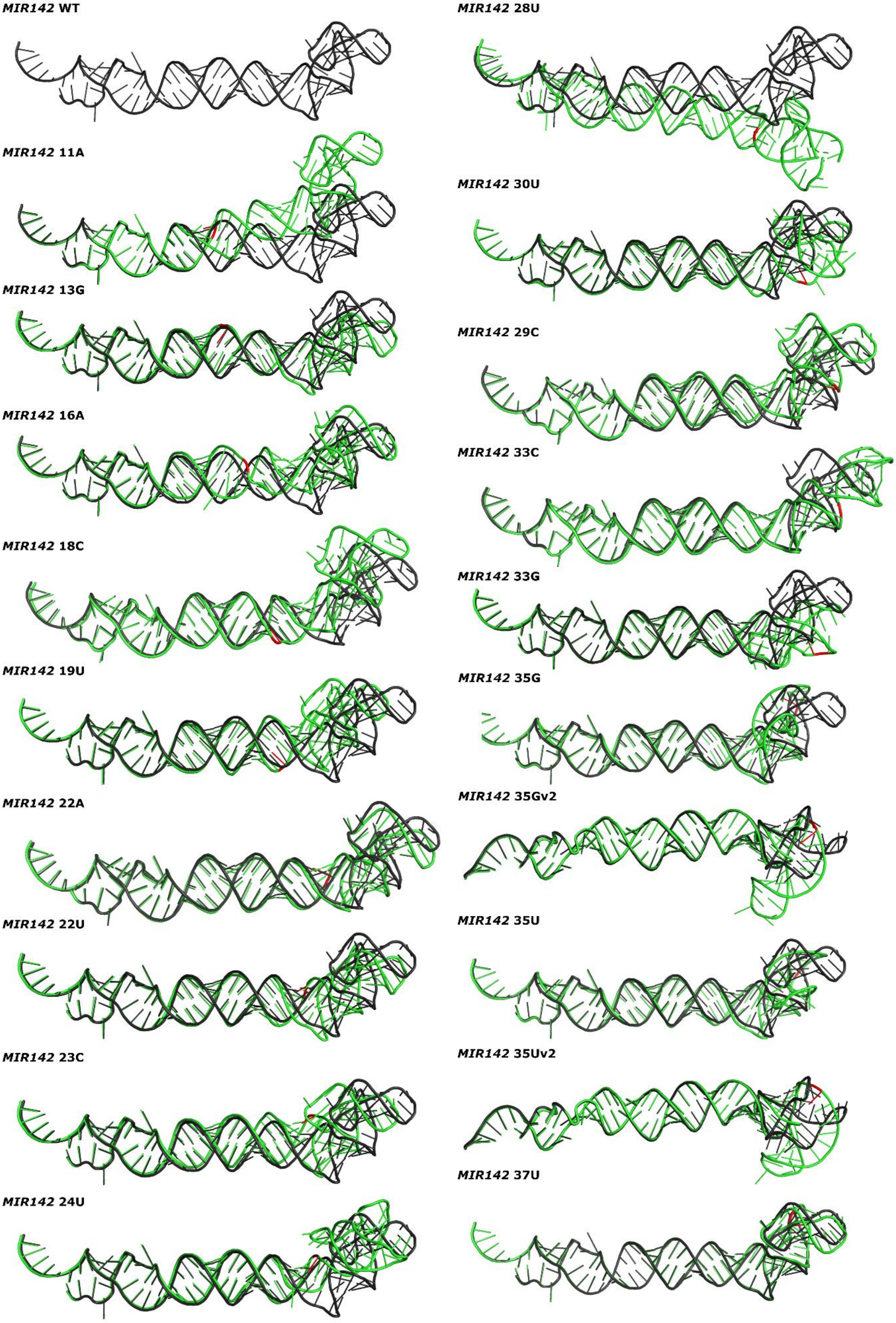

MIR142 WT
MIR142 11A
MIR142 13G
MIR142 16A
MIR142 18C
MIR142 19U
MIR142 22A
MIR142 22U
MIR142 23C
MIR142 24U
MIR142 28U
MIR142 30U
MIR142 29C
MIR142 33C
MIR142 33G
MIR142 35G
MIR142 35Gv2
MIR142 35U
MIR142 35Uv2
MIR142 37U

Suppl. Fig. S3

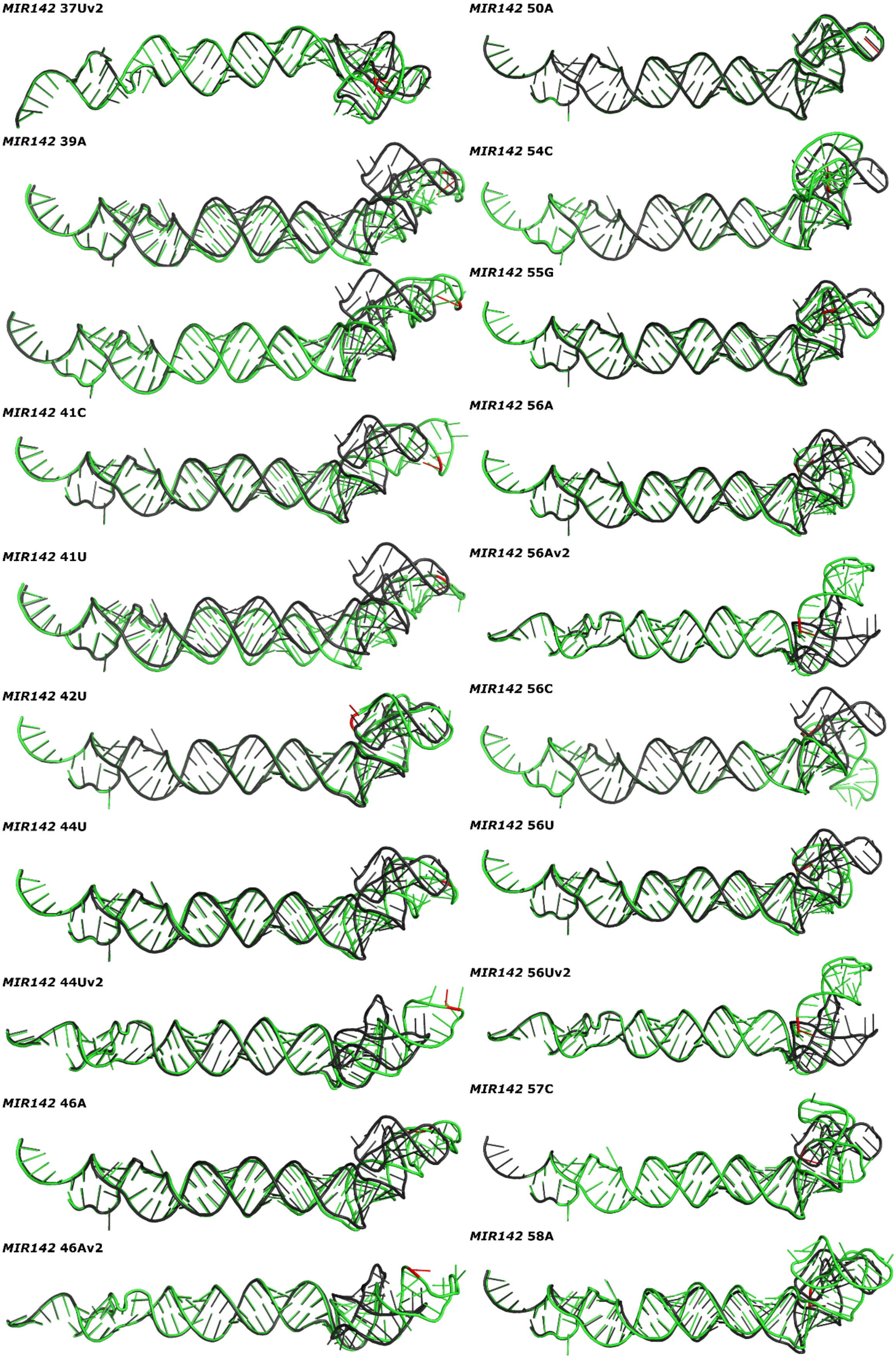

*MIR142* 37Uv2
*MIR142* 39A
*MIR142* 41C
*MIR142* 41U
*MIR142* 42U
*MIR142* 44U
*MIR142* 44Uv2
*MIR142* 46A
*MIR142* 46Av2
*MIR142* 50A
*MIR142* 54C
*MIR142* 55G
*MIR142* 56A
*MIR142* 56Av2
*MIR142* 56C
*MIR142* 56U
*MIR142* 56Uv2
*MIR142* 57C
*MIR142* 58A

Suppl. Fig. S3

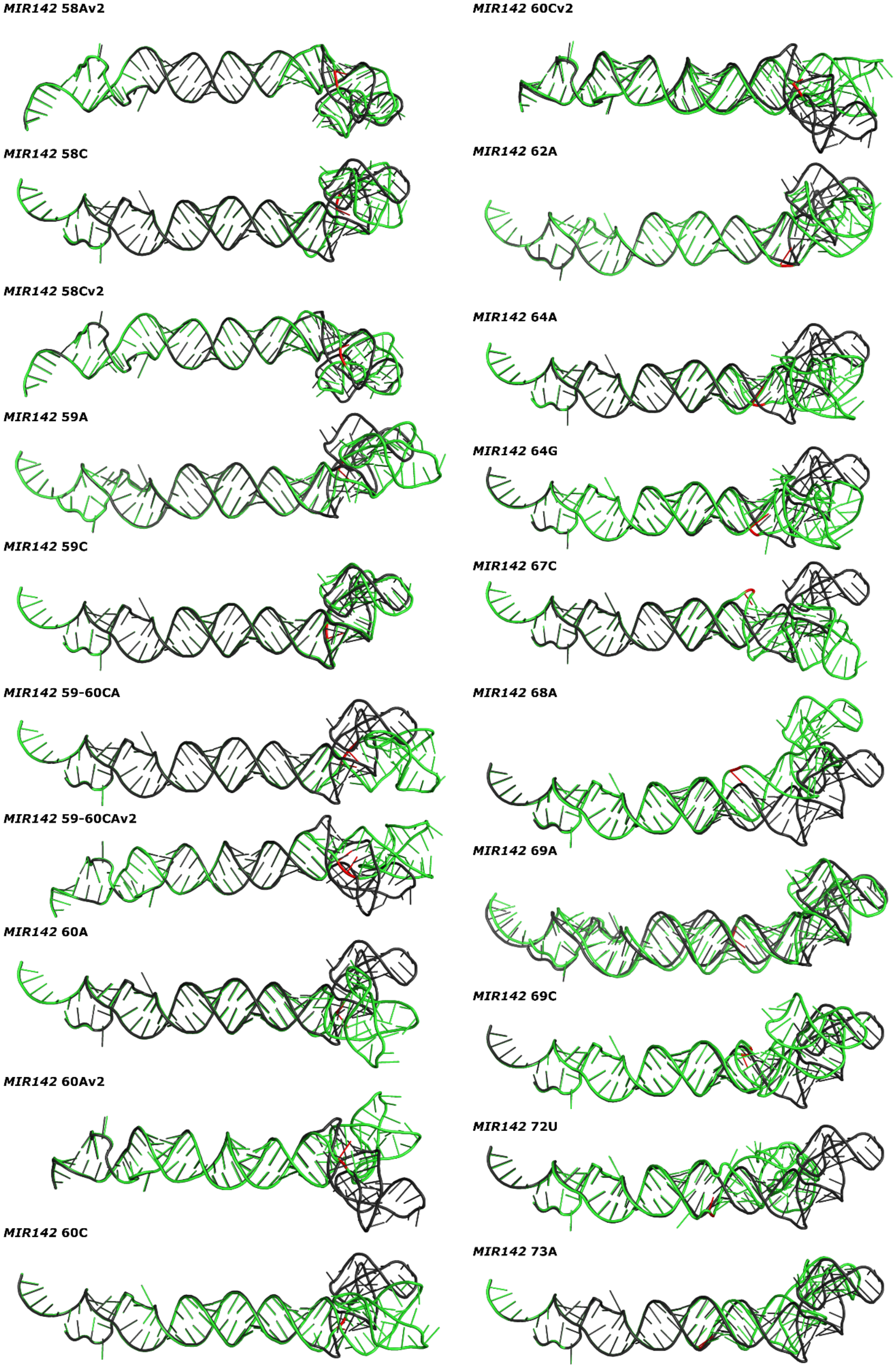

*MIR142* 58Av2
*MIR142* 58C
*MIR142* 58Cv2
*MIR142* 59A
*MIR142* 59C
*MIR142* 59-60CA
*MIR142* 59-60CAv2
*MIR142* 60A
*MIR142* 60Av2
*MIR142* 60C
*MIR142* 60Cv2
*MIR142* 62A
*MIR142* 64A
*MIR142* 64G
*MIR142* 67C
*MIR142* 68A
*MIR142* 69A
*MIR142* 69C
*MIR142* 72U
*MIR142* 73A

Suppl. Fig. S3

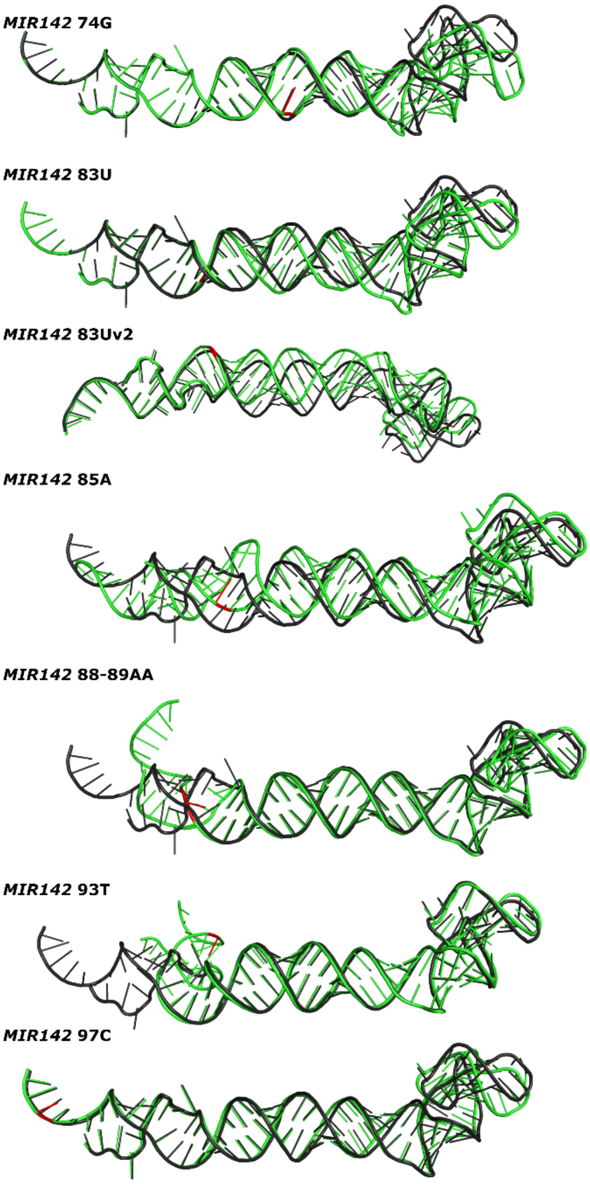


*MIR142* 74G
*MIR142* 83U
*MIR142* 83Uv2
*MIR142* 85A
*MIR142* 88-89AA
*MIR142* 93T
*MIR142* 97C

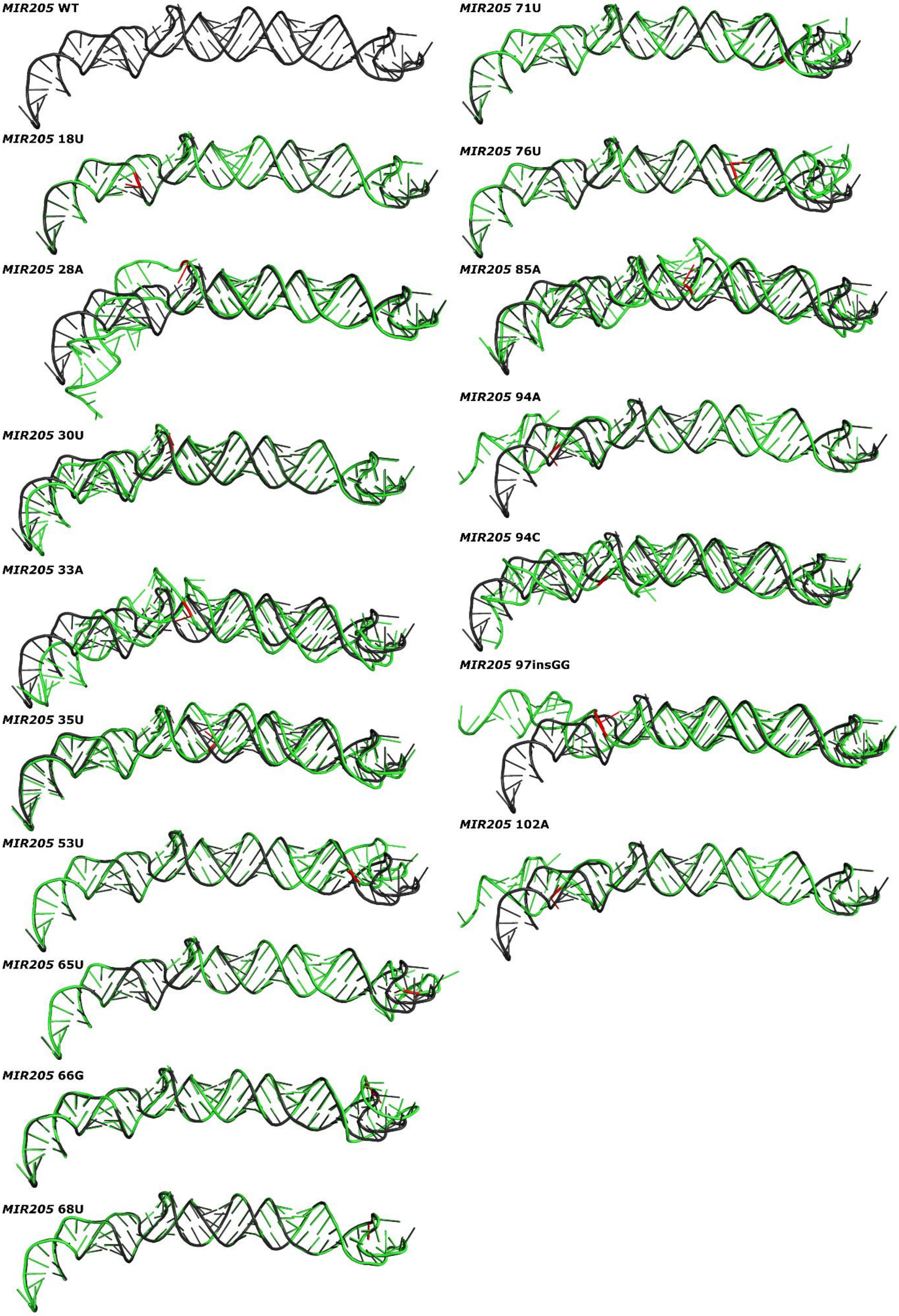



**Supplementary Figure S3. Three-dimensional structures of *MIR142* and *MIR205* variants.** Superimposed 3D structures of the wild-type (black) and mutant (green) precursors are shown. The position of the substitution and marked in red.

Suppl. Fig. S4

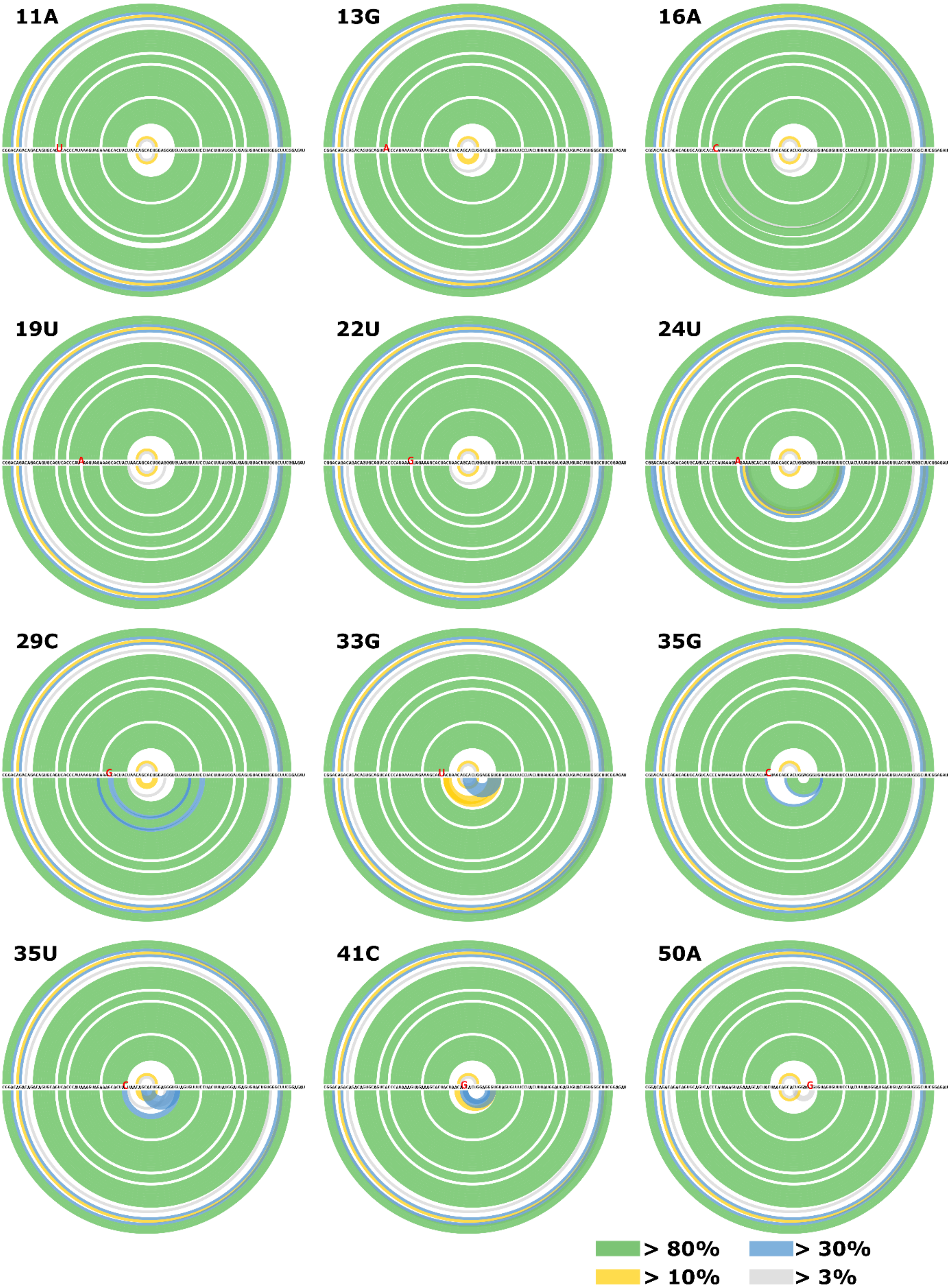

11A
U
13G
A
16A
C
19U
A
22U
G
24U
A
29C
G
33G
U
35G
C
35U
C
41C
G
50A
G
> 80%
> 30%
> 10%
> 3%

Suppl. Fig. S4

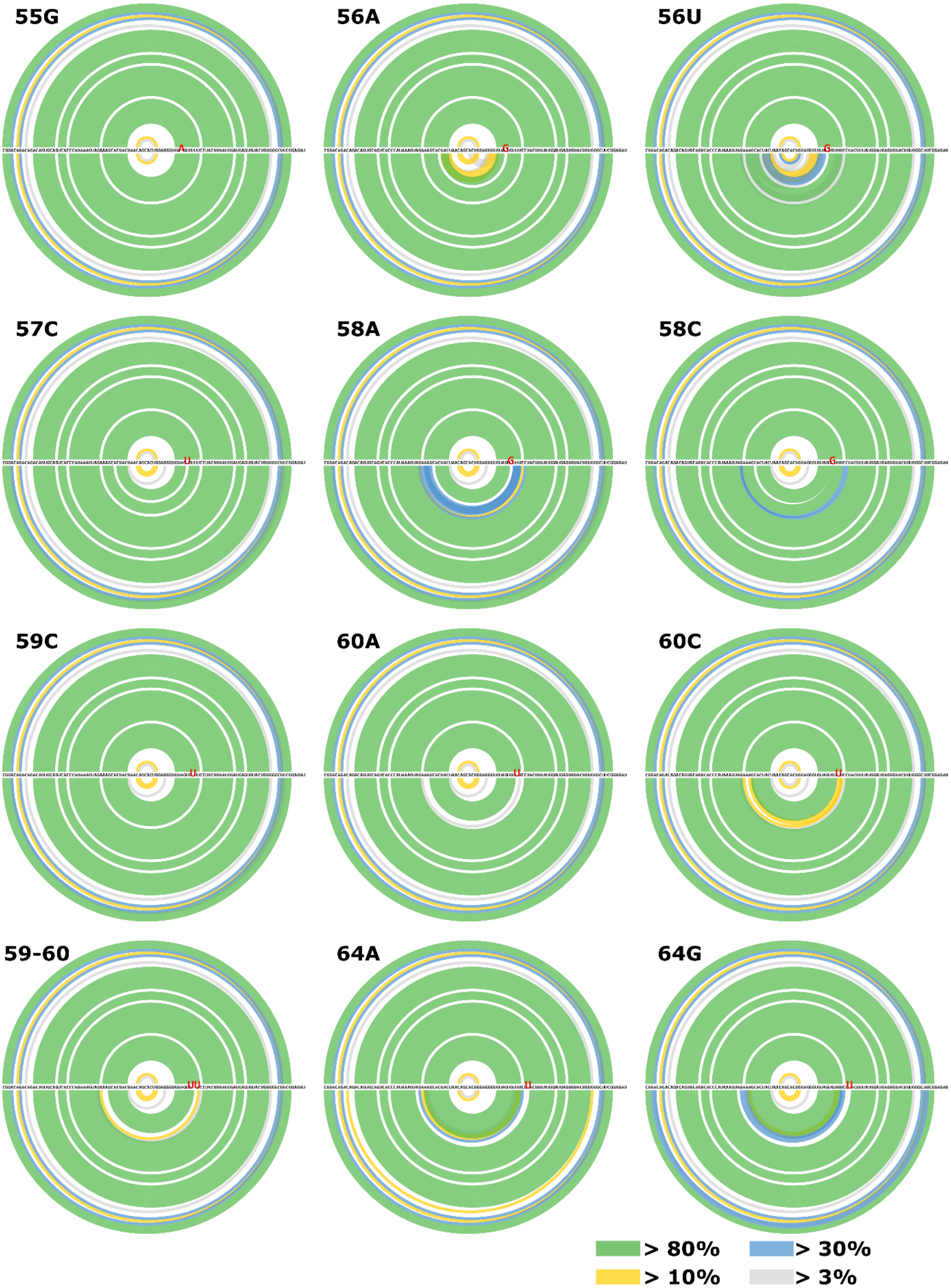

55G
A
56A
G
56U
G
57C
U
58A
G
58C
G
59C
U
60A
U
60C
U
59-60
UU
64A
U
64G
U
> 80%
> 30%
> 10%
> 3%

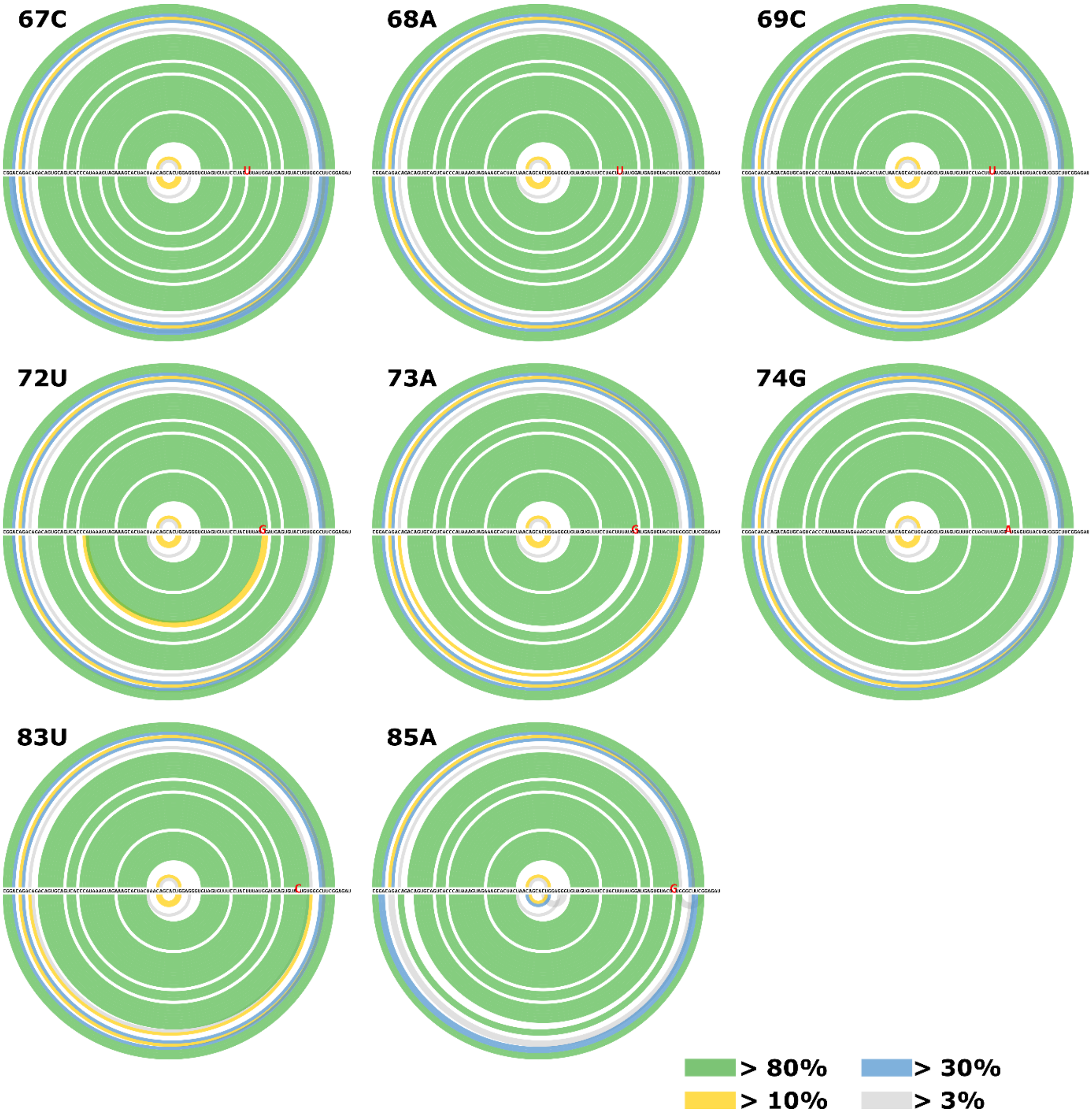


**Supplementary Figure S4. Base-pairing probability maps for WT and pre-miR-142 sequences variants.** Each circular panel presents the predicted RNA secondary structure of a specific single-nucleotide mutant of pre-miR-142 (lower half) compared to the WT (upper half). The nucleotide sequence is plotted radially, beginning on the left side (representing the 5′ end of the precursor), proceeding through the terminal loop (center of the circle), and ending on the right side (3′ end). Colored arcs indicate predicted base pairs, with colors corresponding to pairing probability values: green for high-probability interactions (>80%), blue for moderate (>30%), yellow for low (>10%), and grey for very low (>3%). Differences between the upper and lower half-circles visualize how each variant alters the predicted secondary structure.

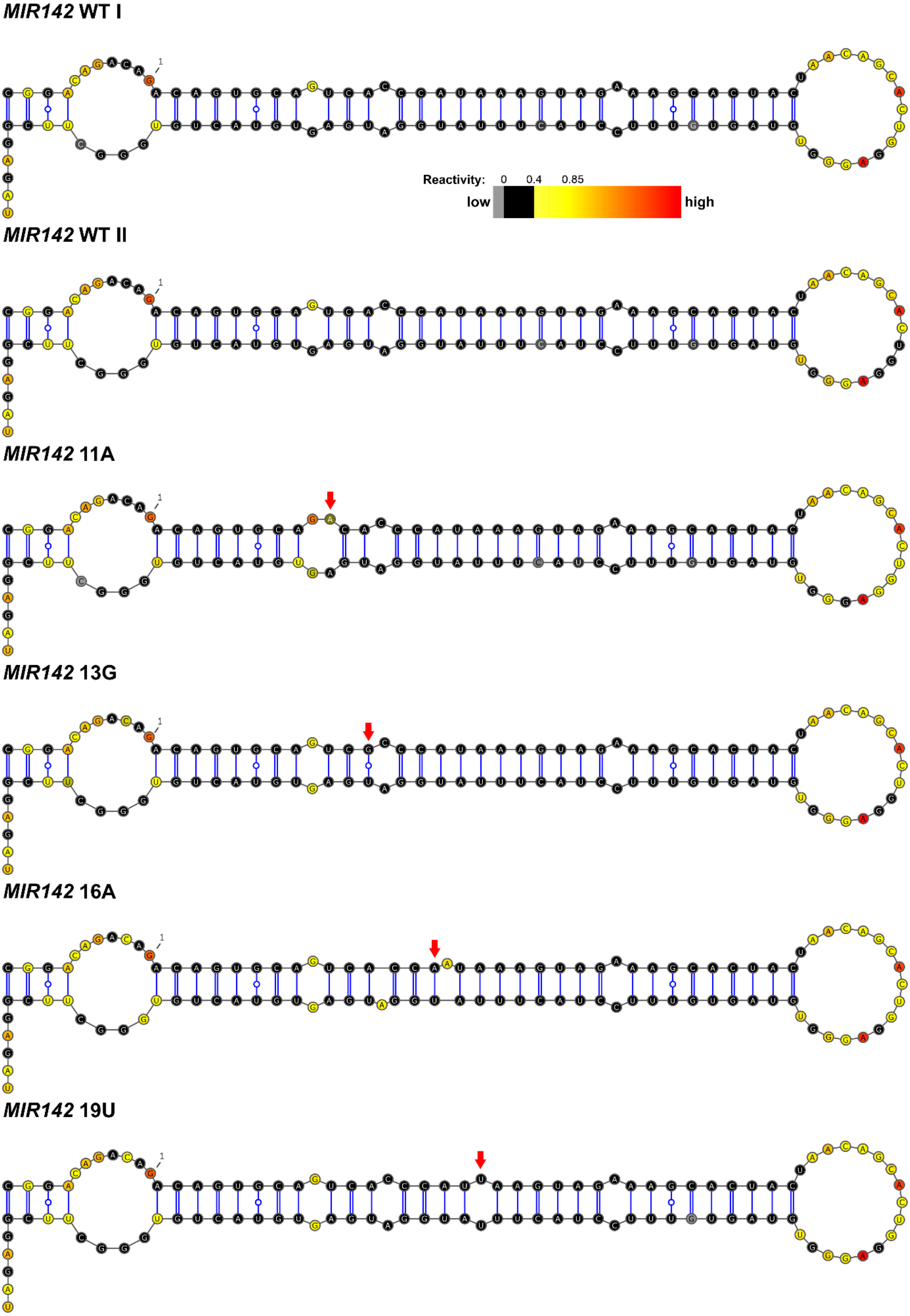

MIR142 WT I
1
CGGACAGACAGACAGUGCAGUCACCCAUAAAGUAGAAAGCACUACUAACAGCACUGGAGGGUGUAGUGUUUCCUACUUUAUGGAUGAGUGUACUGUGGGCUUCGGAGAU
Reactivity: 0 0.4 0.85
low
high
MIR142 WT II
1
CGGACAGACAGACAGUGCAGUCACCCAUAAAGUAGAAAGCACUACUAACAGCACUGGAGGGUGUAGUGUUUCCUACUUUAUGGAUGAGUGUACUGUGGGCUUCGGAGAU
MIR142 11A
1
CGGACAGACAGACAGUGCAGACACCCAUAAAGUAGAAAGCACUACUAACAGCACUGGAGGGUGUAGUGUUUCCUACUUUAUGGAUGAGUGUACUGUGGGCUUCGGAGAU
MIR142 13G
1
CGGACAGACAGACAGUGCAGUCGCCCAUAAAGUAGAAAGCACUACUAACAGCACUGGAGGGUGUAGUGUUUCCUACUUUAUGGAUGAGUGUACUGUGGGCUUCGGAGAU
MIR142 16A
1
CGGACAGACAGACAGUGCAGUCACCAAUAAAGUAGAAAGCACUACUAACAGCACUGGAGGGUGUAGUGUUUCCUACUUUAUGGAUGAGUGUACUGUGGGCUUCGGAGAU
MIR142 19U
1
CGGACAGACAGACAGUGCAGUCACCCAUUAAGUAGAAAGCACUACUAACAGCACUGGAGGGUGUAGUGUUUCCUACUUUAUGGAUGAGUGUACUGUGGGCUUCGGAGAU

Suppl. Fig. S5

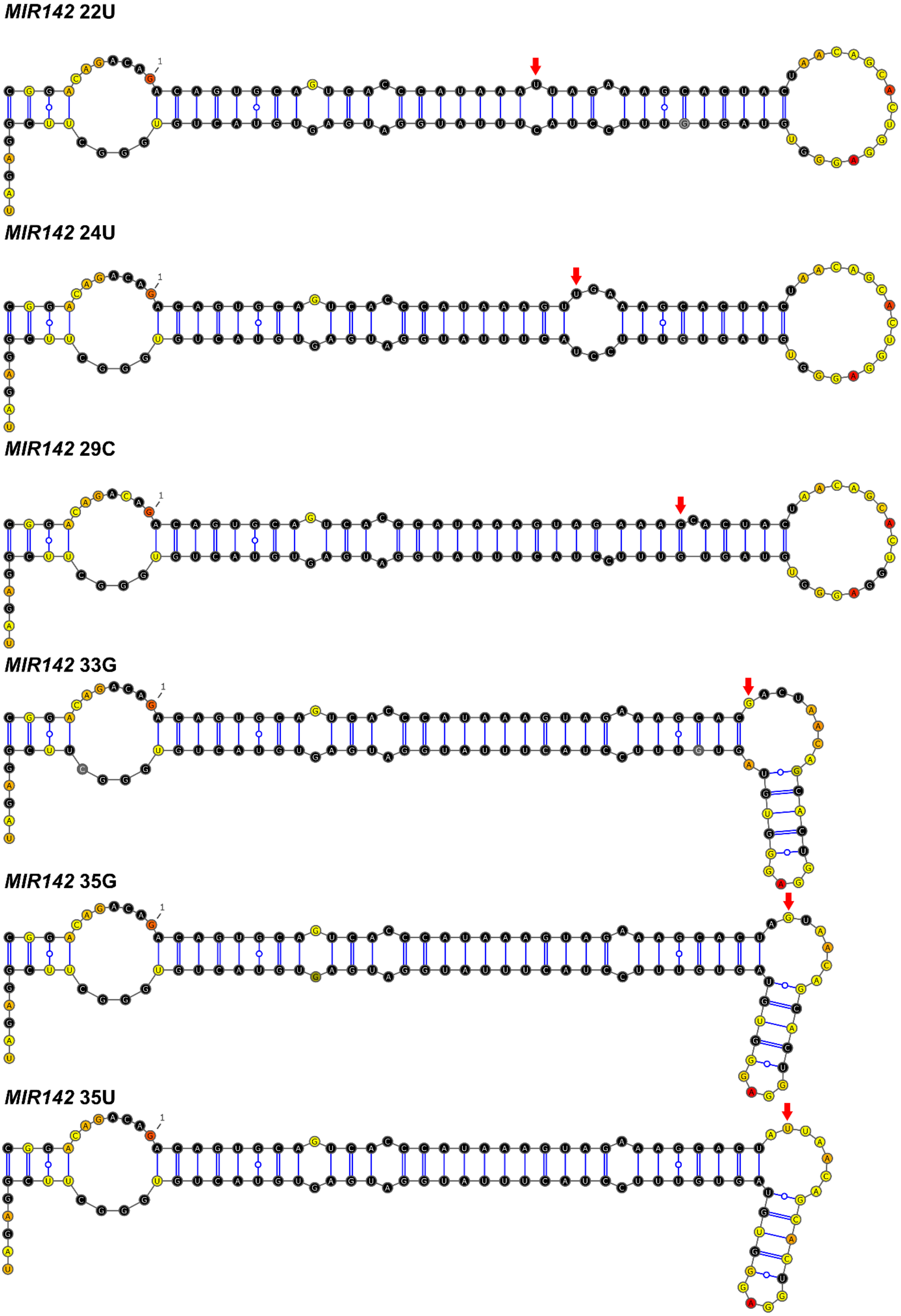

MIR142 22U
1
CGGACAGACAGACAGUGCAGUCACCCAUAAAUUAGAAAGCACUACUAACAGCACUGGAGGGUGUAGUGUUUCCUACUUUAUGGAUGAGUGUACUGUGGGCUUCGGAGAU
MIR142 24U
1
CGGACAGACAGACAGUGCAGUCACCCAUAAAGUUGAAAGCACUACUAACAGCACUGGAGGGUGUAGUGUUUCCUACUUUAUGGAUGAGUGUACUGUGGGCUUCGGAGAU
MIR142 29C
1
CGGACAGACAGACAGUGCAGUCACCCAUAAAGUAGAAACCACUACUAACAGCACUGGAGGGUGUAGUGUUUCCUACUUUAUGGAUGAGUGUACUGUGGGCUUCGGAGAU
MIR142 33G
1
CGGACAGACAGACAGUGCAGUCACCCAUAAAGUAGAAAGCACGACUAACAGCACUGGAGGGUGUAGUGUUUCCUACUUUAUGGAUGAGUGUACUGUGGGCUUCGGAGAU
MIR142 35G
1
CGGACAGACAGACAGUGCAGUCACCCAUAAAGUAGAAAGCACUAGUAACAGCACUGGAGGGUGUAGUGUUUCCUACUUUAUGGAUGAGUGUACUGUGGGCUUCGGAGAU
MIR142 35U
1
CGGACAGACAGACAGUGCAGUCACCCAUAAAGUAGAAAGCACUAUUAACAGCACUGGAGGGUGUAGUGUUUCCUACUUUAUGGAUGAGUGUACUGUGGGCUUCGGAGAU

***MIR142* 41C**

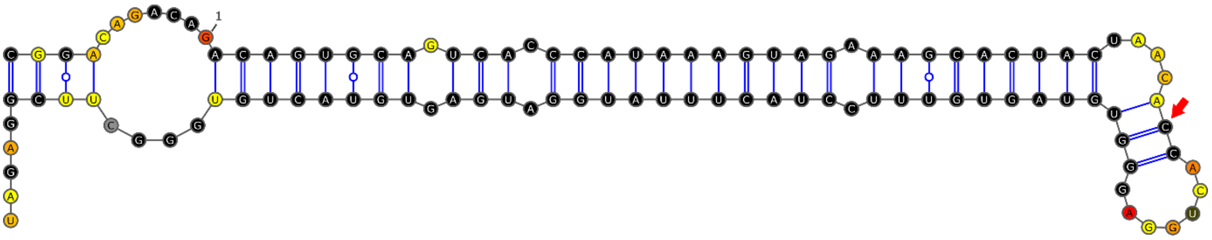


***MIR142* 50A**

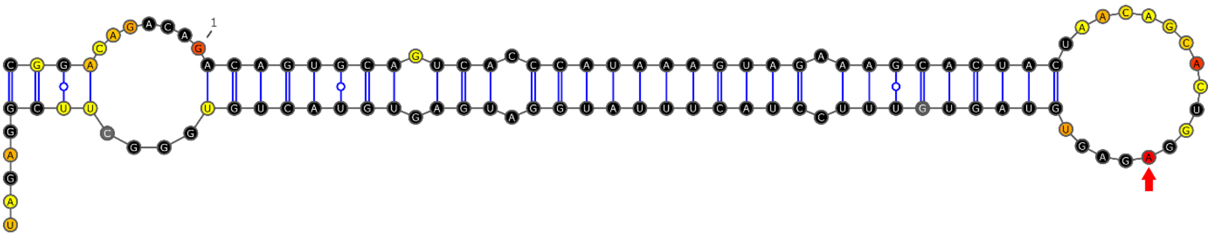


***MIR142* 55G**

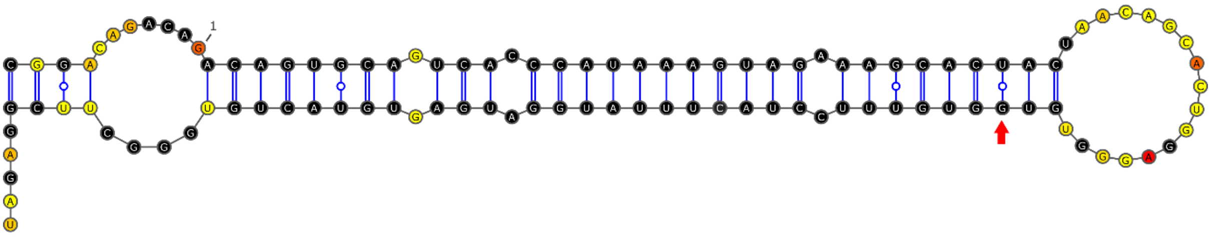


***MIR142* 56A**

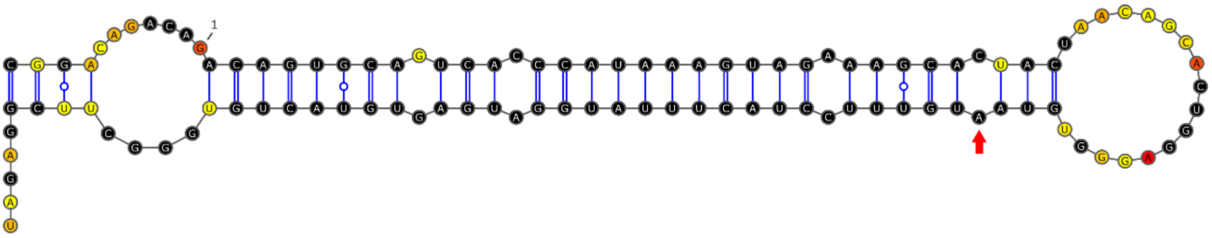


***MIR142* 56U**

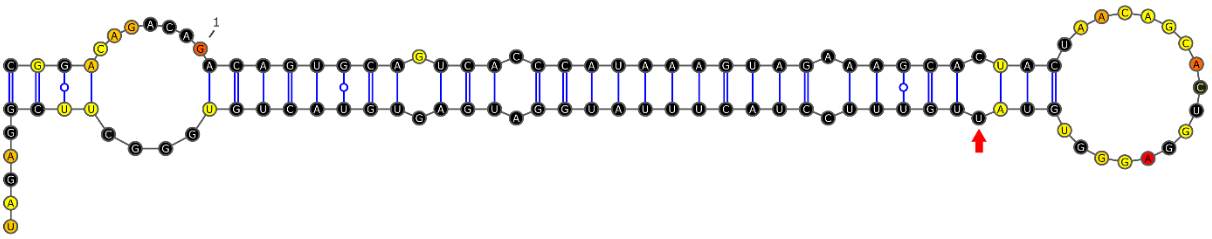


***MIR142* 57C**

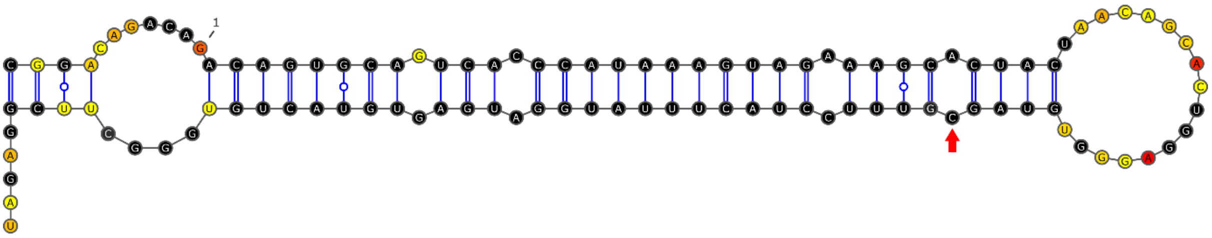

***MIR142* 58A**

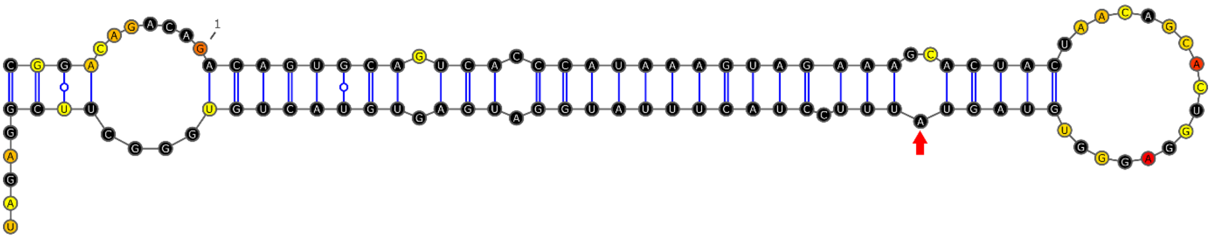


***MIR142* 58C**

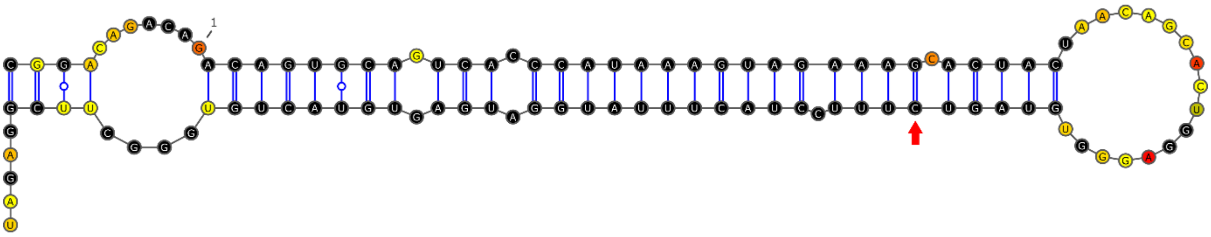


***MIR142* 59C**

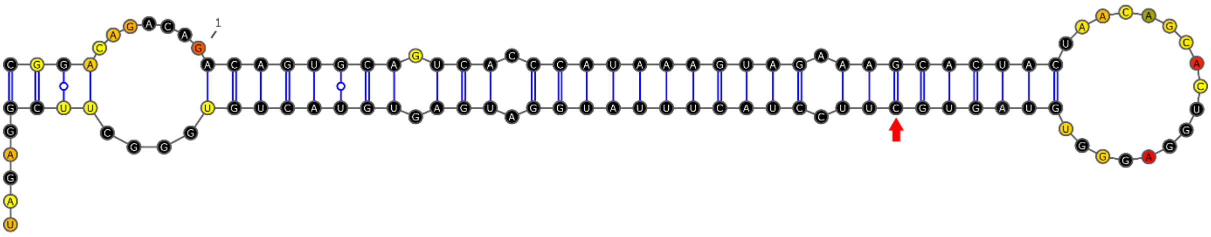


***MIR142* 60A**

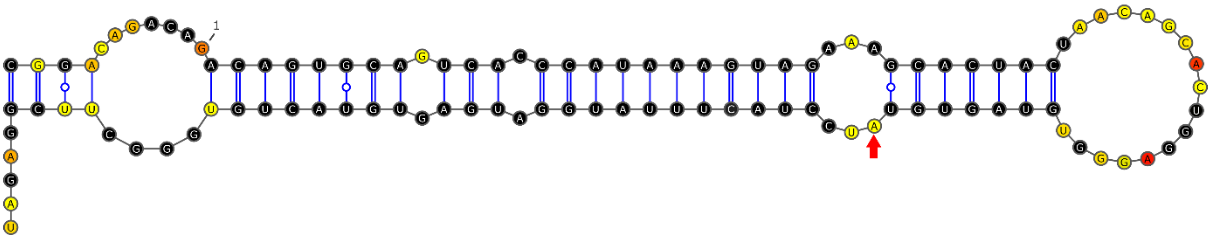


***MIR142* 60C**

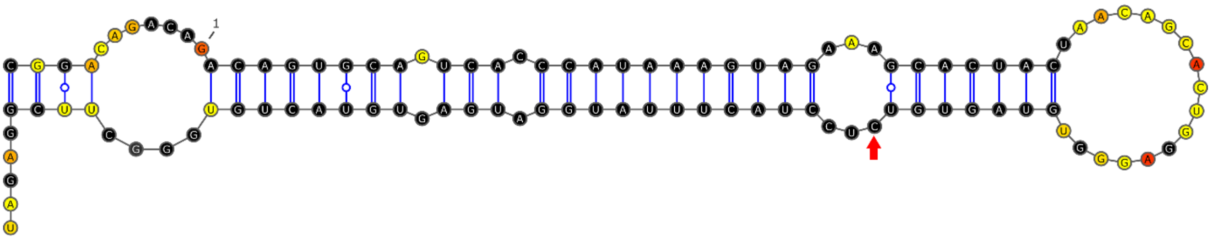


***MIR142* 59-60CA**

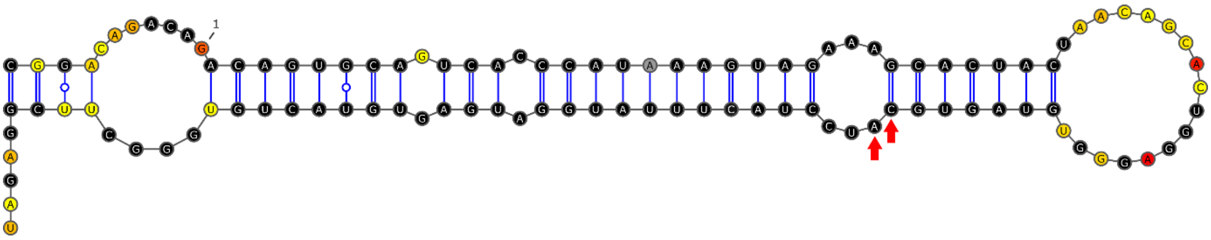

***MIR142* 64A**

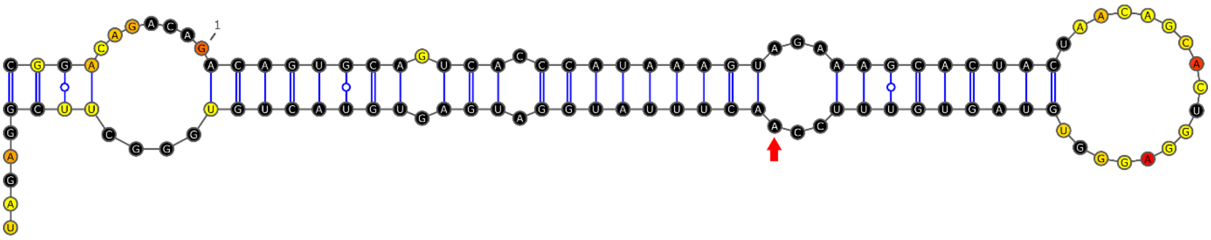


***MIR142* 64G**

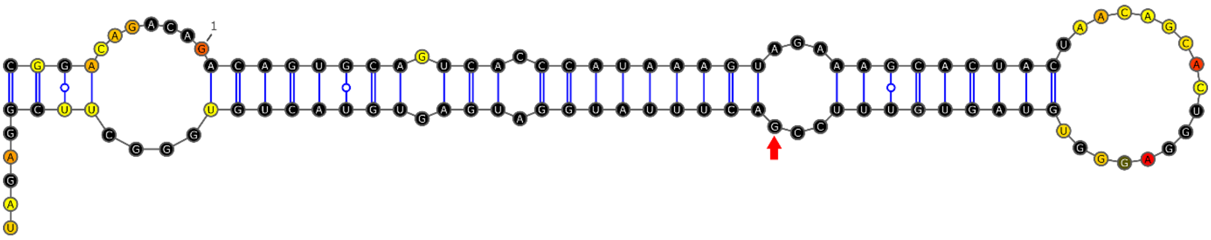


***MIR142* 67C**

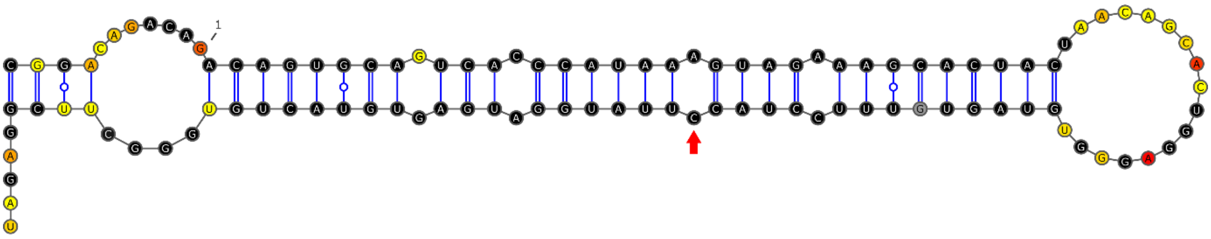


***MIR142* 68A**

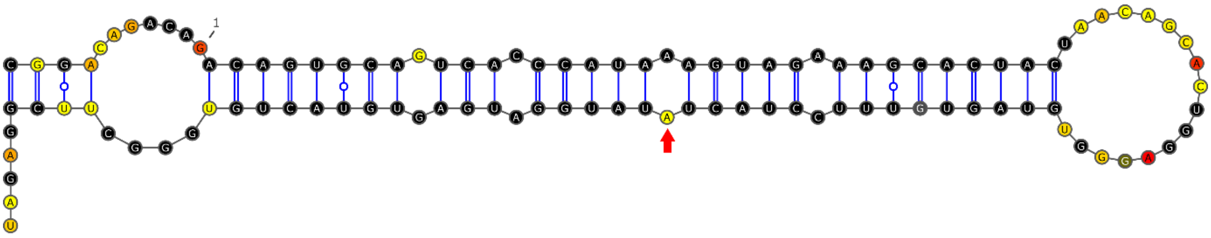


***MIR142* 69C**

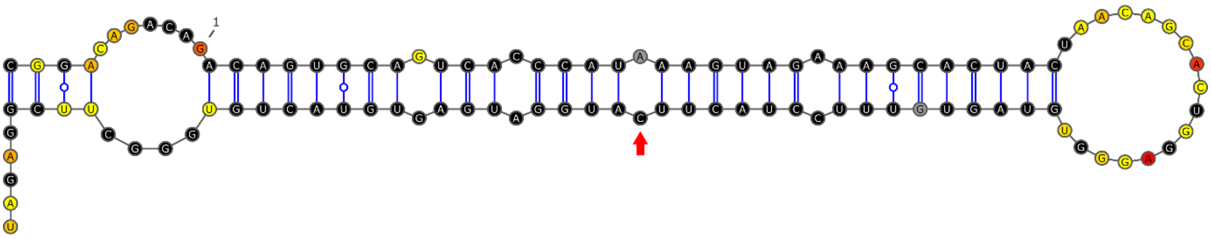


***MIR142* 72U**

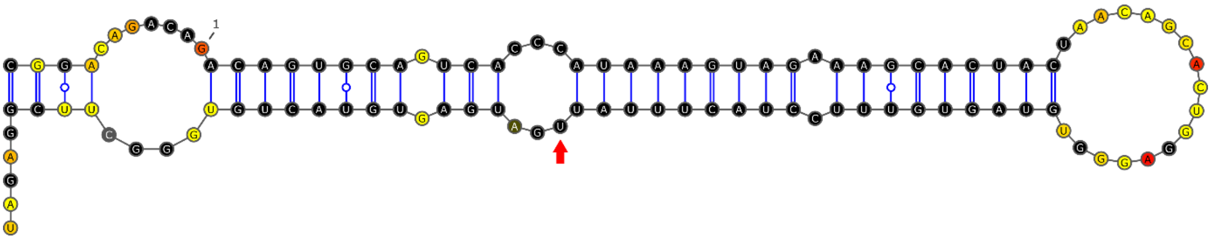

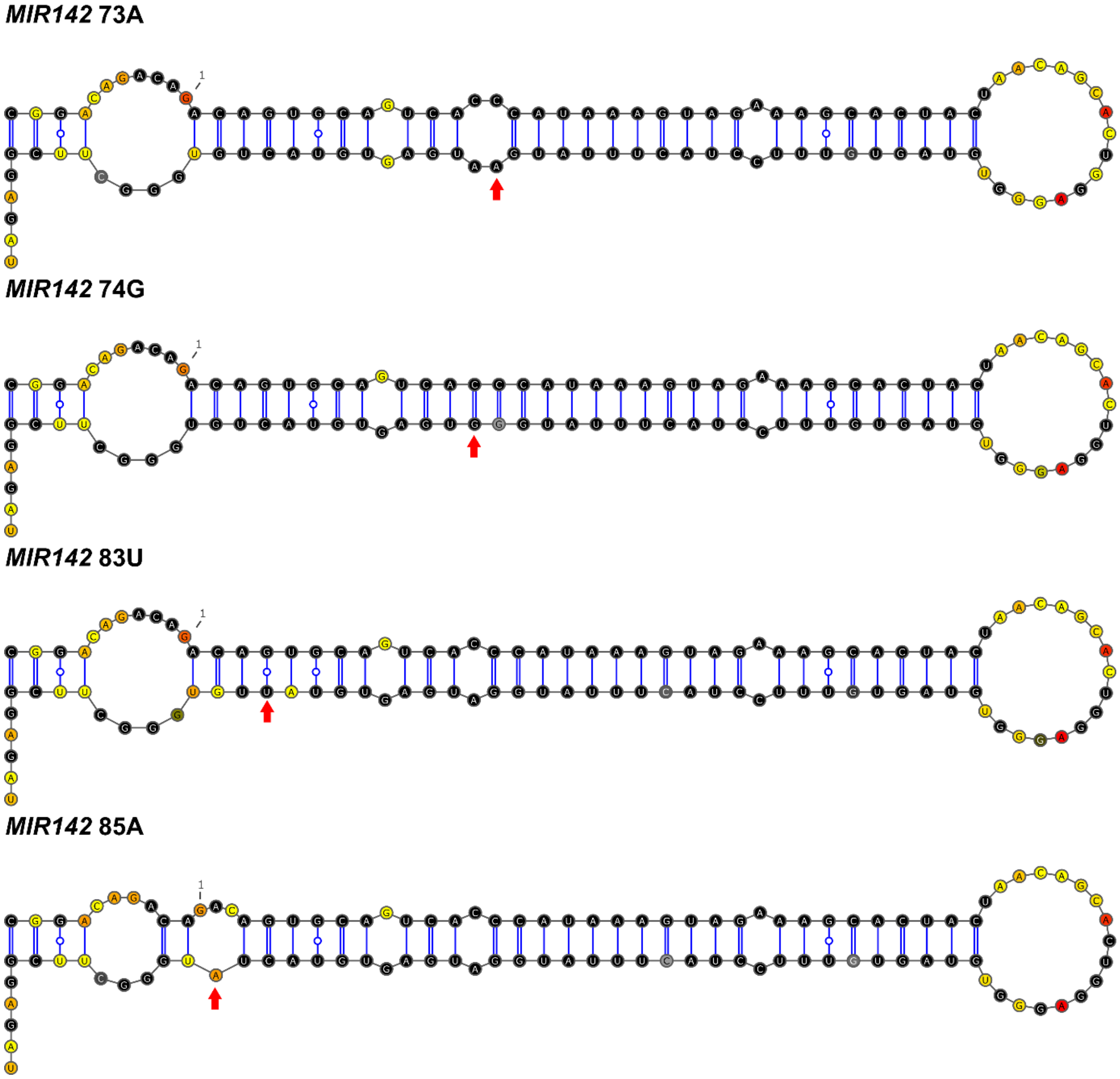


**Supplementary Figure S5. SHAPE-MaP–derived secondary structures of WT and variants of pre-miR-142 precursors.** Panels show secondary structures of the pre-miR-142 WT (two replicates) and 32 variants, predicted based on SHAPE-MaP reactivity profiles. Nucleotides are colored according to normalized SHAPE reactivity values: grey indicates no data, black represents no/very low reactivity (0–0.4), yellow corresponds to moderate reactivity (0.4–0.85), red denotes high reactivity (>0.85). This color gradient reflects nucleotide flexibility, with increasing reactivity corresponding to a greater likelihood of being single-stranded. Differences in signal intensities reflect changes in local RNA flexibility induced by single-nucleotide substitutions (red arrows).

Suppl. Fig. S6

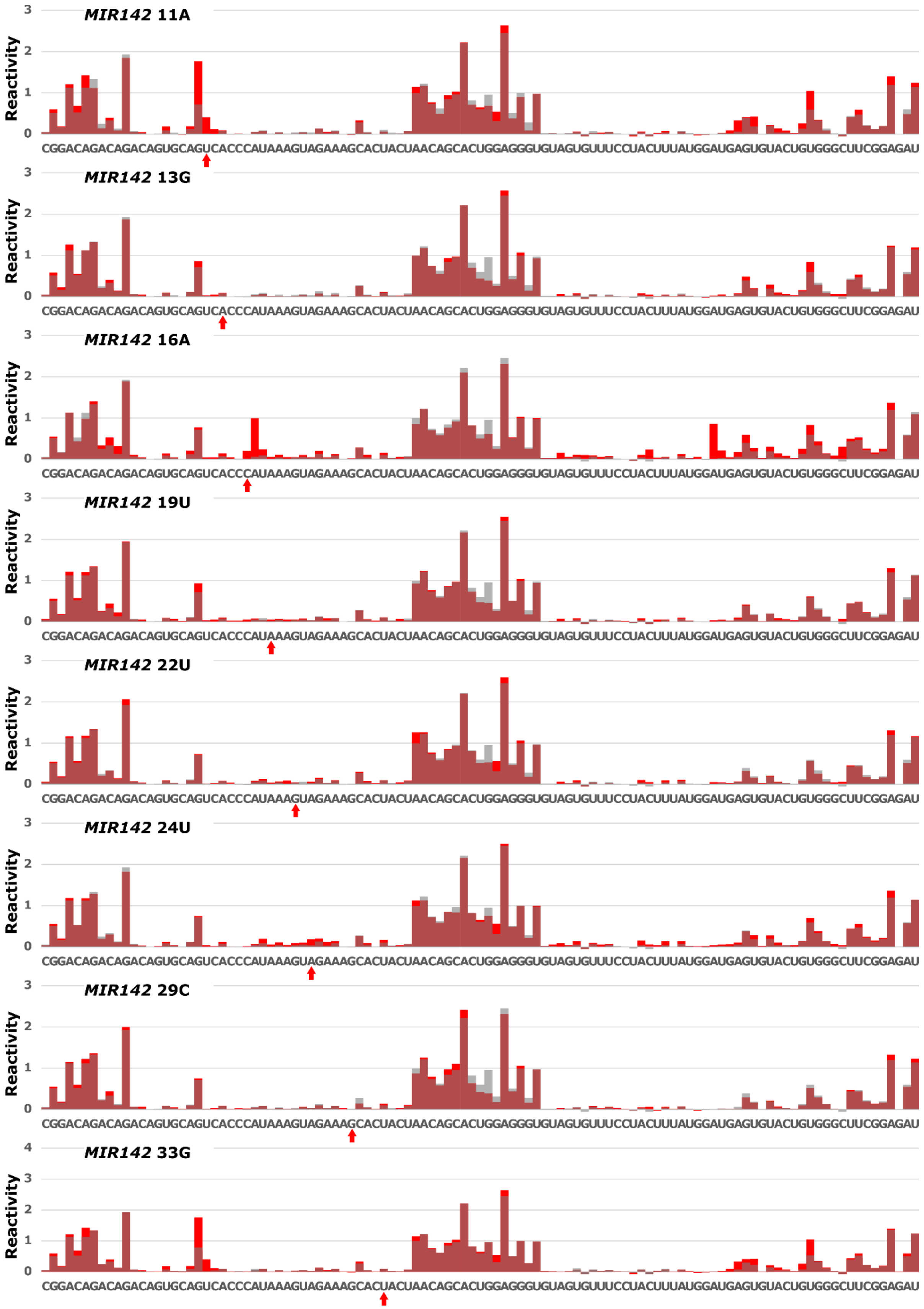

MIR142 11A
Reactivity
3
2
1
0
CGGACAGACAGACAGUGCAGUCACCCAUAAAGUAGAAAGCACUACUAACAGCACUGGAGGGUGUAGUGUUUCCUACUUUAUGGAUGAGUGUACUGUGGGCUUCGGAGAU
MIR142 13G
Reactivity
3
2
1
0
CGGACAGACAGACAGUGCAGUCACCCAUAAAGUAGAAAGCACUACUAACAGCACUGGAGGGUGUAGUGUUUCCUACUUUAUGGAUGAGUGUACUGUGGGCUUCGGAGAU
MIR142 16A
Reactivity
3
2
1
0
CGGACAGACAGACAGUGCAGUCACCCAUAAAGUAGAAAGCACUACUAACAGCACUGGAGGGUGUAGUGUUUCCUACUUUAUGGAUGAGUGUACUGUGGGCUUCGGAGAU
MIR142 19U
Reactivity
3
2
1
0
CGGACAGACAGACAGUGCAGUCACCCAUAAAGUAGAAAGCACUACUAACAGCACUGGAGGGUGUAGUGUUUCCUACUUUAUGGAUGAGUGUACUGUGGGCUUCGGAGAU
MIR142 22U
Reactivity
3
2
1
0
CGGACAGACAGACAGUGCAGUCACCCAUAAAGUAGAAAGCACUACUAACAGCACUGGAGGGUGUAGUGUUUCCUACUUUAUGGAUGAGUGUACUGUGGGCUUCGGAGAU
MIR142 24U
Reactivity
3
2
1
0
CGGACAGACAGACAGUGCAGUCACCCAUAAAGUAGAAAGCACUACUAACAGCACUGGAGGGUGUAGUGUUUCCUACUUUAUGGAUGAGUGUACUGUGGGCUUCGGAGAU
MIR142 29C
Reactivity
3
2
1
0
CGGACAGACAGACAGUGCAGUCACCCAUAAAGUAGAAAGCACUACUAACAGCACUGGAGGGUGUAGUGUUUCCUACUUUAUGGAUGAGUGUACUGUGGGCUUCGGAGAU
MIR142 33G
Reactivity
4
3
2
1
0
CGGACAGACAGACAGUGCAGUCACCCAUAAAGUAGAAAGCACUACUAACAGCACUGGAGGGUGUAGUGUUUCCUACUUUAUGGAUGAGUGUACUGUGGGCUUCGGAGAU

Suppl. Fig. S6

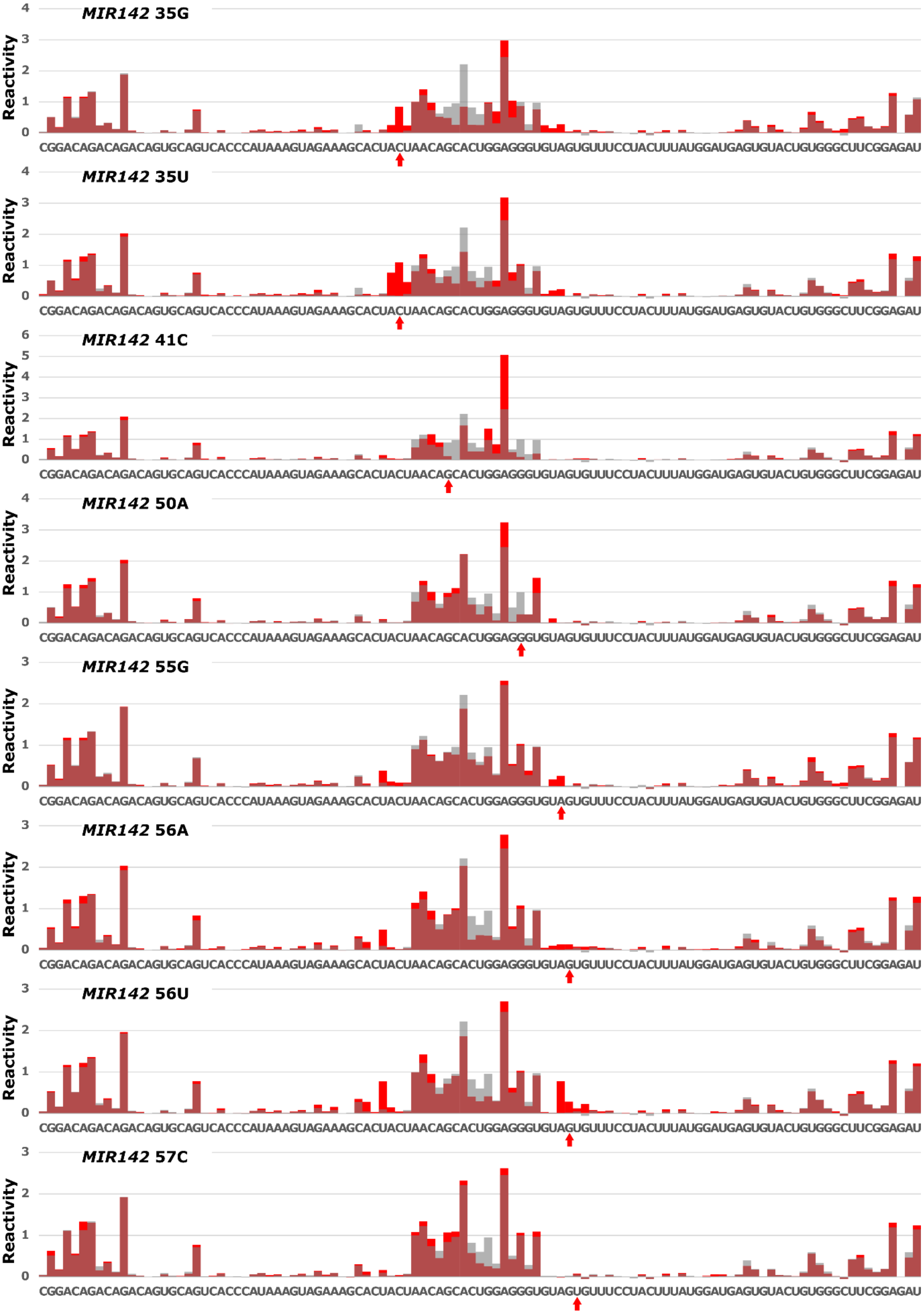

*MIR142* 35G
Reactivity
4
3
2
1
0
CGGACAGACAGACAGUGCAGUCACCCAUAAAGUAGAAAGCACUACUAACAGCACUGGAGGGUGUAGUGUUUCCUACUUUAUGGAUGAGUGUACUGUGGGCUUCGGAGAU
*MIR142* 35U
Reactivity
4
3
2
1
0
CGGACAGACAGACAGUGCAGUCACCCAUAAAGUAGAAAGCACUACUAACAGCACUGGAGGGUGUAGUGUUUCCUACUUUAUGGAUGAGUGUACUGUGGGCUUCGGAGAU
*MIR142* 41C
Reactivity
6
5
4
3
2
1
0
CGGACAGACAGACAGUGCAGUCACCCAUAAAGUAGAAAGCACUACUAACAGCACUGGAGGGUGUAGUGUUUCCUACUUUAUGGAUGAGUGUACUGUGGGCUUCGGAGAU
*MIR142* 50A
Reactivity
4
3
2
1
0
CGGACAGACAGACAGUGCAGUCACCCAUAAAGUAGAAAGCACUACUAACAGCACUGGAGGGUGUAGUGUUUCCUACUUUAUGGAUGAGUGUACUGUGGGCUUCGGAGAU
*MIR142* 55G
Reactivity
3
2
1
0
CGGACAGACAGACAGUGCAGUCACCCAUAAAGUAGAAAGCACUACUAACAGCACUGGAGGGUGUAGUGUUUCCUACUUUAUGGAUGAGUGUACUGUGGGCUUCGGAGAU
*MIR142* 56A
Reactivity
3
2
1
0
CGGACAGACAGACAGUGCAGUCACCCAUAAAGUAGAAAGCACUACUAACAGCACUGGAGGGUGUAGUGUUUCCUACUUUAUGGAUGAGUGUACUGUGGGCUUCGGAGAU
*MIR142* 56U
Reactivity
3
2
1
0
CGGACAGACAGACAGUGCAGUCACCCAUAAAGUAGAAAGCACUACUAACAGCACUGGAGGGUGUAGUGUUUCCUACUUUAUGGAUGAGUGUACUGUGGGCUUCGGAGAU
*MIR142* 57C
Reactivity
3
2
1
0
CGGACAGACAGACAGUGCAGUCACCCAUAAAGUAGAAAGCACUACUAACAGCACUGGAGGGUGUAGUGUUUCCUACUUUAUGGAUGAGUGUACUGUGGGCUUCGGAGAU

Suppl. Fig. S6

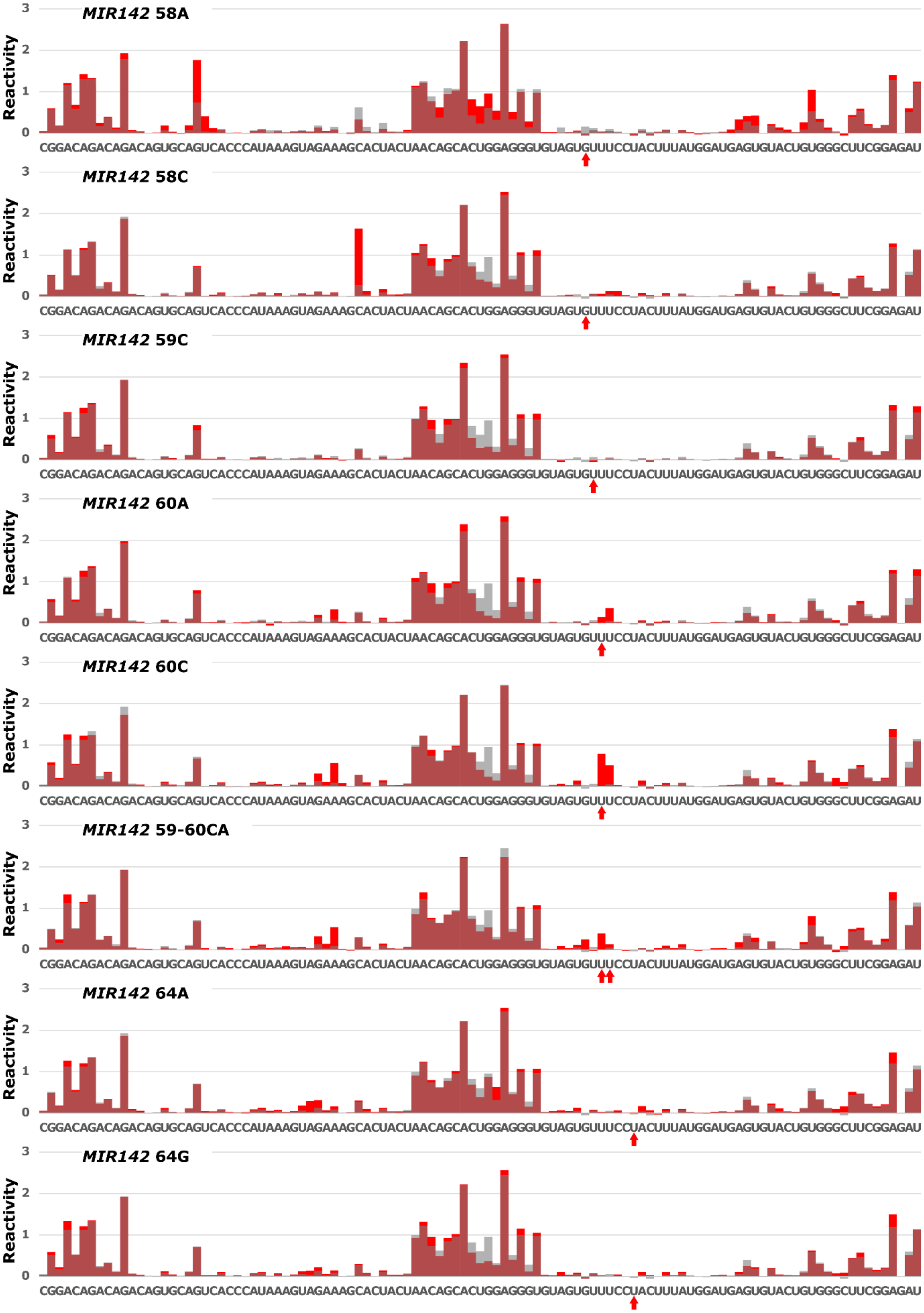

MIR142 58A
Reactivity
3
2
1
0
CGGACAGACAGACAGUGCAGUCACCCAUAAAGUAGAAAGCACUACUAACAGCACUGGAGGGUGUAGUGUUUCCUACUUUAUGGAUGAGUGUACUGUGGGCUUCGGAGAU
MIR142 58C
Reactivity
3
2
1
0
CGGACAGACAGACAGUGCAGUCACCCAUAAAGUAGAAAGCACUACUAACAGCACUGGAGGGUGUAGUGUUUCCUACUUUAUGGAUGAGUGUACUGUGGGCUUCGGAGAU
MIR142 59C
Reactivity
3
2
1
0
CGGACAGACAGACAGUGCAGUCACCCAUAAAGUAGAAAGCACUACUAACAGCACUGGAGGGUGUAGUGUUUCCUACUUUAUGGAUGAGUGUACUGUGGGCUUCGGAGAU
MIR142 60A
Reactivity
3
2
1
0
CGGACAGACAGACAGUGCAGUCACCCAUAAAGUAGAAAGCACUACUAACAGCACUGGAGGGUGUAGUGUUUCCUACUUUAUGGAUGAGUGUACUGUGGGCUUCGGAGAU
MIR142 60C
Reactivity
3
2
1
0
CGGACAGACAGACAGUGCAGUCACCCAUAAAGUAGAAAGCACUACUAACAGCACUGGAGGGUGUAGUGUUUCCUACUUUAUGGAUGAGUGUACUGUGGGCUUCGGAGAU
MIR142 59-60CA
Reactivity
3
2
1
0
CGGACAGACAGACAGUGCAGUCACCCAUAAAGUAGAAAGCACUACUAACAGCACUGGAGGGUGUAGUGUUUCCUACUUUAUGGAUGAGUGUACUGUGGGCUUCGGAGAU
MIR142 64A
Reactivity
3
2
1
0
CGGACAGACAGACAGUGCAGUCACCCAUAAAGUAGAAAGCACUACUAACAGCACUGGAGGGUGUAGUGUUUCCUACUUUAUGGAUGAGUGUACUGUGGGCUUCGGAGAU
MIR142 64G
Reactivity
3
2
1
0
CGGACAGACAGACAGUGCAGUCACCCAUAAAGUAGAAAGCACUACUAACAGCACUGGAGGGUGUAGUGUUUCCUACUUUAUGGAUGAGUGUACUGUGGGCUUCGGAGAU

Suppl. Fig. S6

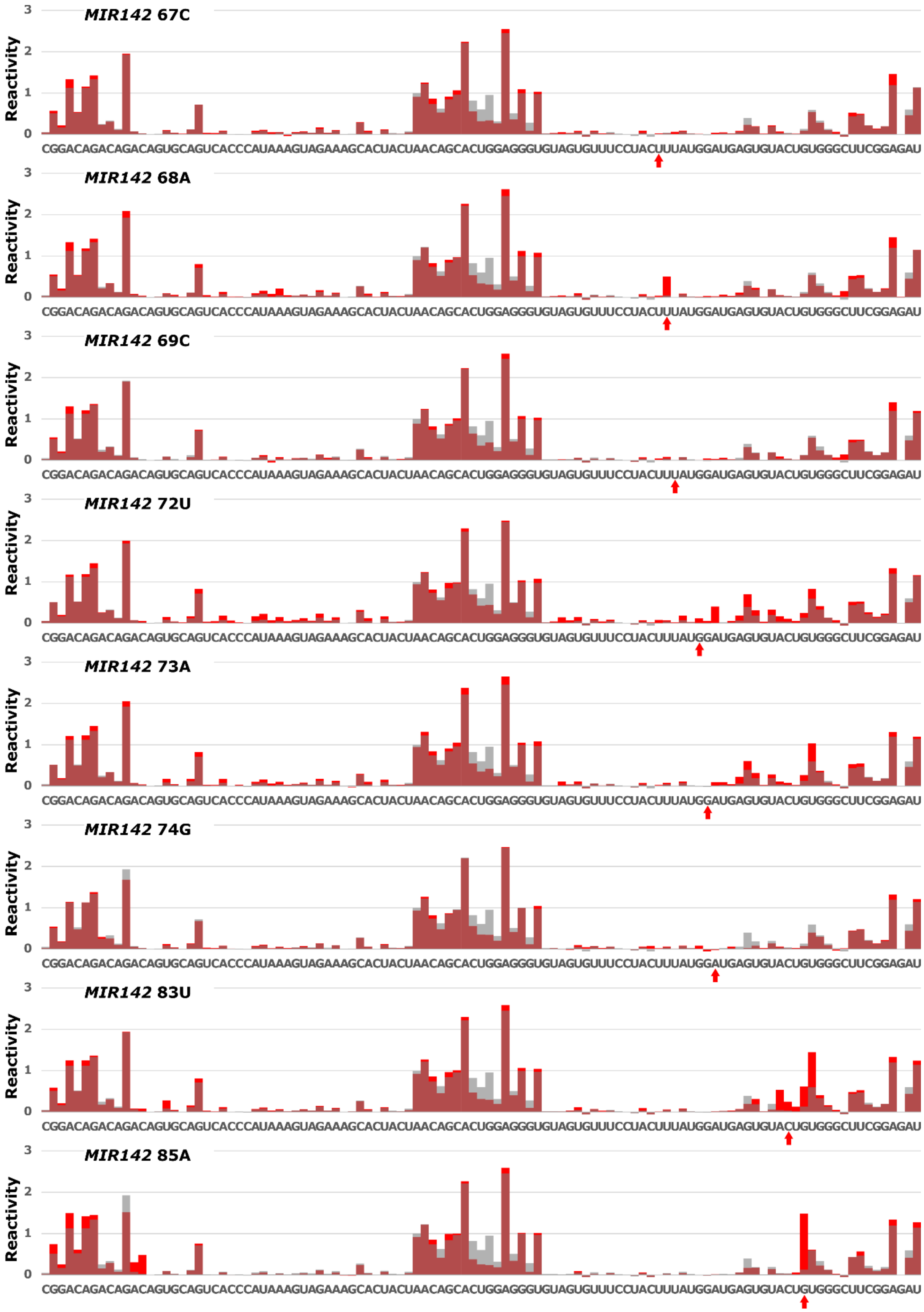


**Supplementary Figure S6. SHAPE-MaP–derived reactivity values for WT and variants of pre-miR-142 precursors.** Bar plots represent nucleotide-wise SHAPE reactivity profiles for each variant (red) and the WT (grey). Differences in signal intensities reflect changes in local RNA flexibility induced by single-nucleotide substitutions (red arrows).

Suppl. Fig. S7

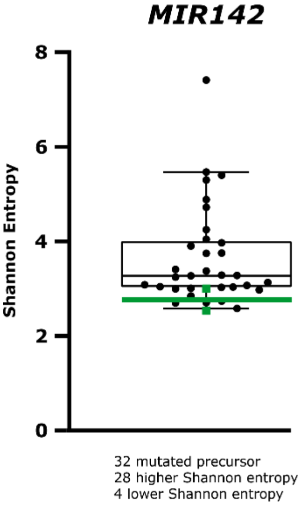


**Supplementary Figure S7. The impact of sequence variants on the Shannon Entropy of miRNA precursors.** Boxplot shows the distribution (median, 25th–75th percentiles, and whiskers extending to 1.5 × interquartile range) of Shannon Entropy values for *MIR142* WT and variant miRNA precursors (n=33). Black dots represent individual variants, and the green line and square indicate the WT precursors.

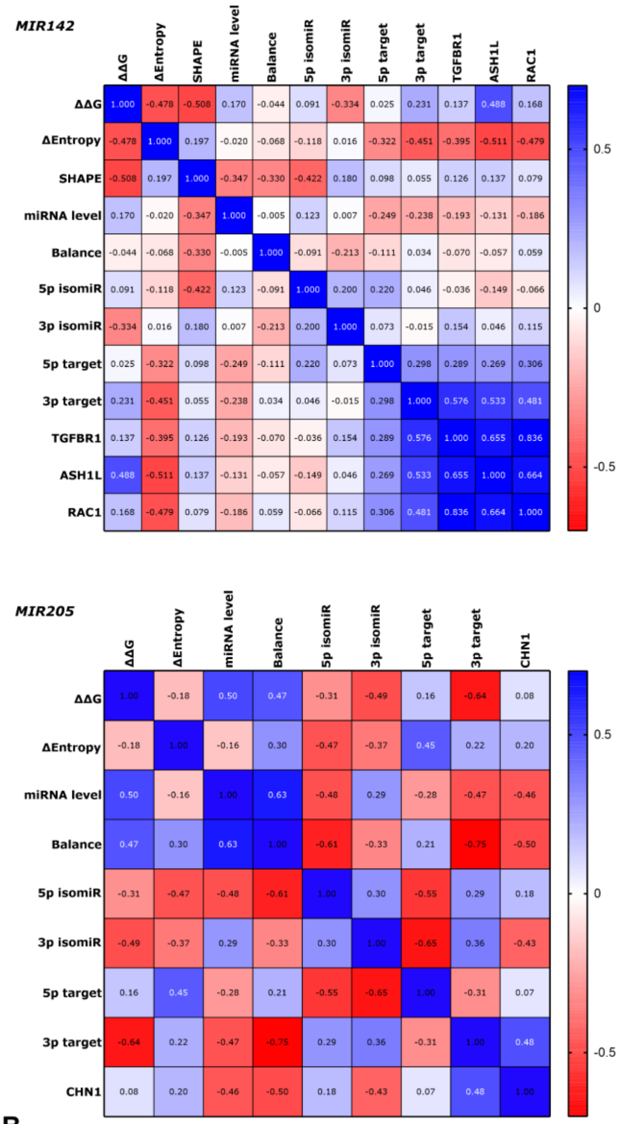

**A**

***MIR142***

| | ΔΔG | ΔEntropy | SHAPE | miRNA level | Balance | 5p isomiR | 3p isomiR | 5p target | 3p target | TGFBR1 | ASH1L | RAC1 |
|---|---|---|---|---|---|---|---|---|---|---|---|---|
| ΔΔG | 1.000 | -0.478 | -0.508 | 0.170 | -0.044 | 0.091 | -0.334 | 0.025 | 0.231 | 0.137 | 0.488 | 0.168 |
| ΔEntropy | -0.478 | 1.000 | 0.197 | -0.020 | -0.068 | -0.118 | 0.016 | -0.322 | -0.451 | -0.395 | -0.511 | -0.479 |
| SHAPE | -0.508 | 0.197 | 1.000 | -0.347 | -0.330 | -0.422 | 0.180 | 0.098 | 0.055 | 0.126 | 0.137 | 0.079 |
| miRNA level | 0.170 | -0.020 | -0.347 | 1.000 | -0.005 | 0.123 | 0.007 | -0.249 | -0.238 | -0.193 | -0.131 | -0.186 |
| Balance | -0.044 | -0.068 | -0.330 | -0.005 | 1.000 | -0.091 | -0.213 | -0.111 | 0.034 | -0.070 | -0.057 | 0.059 |
| 5p isomiR | 0.091 | -0.118 | -0.422 | 0.123 | -0.091 | 1.000 | 0.200 | 0.220 | 0.046 | -0.036 | -0.149 | -0.066 |
| 3p isomiR | -0.334 | 0.016 | 0.180 | 0.007 | -0.213 | 0.200 | 1.000 | 0.073 | -0.015 | 0.154 | 0.046 | 0.115 |
| 5p target | 0.025 | -0.322 | 0.098 | -0.249 | -0.111 | 0.220 | 0.073 | 1.000 | 0.298 | 0.289 | 0.269 | 0.306 |
| 3p target | 0.231 | -0.451 | 0.055 | -0.238 | 0.034 | 0.046 | -0.015 | 0.298 | 1.000 | 0.576 | 0.533 | 0.481 |
| TGFBR1 | 0.137 | -0.395 | 0.126 | -0.193 | -0.070 | -0.036 | 0.154 | 0.289 | 0.576 | 1.000 | 0.655 | 0.836 |
| ASH1L | 0.488 | -0.511 | 0.137 | -0.131 | -0.057 | -0.149 | 0.046 | 0.269 | 0.533 | 0.655 | 1.000 | 0.664 |
| RAC1 | 0.168 | -0.479 | 0.079 | -0.186 | 0.059 | -0.066 | 0.115 | 0.306 | 0.481 | 0.836 | 0.664 | 1.000 |



***MIR205***

| | ΔΔG | ΔEntropy | miRNA level | Balance | 5p isomiR | 3p isomiR | 5p target | 3p target | CHN1 |
|---|---|---|---|---|---|---|---|---|---|
| ΔΔG | 1.00 | -0.18 | 0.50 | 0.47 | -0.31 | -0.49 | 0.16 | -0.64 | 0.08 |
| ΔEntropy | -0.18 | 1.00 | -0.16 | 0.30 | -0.47 | -0.37 | 0.45 | 0.22 | 0.20 |
| miRNA level | 0.50 | -0.16 | 1.00 | 0.63 | -0.48 | 0.29 | -0.28 | -0.47 | -0.46 |
| Balance | 0.47 | 0.30 | 0.63 | 1.00 | -0.61 | -0.33 | 0.21 | -0.75 | -0.50 |
| 5p isomiR | -0.31 | -0.47 | -0.48 | -0.61 | 1.00 | 0.30 | -0.55 | 0.29 | 0.18 |
| 3p isomiR | -0.49 | -0.37 | 0.29 | -0.33 | 0.30 | 1.00 | -0.65 | 0.36 | -0.43 |
| 5p target | 0.16 | 0.45 | -0.28 | 0.21 | -0.55 | -0.65 | 1.00 | -0.31 | 0.07 |
| 3p target | -0.64 | 0.22 | -0.47 | -0.75 | 0.29 | 0.36 | -0.31 | 1.00 | 0.48 |
| CHN1 | 0.08 | 0.20 | -0.46 | -0.50 | 0.18 | -0.43 | 0.07 | 0.48 | 1.00 |



**B**

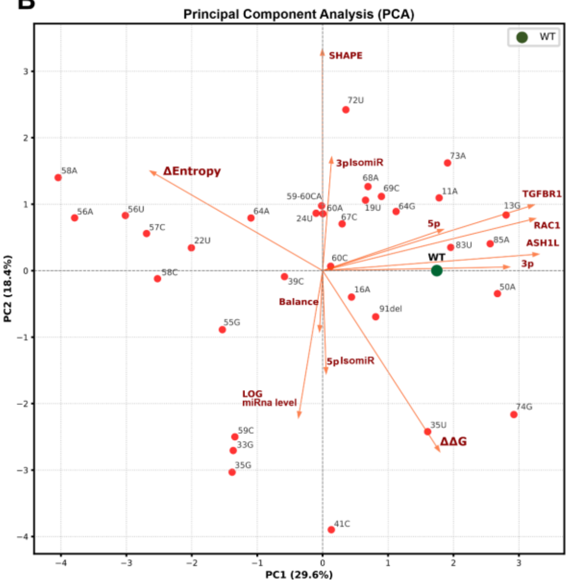



**Supplementary Figure S8. Multivariate analysis and properties correlations for *MIR142* and *MIR205* variants. A)** Pairwise correlation matrices of the analyzed structural, thermodynamic, and functional properties for *MIR142* (top) and *MIR205* (bottom) variants. **B)** Principal Component Analysis (PCA) of the *MIR142* WT and its variants. The scatter plot displays the distribution of individual miRNA variants across the first two principal components (PC1 and PC2), which collectively explain 48% of the total variance. Orange arrows represent the loading vectors of the analyzed variables. The direction and magnitude of the vectors indicate the mutual correlations between properties and their contribution to the spatial clustering of the mutants.
