## Supplementary Tables for "Genetic variants affect various properties and functions of miRNA genes"

### Supplementary Table S1 Oligonucleotides for miRNA construct

#### Primers for miRNA sequence variants

| Variant_Name | Genomic Variant (HGVS) | Forward primer sequence | Reverse primer sequence |
|---|---|---|---|
| **miR-142 11A** | MIR142:n.11T>A | TAACTACAGCGGCCGCATCTCCGAAGCCCACAGTAC | TCCACTACGGAATTCCGGACAGACAGACAGTGCAGACACCC |
| **miR-142 13G** | MIR142:n.13A>G | TAACTACAGCGGCCGCATCTCCGAAGCCCACAGTAC | TCCACTACGGAATTCCGGACAGACAGACAGTGCAGTCGCCCAT |
| **miR-142 16A** | MIR142:n.16C>A | TAACTACAGCGGCCGCATCTCCGAAGCCCACAGTAC | TCCACTACGGAATTCCGGACAGACAGACAGTGCAGTCACCAATAAAG |
| **miR-142 19U** | MIR142:n.19A>T | TAACTACAGCGGCCGCATCTCCGAAGCCCACAGTAC | TCCACTACGGAATTCCGGACAGACAGACAGTGCAGTCACCCATTAAGTAG |
| **miR-142 22U** | MIR142:n.22A>T | TAACTACAGCGGCCGCATCTCCGAAGCCCACAGTAC | TCCACTACGGAATTCCGGACAGACAGACAGTGCAGTCACCCATAAATTAGAAAG |
| **miR-142 24U** | MIR142:n.24A>T | TAACTACAGCGGCCGCATCTCCGAAGCCCACAGTAC | TCCACTACGGAATTCCGGACAGACAGACAGTGCAGTCACCCATAAAGTTGAAAGC |
| **miR-142 29C** | MIR142:n.29G>C | TAACTACAGCGGCCGCATCTCCGAAGCCCACAGTAC | TCCACTACGGAATTCCGGACAGACAGACAGTGCAGTCACCCATAAAGTAGAAACCACT |
| **miR-142 33G** | MIR142:n.33T>G | TAACTACAGCGGCCGCATCTCCGAAGCCCACAGTAC | TCCACTACGGAATTCCGGACAGACAGACAGTGCAGTCACCCATAAAGTAGAAAGCACGACTAAC |
| **miR-142 35G** | MIR142:n.35C>G | TAACTACAGCGGCCGCATCTCCGAAGCCCACAGTAC | TCCACTACGGAATTCCGGACAGACAGACAGTGCAGTCACCCATAAAGTAGAAAGCACTAGTAACAG |
| **miR-142 35U** | MIR142:n.35C>T | TAACTACAGCGGCCGCATCTCCGAAGCCCACAGTAC | TCCACTACGGAATTCCGGACAGACAGACAGTGCAGTCACCCATAAAGTAGAAAGCACTATTAACAG |
| **miR-142 41C** | MIR142:n.41G>C | TAACTACAGCGGCCGCATCTCCGAAGCCCACAGTAC | TCCACTACGGAATTCCGGACAGACAGACAGTGCAGTCACCCATAAAGTAGAAAGCACTACTAACACCACT |
| **miR-142 50A** | MIR142:n.50G>A | TAACTACAGCGGCCGCATCTCCGAAGCCCACAGTACACTCATCCATAAAGTAGGAAACACTACACTCTC | TCCACTACGGAATTCCGGACAGACAGACAGTGCAG |
| **miR-142 55G** | MIR142:n.55A>G | TAACTACAGCGGCCGCATCTCCGAAGCCCACAGTACACTCATCCATAAAGTAGGAAACACCACAC | TCCACTACGGAATTCCGGACAGACAGACAGTGCAG |
| **miR-142 56A** | MIR142:n.56G>A | TAACTACAGCGGCCGCATCTCCGAAGCCCACAGTACACTCATCCATAAAGTAGGAAACATTACAC | TCCACTACGGAATTCCGGACAGACAGACAGTGCAG |
| **miR-142 56U** | MIR142:n.56G>T | TAACTACAGCGGCCGCATCTCCGAAGCCCACAGTACACTCATCCATAAAGTAGGAAACAATACAC | TCCACTACGGAATTCCGGACAGACAGACAGTGCAG |
| **miR-142 57C** | MIR142:n.57T>C | TAACTACAGCGGCCGCATCTCCGAAGCCCACAGTACACTCATCCATAAAGTAGGAAACGCTAC | TCCACTACGGAATTCCGGACAGACAGACAGTGCAG |
| **miR-142 58A** | MIR142:n.58G>A | TAACTACAGCGGCCGCATCTCCGAAGCCCACAGTACACTCATCCATAAAGTAGGAAATACTAC | TCCACTACGGAATTCCGGACAGACAGACAGTGCAG |
| **miR-142 58C** | MIR142:n.58G>C | TAACTACAGCGGCCGCATCTCCGAAGCCCACAGTACACTCATCCATAAAGTAGGAAAGACTAC | TCCACTACGGAATTCCGGACAGACAGACAGTGCAG |
| **miR-142 59-60** | MIR142:n.59_60delinsCA | TAACTACAGCGGCCGCATCTCCGAAGCCCACAGTACACTCATCCATAAAGTAGGATGCACTA | TCCACTACGGAATTCCGGACAGACAGACAGTGCAG |
| **miR-142 59C** | MIR142:n.59T>G | TAACTACAGCGGCCGCATCTCCGAAGCCCACAGTACACTCATCCATAAAGTAGGAAGCACTA | TCCACTACGGAATTCCGGACAGACAGACAGTGCAG |
| **miR-142 60A** | MIR142:n.60T>A | TAACTACAGCGGCCGCATCTCCGAAGCCCACAGTACACTCATCCATAAAGTAGGATACACT | TCCACTACGGAATTCCGGACAGACAGACAGTGCAG |
| **miR-142 60C** | MIR142:n.60T>C | TAACTACAGCGGCCGCATCTCCGAAGCCCACAGTACACTCATCCATAAAGTAGGAGACACTA | TCCACTACGGAATTCCGGACAGACAGACAGTGCAG |
| **miR-142 64A** | MIR142:n.64T>A | TAACTACAGCGGCCGCATCTCCGAAGCCCACAGTACACTCATCCATAAAGTTGGAAA | TCCACTACGGAATTCCGGACAGACAGACAGTGCAG |
| **miR-142 64G** | MIR142:n.64T>G | TAACTACAGCGGCCGCATCTCCGAAGCCCACAGTACACTCATCCATAAAGTCGGAAA | TCCACTACGGAATTCCGGACAGACAGACAGTGCAG |
| **miR-142 67C** | MIR142:n.67T>C | TAACTACAGCGGCCGCATCTCCGAAGCCCACAGTACACTCATCCATAAGGTAGG | TCCACTACGGAATTCCGGACAGACAGACAGTGCAG |
| **miR-142 68A** | MIR142:n.68T>A | TAACTACAGCGGCCGCATCTCCGAAGCCCACAGTACACTCATCCATATAGTAG | TCCACTACGGAATTCCGGACAGACAGACAGTGCAG |
| **miR-142 69C** | MIR142:n.69T>C | TAACTACAGCGGCCGCATCTCCGAAGCCCACAGTACACTCATCCATGAAGTA | TCCACTACGGAATTCCGGACAGACAGACAGTGCAG |
| **miR-142 72U** | MIR142:n.72G>T | TAACTACAGCGGCCGCATCTCCGAAGCCCACAGTACACTCATCAATAAA | TCCACTACGGAATTCCGGACAGACAGACAGTGCAG |
| **miR-142 73A** | MIR142:n.73G>A | TAACTACAGCGGCCGCATCTCCGAAGCCCACAGTACACTCATTCATAA | TCCACTACGGAATTCCGGACAGACAGACAGTGCAG |
| **miR-142 74G** | MIR142:n.74A>G | TAACTACAGCGGCCGCATCTCCGAAGCCCACAGTACACTCACCCATA | TCCACTACGGAATTCCGGACAGACAGACAGTGCAG |
| **miR-142 83U** | MIR142:n.83C>T | TAACTACAGCGGCCGCATCTCCGAAGCCCACAATACACTC | TCCACTACGGAATTCCGGACAGACAGACAGTGCAG |
| **miR-142 85A** | MIR142:n.85G>A | TAACTACAGCGGCCGCATCTCCGAAGCCCATAGTACACTC | TCCACTACGGAATTCCGGACAGACAGACAGTGCAG |
| **miR-142 WT** | | TAACTACAGCGGCCGCATCTCCGAAGCCCACAGTAC | TCCACTACGGAATTCCGGACAGACAGACAGTGCAG |
| **miR-205 18U** | MIR205:n.18C>T | TCCACTACGGAATTCTCAGACAATTCATGTGCTTC | TAACTACAGCGGCCGCCATGGTTGTCAGCTCCATGC |
| **miR-205 35U** | MIR205:n.35C>T | TCCACTACGGAATTCTCAGACAATCCATGTGCTTCTCTTGTTCTTC | TAACTACAGCGGCCGCCATGGTTGTCAGCTCCATGC |
| **miR-205 53U** | MIR205:n.53C>T | TCCACTACGGAATTCTCAGACAATCCATGTGCTTCTCTTGTCCTTCATTCCACCGGAGTTTGTCTC | TAACTACAGCGGCCGCCATGGTTGTCAGCTCCATGC |
| **miR-205 71U** | MIR205:n.71G>T | TCCACTACGGAATTCTCAGACAATCCATGTGCTTC | TAACTACAGCGGCCGCCATGGTTGTCAGCTCCATGCCTCCTGAACTTCACTCCACTGAAATATGGTT |
| **miR-205 76U** | MIR205:n.76C>T | TCCACTACGGAATTCTCAGACAATCCATGTGCTTC | TAACTACAGCGGCCGCCATGGTTGTCAGCTCCATGCCTCCTGAACTTCACTCCACTAAAATCTG |
| **miR-205 85A** | MIR205:n.85C>A | TCCACTACGGAATTCTCAGACAATCCATGTGCTTC | TAACTACAGCGGCCGCCATGGTTGTCAGCTCCATGCCTCCTGAACTTTACTCC |
| **miR-205 94A** | MIR205:n.94G>A | TCCACTACGGAATTCTCAGACAATCCATGTGCTTC | TAACTACAGCGGCCGCCATGGTTGTCAGCTCCATGCCTTCTGAAC |
| **miR-205 WT** | | TCCACTACGGAATTCTCAGACAATCCATGTGCTTC | TAACTACAGCGGCCGCCATGGTTGTCAGCTCCATGC |

#### Oligonucleotides forming miSafe sequence 5'-3'

| | |
|---|---|
| **miSafe_1_5'** | AATTGCTAAAGAAGGTATATTGCTGTTGACAGTGAGCGCAGCGAACGACTTACGCGTTTACTGTAAAGCCACAGATGGG |
| **miSafe_1_3'** | TAAACGCGTAAGTCGTTCGCTACGCCTACTGCCTCGGACTTCAAGGGGCTACTTTAGGAGCACA |
| **miSafe_2_5'** | GGCCTGTGCTCCTAAAGTAGCCCCTTGAAGTCCGAGGCAGTAGGCGTAGCGAACGACTTACGCGTTTACCCATCTGTGGCTTTAC |
| **miSafe_2_3'** | AGTAAACGCGTAAGTCGTTCGCTGCGCTCACTGTCAACAGCAATATACCTTCTTTAGC |

5' AATTGCTAAAGAAGGTATATTGCTGTTGACAGTGAGCGCAGCGAACGACTTACGCGTTTACTGTAAAGCCACAGATGGG TAAACGCGTAAGTCGTTCGCTACGCCTACTGCCTCGGACTTCAAGGGGCTACTTTAGGAGCACA 3'<br>
3' CGATTTCTTCCATATAACGACAACTGTCACTCGCGTCGCTTGCTGAATGCGCAAATGA CATTTCGGTGTCTACCCATTTGCGCATTCAGCAAGCGATGCGGATGACGGAGCCTGAAGTTCCCCGATGAAATCCTCGTGTCCGG 5'

### Supplementary Table S2 Oligonucleotides for target construct

#### Primers for miRNA target

| Target name | Forward primer name | Forward primer sequence 5'-3' | Reverse primer name | Reverse primer sequence 5'-3' | Product lenght |
|---|---|---|---|---|---|
| *ARIH1* | ARIH1_XbaI_F | TCCACTACGTCTAGATGGGTGTCTTTTTATTGTAGGTGT | ARIH1_SbfI_R | TAACTACACCTGCAGGCCAAAGTGTGGTACTGATGTAAGG | 462 bp |
| *MYLIP* | MYLIP_XbaI_F | TCCACTACGTCTAGAGTTTCGAAGGGGTTTTGGTTCT | MYLIP_SbfI_R | TAACTACACCTGCAGGTCCCGAATATAAAAGACAGAGTCCT | 412 bp |
| *MYO1D* | MYO1D_XbaI_F | TCCACTACGTCTAGAAGTAGAAGAGGAGAAAAAGGAGGA | MYO1D_SbfI_R | TAACTACACCTGCAGGGGGGGTATTTGAAACATCTGAACC | 302 bp |
| *PDL1* | PDL1_XbaI_F | TCCACTACGTCTAGACTGTATGACAGAATCATGTCTGGA | PDL1_SbfI_R | TAACTACACCTGCAGGAAGAAAATGGACATGCTGGTG | 672 bp |
| *SMAD3* | SMAD3_XbaI_F | TCCACTACGTCTAGACAGCAGCAATTAGGGAGAAAACTA | SMAD3_SbfI_R | TAACTACACCTGCAGGAACTTCAGAGGCACAGGACC | 356 bp |
| *TGFBR2* | TGFBR2_XbaI_F | TCCACTACGTCTAGAGAGGATTTCAACTACACAATACTATCA | TGFBR2_SbfI_R | TAACTACACCTGCAGGTGGACATTTCTTACAAGGGACCT | 330 bp |
| *ULK1* | ULK1_XbaI_F | TCCACTACGTCTAGAGCGTCCCCCAGTCTCCAG | ULK1_SbfI_R | TAACTACACCTGCAGGGGACAGCCACCAACACAGG | 543 bp |
| *ASH1L* | ASH1L_XbaI_F | TCCACTACGTCTAGAGCTGTGCAAATGGAGATTCA | ASH1L_SbfI_R | TAACTACACCTGCAGGCGCAATCACACAGCCTACAG | 1414 bp |
| *MSI2* | MSI2_ XbaI_F | TCCACTACGTCTAGATCTGCCATTCACTCACTGCA | MSI2_ SbfI_R | TAACTACACCTGCAGGCCGACAAGAGGGATGGATTT | 532 bp |
| *RAC1* | RAC1_ XbaI_F | TCCACTACGTCTAGACAGAACTGCTATTTCCTCTAATGAAGA | RAC1_ SbfI_R | TAACTACACCTGCAGGTCCTGATAATACCAACCTTTCTTTCA | 218 bp |
| *TGFBR1* | TGFBR1_ XbaI_F | TCCACTACGTCTAGAAGCTGTGTTTCCCCATAAGTTTTT | TGFBR1_ SbfI_R | TAACTACACCTGCAGGGCATGACTCATTCCAACGTATACAC | 208 bp |
| *ZNF217* | ZNF217_XbaI_F | TCCACTACGTCTAGATGAGAAGCGAATGGTGAAAGC | ZNF217_SbfI_R | TAACTACACCTGCAGGTCCAGTCCCCATGTATGTAAGT | 173 bp |
| *AAK1* | AAK1_XbaI_F | TCCACTACGTCTAGAGAAGGGCTCTCTGTGGTTGG | AAK1_SbfI_R | TAACTACACCTGCAGGAGAGCAAGTTAGTAAAAGCCCA | 1015 bp |
| *CHN1* | CHN1_XbaI_F | TCCACTACGTCTAGATTTTTAATTTGAGGGGAAAAGAAATGT | CHN1_SbfI_R | TAACTACACCTGCAGGCCCAGGATTACTAGAACCAGAAA | 208 bp |
| *MED1* | MED1_XbaI_F | TCCACTACGTCTAGATCCCTTTTTCCATTTTTAGGCCA | MED1_SbfI_R | TAACTACACCTGCAGGTCCCCCAGTCACTCCTAAGAA | 226 bp |
| *PTEN* | PTEN_XbaI_F | TCCACTACGTCTAGATGCAGTTGGCTAAGAGAGGT | PTEN_SbfI_R | TAACTACACCTGCAGGCACAGGAGATGGAGAAGTCGT | 488 bp |
| *VEGFA* | VEGFA_XbaI_F | TCCACTACGTCTAGACGATCGATACAGAAACCACGC | VEGFA_SbfI_R | TAACTACACCTGCAGGCCCTCCGGACCCAAAGTG | 122 bp |
| *ZEB1* | ZEB1_XbaI_F | TCCACTACGTCTAGAATGTAGTTCCAACCCGTGCT | ZEB1_SbfI_R | TAACTACACCTGCAGGTGTCCCAGTGTTTCAGTTTCTCT | 501 bp |
| *MAPK10* | MAPK10_XbaI_F | TCCACTACGTCTAGAGGCTGCTTCCCTGATTCATA | MAPK10_SbfI_R | TAACTACACCTGCAGGTCAAGTGACTGAGGAGGCATT | 981 bp |
| *MMP16* | MMP16_XbaI_F | TCCACTACGTCTAGAAGCCAGTGGTCATTAGATGTTACT | MMP16_SbfI_R | TAACTACACCTGCAGGGTCACGTCCAGTTATAAGCCCA | 561 bp |
| *PAG1* | PAG1_XbaI_F | TCCACTACGTCTAGAACCAAAATTTCCCCCAAGAGT | PAG1_SbfI_R | TAACTACACCTGCAGGAGCGTTTTGTTCTTGTGTAGTT | 813 bp |

#### Oligonucleotides forming artificial “perfect match” targets 5'-3'

| | | |
|---|---|---|
| mi142_5p | mi142_5p_1 | CTAGATCCACTACGAGTAGTGCTTTCTACTTTATGGGTAACTACACCTGCA |
| mi142_5p | mi142_5p_2 | GGTGTAGTTACCCATAAAGTAGAAAGCACTACTCGTAGTGGAT |
| mi142_3p | mi142_3p_1 | CTAGATCCACTACGTCCATAAAGTAGGAAACACTACACCTAACTACACCTGCA |
| mi142_3p | mi142_3p_2 | GGTGTAGTTAGGTGTAGTGTTTCCTACTTTATGGACGTAGTGGAT |
| mi205_5p | mi205_5p_1 | CTAGATCCACTACGCAGACTCCGGTGGAATGAAGGACATAACTACACCTGCA |
| mi205_5p | mi205_5p_2 | GGTGTAGTTATGTCCTTCATTCCACCGGAGTCTGCGTAGTGGAT |
| mi205_3p | mi205_3p_1 | CTAGATCCACTACGGAACTTCACTCCACTGAAATCTGTAACTACACCTGCA |
| mi142_3p | mi205_3p_2 | GGTGTAGTTACAGATTTCAGTGGAGTGAAGTTCCGTAGTGGAT |

### Supplementary Table S3 Primers for SHAPE_MAP

| | **CMV_Forward** | | **EF1_Revers** | |
| --- | --- | --- | --- | --- |
| **NAME** | CACGCTGTTTTGACCTCCATAGA | **NAME** | **GCACCCGTTCAATTGCCG** | **INDEX** |
| ID1_CMV | CAAGTCTACACGCTGTTTTGACCTCCATAGA | ID1_EF1 | CAAGTCTAGCACCCGTTCAATTGCCG | CAAGTCTA |
| ID2_CMV | CTGATCATCACGCTGTTTTGACCTCCATAGA | ID2_EF1 | CTGATCATGCACCCGTTCAATTGCCG | CTGATCAT |
| ID3_CMV | GACATCGCCACGCTGTTTTGACCTCCATAGA | ID3_EF1 | GACATCGCGCACCCGTTCAATTGCCG | GACATCGC |
| ID4_CMV | CATAGTACCACGCTGTTTTGACCTCCATAGA | ID4_EF1 | CATAGTACGCACCCGTTCAATTGCCG | CATAGTAC |
| ID5_CMV | GTATCTCACACGCTGTTTTGACCTCCATAGA | ID5_EF1 | GTATCTCAGCACCCGTTCAATTGCCG | GTATCTCA |
| ID6_CMV | AGCACTTACACGCTGTTTTGACCTCCATAGA | ID6_EF1 | AGCACTTAGCACCCGTTCAATTGCCG | AGCACTTA |
| ID7_CMV | ATGCATCCCACGCTGTTTTGACCTCCATAGA | ID7_EF1 | ATGCATCCGCACCCGTTCAATTGCCG | ATGCATCC |
| ID8_CMV | TCTAGACACACGCTGTTTTGACCTCCATAGA | ID8_EF1 | TCTAGACAGCACCCGTTCAATTGCCG | TCTAGACA |

**Supplementary Table S4 VIS calculation**

| | | **MIR142_WT** | 11A | 13G | 16A | 19U | 22U | 24U | 39C | 33G | 35G |
|---|---|---|---|---|---|---|---|---|---|---|---|
| Structure | ΔG | 0 | 4.2 | 0.7 | 4.3 | 4 | 6 | 5 | 4.1 | 3 | 1.1 |
| | Entropy | 0 | 0.018513094 | 0.068438447 | 0.556152026 | 0.288951545 | 0.12873032 | 1.310314972 | 0.981764537 | 3.149066097 | 0.299426192 |
| | SHAPE | 1 | 0.96326 | 0.99342 | 0.95146 | 0.99573 | 0.99169 | 0.98667 | 0.99558 | 0.8638 | 0.8889 |
| Processing | miRNA level log2 | 1 | 0.50415 | 0.54841 | 0.29063 | 0.33231 | 0.26158 | 0.38373 | 0.45235 | 4.05425 | 9.01058 |
| | Balance | 0 | -1.37247 | -1.35138 | 0.716439 | -1.24664 | 3.709186 | 0.971456 | 3.078745 | 7.307246 | 7.727292 |
| | IsomiR 5p | 0 | 0.41857 | 0.51451 | 1.12593 | 0.52869 | 0.48832 | 0.42837 | 0.63064 | 0.73106 | 0.51888 |
| | IsomiR 3p | 0 | 1.14294 | 1.00678 | 0.42681 | 0.87065 | 0.49984 | 0.57348 | 0.33794 | 0.36557 | 0.7513 |
| Target Silencing | 5p target | 0 | -0.0407 | 0.12649 | 0.50859 | -0.3287 | -0.2925 | -0.3561 | -0.4971 | -0.3167 | -0.4265 |
| | 3p target | 0 | 0.01382 | 0.06881 | -0.1647 | 0.01104 | -0.2367 | -0.0365 | -0.0425 | -0.1242 | -0.2731 |
| | TGFBR1 | 0 | 0.0725 | 0.07994 | -0.1878 | 0.01692 | -0.2213 | -0.0224 | -0.1405 | -0.1233 | -0.2845 |
| | ASH1L | 0 | 0.0014 | 0.14214 | -0.1906 | -0.1755 | -0.3613 | -0.2028 | -0.0713 | -0.3651 | -0.1586 |
| | RAC1 | 0 | 0.05857 | 0.05408 | -0.056 | 0.01887 | -0.348 | -0.0239 | -0.2445 | -0.0902 | -0.2695 |
| | CHN1 | | | | | | | | | | |
| Structure | ΔG | 0 | 0 | 0 | 0 | 0 | 1 | 1 | 0 | 0 | 0 |
| | Entropy | 0 | 0 | 0 | 0 | 0 | 0 | 1 | 1 | 1 | 0 |
| | SHAPE | 0 | 0 | 0 | 0 | 0 | 0 | 0 | 0 | 1 | 1 |
| Processing | miRNA level log2 | 0 | 1 | 1 | 1 | 1 | 1 | 1 | 1 | 1 | 1 |
| | Balance | 0 | 0 | 0 | 0 | 0 | 1 | 0 | 1 | 1 | 1 |
| | IsomiR 5p | 0 | 0 | 1 | 1 | 1 | 0 | 0 | 1 | 1 | 1 |
| | IsomiR 3p | 0 | 1 | 1 | 0 | 1 | 0 | 1 | 0 | 0 | 1 |
| Target Silencing | 5p target | 0 | 0 | 0 | 1 | 1 | 1 | 1 | 1 | 1 | 1 |
| | 3p target | 0 | 0 | 0 | 1 | 0 | 1 | 0 | 0 | 0 | 1 |
| | TGFBR1 | 0 | 0 | 0 | 0 | 0 | 1 | 0 | 0 | 0 | 1 |
| | ASH1L | 0 | 0 | 0 | 0 | 0 | 1 | 0 | 0 | 1 | 0 |
| | RAC1 | 0 | 0 | 0 | 0 | 0 | 1 | 0 | 1 | 0 | 1 |
| | CHN1 | | | | | | | | | | |
| | Structure | 0 | 0 | 0 | 0 | 0 | 1 | 1 | 1 | 1 | 1 |
| | miRNA gene expression | 0 | 1 | 1 | 1 | 1 | 1 | 1 | 1 | 1 | 1 |
| | Target Silencing | 0 | 0 | 0 | 1 | 1 | 1 | 1 | 1 | 1 | 1 |
| | VIS | 0 | 1 | 1 | 2 | 2 | 3 | 3 | 3 | 3 | 3 |

| | | 35U | 41C | 50A | 55G | 56A | 56U | 57C | 58A | 58C | 59-60CA | 59C |
|---|---|---|---|---|---|---|---|---|---|---|---|---|
| Structure | ΔG | 1.1 | -2.2 | 0 | 4.3 | 5.3 | 5.3 | 3.9 | 6.3 | 3.9 | 3.1 | -2.4 |
| | Entropy | -2.795509552 | -1.979273268 | -0.940107191 | -0.103914195 | 5.296514987 | 5.423040447 | 2.348911225 | 5.516988617 | 0.915374775 | 0.001566756 | -0.157310174 |
| | SHAPE | 0.92352 | 0.84066 | 0.96996 | 0.98444 | 0.98653 | 0.96605 | 0.99771 | 0.98957 | 0.96104 | 0.99742 | 0.92836 |
| Processing | miRNA level log2 | 1.18838 | 0.42598 | 0.47376 | 5.68096 | 0.14959 | 0.38773 | 2.16719 | 0.0991 | 0.59695 | 0.12433 | 6.81085 |
| | Balance | 3.617302 | 1.183881 | 1.149011 | -4.99131 | -0.25271 | -1.80753 | -3.18096 | 1.228809 | -3.04867 | 0.843591 | -2.88566 |
| | IsomiR 5p | 0.58222 | 0.66638 | 0.26427 | 0.89279 | 0.67232 | 0.32812 | 0.3653 | 0.12128 | 0.68276 | 0.18905 | 0.47705 |
| | IsomiR 3p | 0.15706 | 0.24967 | 0.30716 | 0.6102 | 0.47604 | 0.56245 | 1.03894 | 0.30136 | 0.96993 | 0.69277 | 0.5795 |
| Target Silencing | 5p target | -0.1045 | -0.0542 | 0.00392 | -0.0327 | -0.2194 | -0.2731 | -0.2006 | -0.3167 | -0.353 | -0.0276 | -0.2459 |
| | 3p target | -0.1378 | -0.0678 | -0.0128 | -0.1346 | -0.4673 | -0.3954 | -0.2169 | -0.3618 | -0.5223 | -0.0572 | -0.5762 |
| | TGFBR1 | -0.1094 | -0.1411 | -0.0147 | -0.3338 | -0.2994 | -0.2406 | -0.3542 | -0.3997 | -0.2905 | -0.268 | -0.2734 |
| | ASH1L | -0.0762 | -0.3482 | 0.14247 | -0.2653 | -0.3966 | -0.1798 | -0.3478 | -0.4442 | -0.2644 | -0.088 | -0.1282 |
| | RAC1 | 0.01714 | -0.3726 | 0.13226 | -0.4354 | -0.4543 | -0.4671 | -0.4602 | -0.3883 | -0.313 | -0.2295 | -0.2715 |
| | CHN1 | | | | | | | | | | | |
| Structure | ΔG | 0 | 0 | 0 | 0 | 1 | 1 | 0 | 1 | 0 | 0 | 0 |
| | Entropy | 1 | 1 | 1 | 0 | 1 | 1 | 1 | 1 | 1 | 0 | 0 |
| | SHAPE | 0 | 1 | 0 | 0 | 0 | 0 | 0 | 0 | 0 | 0 | 0 |
| Processing | miRNA level log2 | 0 | 1 | 1 | 1 | 1 | 1 | 1 | 1 | 1 | 1 | 1 |
| | Balance | 1 | 0 | 0 | 1 | 0 | 0 | 1 | 0 | 1 | 0 | 1 |
| | IsomiR 5p | 1 | 1 | 0 | 1 | 1 | 0 | 0 | 0 | 1 | 0 | 0 |
| | IsomiR 3p | 0 | 0 | 0 | 1 | 0 | 1 | 1 | 0 | 1 | 1 | 1 |
| Target Silencing | 5p target | 0 | 0 | 0 | 0 | 0 | 0 | 0 | 1 | 1 | 0 | 0 |
| | 3p target | 0 | 0 | 0 | 0 | 1 | 1 | 1 | 1 | 1 | 0 | 1 |
| | TGFBR1 | 0 | 0 | 0 | 1 | 1 | 1 | 1 | 1 | 1 | 1 | 1 |
| | ASH1L | 0 | 1 | 0 | 0 | 1 | 0 | 1 | 1 | 0 | 0 | 0 |
| | RAC1 | 0 | 1 | 0 | 1 | 1 | 1 | 1 | 1 | 1 | 1 | 1 |
| | CHN1 | | | | | | | | | | | |
| | Structure | 1 | 1 | 1 | 0 | 1 | 1 | 1 | 1 | 1 | 0 | 0 |
| | miRNA gene expression | 1 | 1 | 1 | 1 | 1 | 1 | 1 | 1 | 1 | 1 | 1 |
| | Target Silencing | 0 | 1 | 0 | 1 | 1 | 1 | 1 | 1 | 1 | 1 | 1 |
| | VIS | 2 | 3 | 2 | 2 | 3 | 3 | 3 | 3 | 3 | 2 | 2 |

| | | 60A | 60C | 64A | 64G | 67C | 68A | 69C | 72U | 73A | 74G | 83U |
|---|---|---|---|---|---|---|---|---|---|---|---|---|
| Structure | ΔG | 3.1 | 3.1 | 5.7 | 4.6 | 4.1 | 3.5 | 3.9 | 7.7 | 3.8 | -6.6 | 2.3 |
| | Entropy | 0.04961373 | 0.717130659 | 1.239224394 | 1.314694521 | 0.228161126 | 0.050021108 | 0.180787571 | 0.604384242 | -0.076550202 | -0.093149771 | 0.015473596 |
| | SHAPE | 0.97344 | 0.98099 | 0.98494 | 0.99575 | 0.99586 | 0.99129 | 0.99419 | 0.98813 | 0.98993 | 0.92349 | 0.97153 |
| Processing | miRNA level log2 | 0.05787 | 2.37752 | 1.46721 | 6.39053 | 0.38092 | 0.07958 | 0.41924 | 0.08606 | 0.15703 | 0.46364 | 0.24519 |
| | Balance | 2.186921 | -2.9976 | -1.46679 | -3.25233 | 0.865785 | 3.144677 | -1.30453 | 3.852151 | 2.97955 | -2.00032 | 0.901566 |
| | IsomiR 5p | 0.32765 | 0.36995 | 0.28547 | 0.36677 | 0.43157 | 0.10007 | 0.3558 | 0.52905 | 0.45454 | 0.78303 | 0.18771 |
| | IsomiR 3p | 0.66059 | 0.5141 | 0.6093 | 0.54231 | 0.39786 | 0.44472 | 0.6704 | 1.19498 | 1.32887 | 0.42013 | 0.1811 |
| Target Silencing | 5p target | -0.2582 | -0.1248 | -0.09 | -0.1509 | -0.0454 | -0.0593 | -0.1938 | 0.2788 | -0.0869 | -0.1959 | -0.1373 |
| | 3p target | -0.4074 | -0.096 | -0.2116 | -0.1726 | -0.2038 | -0.2468 | -0.1439 | -0.2984 | -0.0003 | -0.036 | -0.0619 |
| | TGFBR1 | -0.0869 | -0.0883 | -0.1391 | 0.2937 | -0.0036 | -0.0007 | 0.11279 | 0.03948 | 0.10721 | 0.08992 | 0.11246 |
| | ASH1L | -0.1134 | -0.1477 | -0.3073 | -0.0977 | -0.1953 | -0.0962 | -0.1088 | -0.1793 | 0.06701 | 0.14574 | 0.14002 |
| | RAC1 | 0.08126 | -0.0858 | -0.1231 | 0.08868 | -0.0088 | 0.0276 | 0.01823 | 0.01795 | -0.012 | 0.10815 | -0.0094 |
| | CHN1 | | | | | | | | | | | |
| Structure | ΔG | 0 | 0 | 1 | 1 | 0 | 0 | 0 | 1 | 0 | 1 | 0 |
| | Entropy | 0 | 1 | 1 | 1 | 0 | 0 | 0 | 0 | 0 | 0 | 0 |
| | SHAPE | 0 | 0 | 0 | 0 | 0 | 0 | 0 | 0 | 0 | 0 | 0 |
| Processing | miRNA level log2 | 1 | 1 | 0 | 1 | 1 | 1 | 1 | 1 | 1 | 1 | 1 |
| | Balance | 1 | 1 | 0 | 1 | 0 | 1 | 0 | 1 | 1 | 1 | 0 |
| | IsomiR 5p | 0 | 0 | 0 | 0 | 0 | 0 | 0 | 1 | 0 | 1 | 0 |
| | IsomiR 3p | 1 | 1 | 1 | 1 | 0 | 0 | 1 | 1 | 1 | 0 | 0 |
| Target Silencing | 5p target | 0 | 0 | 0 | 0 | 0 | 0 | 0 | 0 | 0 | 0 | 0 |
| | 3p target | 1 | 0 | 1 | 0 | 1 | 1 | 0 | 1 | 0 | 0 | 0 |
| | TGFBR1 | 0 | 0 | 0 | 1 | 0 | 0 | 0 | 0 | 0 | 0 | 0 |
| | ASH1L | 0 | 0 | 0 | 0 | 0 | 0 | 0 | 0 | 0 | 0 | 0 |
| | RAC1 | 0 | 0 | 0 | 0 | 0 | 0 | 0 | 0 | 0 | 0 | 0 |
| | CHN1 | | | | | | | | | | | |
| | Structure | 0 | 1 | 1 | 1 | 0 | 0 | 0 | 1 | 0 | 1 | 0 |
| | miRNA gene expression | 1 | 1 | 1 | 1 | 1 | 1 | 1 | 1 | 1 | 1 | 1 |
| | Target Silencing | 1 | 0 | 1 | 1 | 1 | 1 | 0 | 1 | 0 | 0 | 0 |
| | VIS | 2 | 2 | 3 | 3 | 2 | 2 | 1 | 3 | 1 | 2 | 1 |

| | | 85A | 91del | **MIR205_WT** | 18U | 35U | 53U | 71U | 76U | 85A | 94A |
|---|---|---|---|---|---|---|---|---|---|---|---|
| Structure | ΔG | 3.3 | 0 | -1.8 | 1.1 | -1.6 | 0.8 | 4.4 | -1.6 | 4.4 | 1.9 |
| | Entropy | -0.283982232 | 0 | -4.080043873 | 0.63518216 | -4.083859602 | -4.047753271 | -3.459187736 | -3.981873932 | -3.93545751 | -1.271257272 |
| | SHAPE | 0.94754 | 0.98689 | | | | | | | | |
| Processing | miRNA level log2 | 0.38536 | 0.46732 | 1 | 0.51288 | 2.92825 | 0.03905 | 0.44512 | 0.54894 | 0.33052 | 0.86644 |
| | Balance | -2.99718 | 2.743987 | 0 | -0.21012 | 2.370805 | -3.24865 | -8.19537 | -5.56184 | -3.09749 | 0.746558 |
| | IsomiR 5p | 1.00409 | 0.43891 | 0 | 0.01896 | 0.12745 | 0.59775 | 0.31736 | 0.36213 | 0.34358 | 0.16542 |
| | IsomiR 3p | 1.08491 | 0.13664 | 0 | 0.17017 | 0.75463 | 0.29723 | 0.81506 | 0.24435 | 0.68062 | 0.14013 |
| Target Silencing | 5p target | 0.08294 | 0.11933 | 0 | 0.04854 | -0.4754 | -0.4585 | -0.457 | -0.1278 | -0.1235 | -0.2216 |
| | 3p target | 0.03596 | -0.0248 | 0 | 0.31522 | 0.00486 | 0.25183 | 0.72489 | 0.19309 | 0.12387 | 0.19333 |
| | TGFBR1 | 0.24797 | -0.0618 | | | | | | | | |
| | ASH1L | -0.0553 | -0.056 | | | | | | | | |
| | RAC1 | 0.10784 | -0.331 | | | | | | | | |
| | CHN1 | | | 0 | 0.03191 | -0.2014 | 0.05078 | 0.15198 | 0.27324 | -0.2149 | 0.15685 |
| Structure | ΔG | 0 | 0 | 0 | 0 | 0 | 0 | 1 | 0 | 1 | 0 |
| | Entropy | 0 | 0 | 0 | 1 | 0 | 0 | 1 | 0 | 0 | 1 |
| | SHAPE | 0 | 0 | | | | | | | | |
| Processing | miRNA level log2 | 1 | 1 | 0 | 1 | 1 | 1 | 1 | 0 | 1 | 1 |
| | Balance | 1 | 1 | 0 | 0 | 1 | 1 | 1 | 1 | 1 | 0 |
| | IsomiR 5p | 1 | 0 | 0 | 0 | 0 | 1 | 0 | 0 | 0 | 0 |
| | IsomiR 3p | 1 | 0 | 0 | 0 | 1 | 0 | 1 | 0 | 1 | 0 |
| Target Silencing | 5p target | 0 | 0 | 0 | 0 | 0 | 0 | 0 | 0 | 0 | 0 |
| | 3p target | 0 | 0 | 0 | 1 | 0 | 1 | 1 | 0 | 0 | 0 |
| | TGFBR1 | 1 | 0 | | | | | | | | |
| | ASH1L | 0 | 0 | | | | | | | | |
| | RAC1 | 0 | 1 | | | | | | | | |
| | CHN1 | | | 0 | 0 | 1 | 0 | 1 | 1 | 1 | 1 |
| | Structure | 0 | 0 | 0 | 0 | 0 | 1 | 0 | 1 | 1 | 1 |
| | miRNA gene expression | 1 | 1 | 0 | 1 | 1 | 1 | 1 | 1 | 1 | 1 |
| | Target Silencing | 1 | 1 | 0 | 1 | 1 | 1 | 1 | 1 | 1 | 1 |
| | VIS | 2 | 2 | 0 | 2 | 2 | 3 | 2 | 3 | 3 | 3 |
